# A Single-Cell and Spatial Transcriptome Atlas of Cell Heterogeneity and Interplay in Mouse Lung with Lethal Bacterial Pneumonia

**DOI:** 10.64898/2026.12.03.771001

**Authors:** Tongtong Qin, Wenhui Yang, Xiaoyu Zhu, Qi Kuang, Lingfei Hu, Tianqi Sun, Youjun Feng, Yefeng Qiu, Dongsheng Zhou

**Author notes:** Correspondence: Youjun Feng, Yefeng Qiu, Dongsheng Zhou (,). These authors contributed equally to this work (Tongtong Qin, Wenhui Yang, Xiaoyu Zhu).

## Abstract

Lethal bacterial pneumonia brings excessive neutrophil (Neu) recruitment, ultimately causing acute lung injury. However, the overall cell heterogeneity and interplay in the infected lung remain largely unclear. In this study, we combined single-cell RNA sequencing, spatial transcriptomics, and traditional immunological techniques to delineate a spatiotemporal immune landscape in mouse lung with lethal bacterial pneumonia. We discovered that homeostatic subsets of fibroblast (Fib), alveolar type 2 epithelial cell (AT2), monocyte (Mono), and Neu underwent phenotypic changes, transforming into infection-activated hyper-inflammatory subsets. These activated cell subsets exhibited a significant increase in secretion of CXCL chemokines, thereby facilitating excessive Neu recruitment in the lung. Notably, these hyper-inflammatory cell subsets established a complex intercellular communication network, largely mediated by CXCL–CXCR signaling axes. Infection-activated Neu_3 subset emerged as a key inflammatory amplifier, promoting sustained release of pro-inflammatory mediators and finally leading to pathological Neu infiltration. These findings provide a comprehensive immunodynamic atlas that details the transition and interaction among lung structural and immune cells during lethal bacterial pneumonia. This work lays the groundwork for understanding immunological consequences of fatal pulmonary infections and for developing targeted therapeutic strategies.

## 1 Introduction

Bacterial pneumonia is a significant cause of respiratory-related mortality worldwide, consistently presenting a major threat to public health due to its high incidence and fatality rates [1]. When bacterial pathogens invade the lung, they trigger inflammation due to interaction of their pathogen-associated molecular patterns (such as lipopolysaccharide and peptidoglycan) with pattern recognition receptors (like TLR2 and TLR4) found on host cells, for instance alveolar macrophage (AM) and alveolar type 2 epithelial cell (AT2) [2, 3]. This interaction prompts an elevated release of pro-inflammatory cytokines such as IL-6 and TNF-α, as well as chemokines like CXCL1 and CCL2. As a result, effector innate immune cells, particularly including neutrophil (Neu) and monocyte (Mono), are recruited from the bloodstream into the lung, aiming to eliminate the invading pathogens [2, 3]. Particularly, lethal pulmonary infections will bring an excessive Neu recruitment, causing bursts of Neu-produced cytotoxic factors, which ultimately leads to acute injury of alveolar epithelium and capillary endothelium [3, 4]. Although mechanisms have been partially clarified, there is a significant need to comprehensively investigate immunological outcomes of lethal bacterial pneumonia, particularly regarding cell heterogeneity and interplay in the infected lung.

Compared to bulk RNA sequencing (RNA-seq), next-generation transcriptomic technologies such as single-cell RNA-seq (scRNA-seq) and spatial transcriptomics (STomics) have improved accuracy and resolution [5]. scRNA-seq profiles functional states in heterogeneous cell subpopulations at single-cell resolution [6], while STomics spatially maps their tissue distribution and microenvironmental interaction [7]. scRNA-seq has been employed to reveal heterogeneous cell subsets and their pro-inflammatory signatures during bacterial pneumonia [8, 9, 10]. However, mechanisms of infection-activated transition and communication among lung structural cells such as fibroblast (Fib) and AT2, and innate immune cells like Mono and Neu, remain largely unclear.

Aerosolized intratracheal inoculation of hypervirulent *K. pneumoniae* (hvKp) has been shown to cause a rapidly progressing lethal pneumonia in mice, characterized by severe damage of alveoli architecture and significant pathological Neu infiltration [11]. In this follow-up study, we integrated scRNA-seq with STomics to conduct a spatiotemporal characterization of cell ecosystem in mouse lung with hvKp-induced lethal pneumonia. In particular, we identified infection-activated hyper-inflammatory subsets of Fib, AT2, Mono, and Neu (Table S1), dissected their origins from homeostatic counterparts, illustrated their cell–cell interaction, and clarified their roles in promoting excessive Neu infiltration in the infected lung. Data presented here would enhance our understanding of integrated pulmonary immune response and establish a theoretical foundation for developing novel therapies targeting acute lung infections.

## 2 Materials and Methods

### 2.1 Bacterial Cultivation and Mouse Infection

*K. pneumoniae* NTUH-K2044 (capsular serotype K1, sequence type ST23), a widely used model strain of hvKp [12], was used to induce lethal pneumonia in mice. Aerosolized intratracheal challenge of mice with NTUH-K2044 at a 100×LD50 dosage was performed as described previously [11]. Female C57BL/6J WT mice (6–8 weeks old) were purchased from Vital River (Beijing, China), and used to reduce variability from male aggression and stress. Control mice (0 h) were sham-inoculated with PBS under identical conditions of anesthesia and intratracheal aerosolization. Animal study was reviewed and approved by Institute of Animal Care and Use Committee at Academy of Military Medical Sciences (Approval No. IACUC-IME-2022-029).

### 2.2 Preparation of Single-Cell Suspensions

Lung single-cell suspension was prepared, as described previously [7], from each mouse for subsequent flow cytometry and scRNA-seq analyses. Blood cells were prepared from each mouse by collecting and lysing red blood cell (RBC) specimens with RBC Lysis Buffer (CAT# NH4CL2009, HAOYANG, China) for 3 min at room temperature, and lysed cells were washed twice with PBS. The resulting blood single-cell suspensions were directly subjected to flow cytometry analysis, while they were further processed using EasySep Mouse Neutrophil Enrichment Kit (Catalog #19762, STEMCELL, Canada) for scRNA-seq [13].

### 2.3 scRNA-seq Analysis

Single-cell suspension preparation, and scRNA-seq library preparation and sequencing were conducted as described previously [7, 14]. Lung or blood single-cell suspensions from 4 mice were pooled for each scRNA-seq experiment. Raw sequencing data were de-multiplexed and aligned to the GRCm38 mouse reference genome using Cell Ranger (10×Genomics, v7.1). SoupX (v1.6.2) was applied to the raw count matrix prior to quality control. The contamination fraction was automatically estimated for each sample using the autoEstCont function with default parameters, which leverages the expression of known cell-type-specific markers to infer the ambient RNA profile. Subsequent analysis was primarily conducted using Seurat R package (v4.3.0) [15, 16]. Cells were subjected to quality filtering by excluding that with: (a) < 300 or > 7,500 detected genes (nFeature_RNA), (b) < 500 or > 50,000 unique molecular identifiers (UMIs), or (c) > 10% mitochondrial UMIs (excluding compromised cells). Potential doublets were identified and removed using DoubletFinder R package (v2.0.3) [17], with an expected doublet rate of 8% based on 10× Chromium specifications. Thresholds for filtering were determined by identifying inflection points in parameter distributions, visualized using violin plots generated with Seurat package (v4.3.0).

For cell clustering and annotation, data were log-transformed and normalized with a scale factor of 10,000. To capture the most variable genes across the dataset, 2000 highly variable genes (HVGs) were identified using VST method within Seurat package (v4.3.0). Batch effect correction was performed using FindIntegrationAnchors and IntegrateData functions from Seurat package (v4.3.0) to identify integration anchors and integrate datasets across batches. HVG expression was scaled using ScaleData function from Seurat package (v4.3.0). To reduce dimensionality and capture major variations in the data, Principal Component Analysis (PCA) was performed, and the top 20 principal components, selected based on an Elbow plot, were retained for downstream analysis. To identify cell subpopulations, Louvain clustering algorithm with a resolution parameter of 0.4 was applied on a shared nearest neighbor graph built from the top 20 principal components. Finally, to visualize cluster structure and cellular heterogeneity, Uniform Manifold Approximation and Projection (UMAP) was implemented using dimensions 1 to 20.

For annotation of cell types, differentially expressed genes between clusters were identified using Wilcoxon rank sum test implemented in FindMarkers function from Seurat package (v4.3.0). Multiple testing was controlled with Benjamini–Hochberg (BH) false discovery rate; genes with |average log_2_-fold change (avg_log_2_FC)| > 0.25 and BH - adjusted *P* < 0.05 were considered statistically significant. Clusters were annotated based on the expression of canonical marker genes.

For pathway enrichment analysis, significant differentially expressed genes were analyzed for over-represented Gene Ontology (GO) Biological Processes using clusterProfiler R package (v4.2.2) [18], with adjusted *P* < 0.05. To assess cell functional states, SCTransform normalization was applied followed by stratified downsampling of cell subsets to mitigate technical biases from cell number expansion and library size variations. Subsequently, AddModuleScore method from Seurat package (v4.3.0) was applied to delineate cellular functions, utilizing both published gene sets from curated literature and custom-defined gene signatures.

For pseudotime analysis, cell transition trajectories were inferred on indicated cell types using Monocle2 R package (v2.22.0), with the top 200 differentially expressed genes as input [19]. Cell cycle or mitochondrial effects were regressed to avoid artifactual ordering. Pseudotime was calculated, and branch points were identified based on the inferred trajectories.

For cell–cell communication analysis, normalized expression matrix from Seurat was used as input for CellChat (v1.6.1) [20], which quantitatively inferred intercellular communication networks by integrating ligand-receptor interaction database CellChatDB and leveraging expression levels of ligand-receptor gene pairs in specific cell types. All interactions were visualized with a communication probability > 0.01 to ensure network clarity and biological interpretability.

### 2.4 STomics Analysis

Lung tissue section preparation, and STomics library preparation and sequencing were performed as described previously [7]. One section of frozen mouse lung tissue was used for each STomics experiment. Raw sequencing data were processed using Space Ranger (10×Genomics, v1.3.1) aligned to the GRCm38 mouse reference genome. Output data included filtered feature-barcode matrices annotated with spatial coordinates. Spots with > 10% mitochondrial genes or < 500 detected genes were excluded.

Data were log-normalized, and HVGs were selected (top 2,000 genes by dispersion). PCA was performed on HVGs. A *k*-nearest neighbor graph (*k*=30) was constructed and clustered using Louvain algorithm (resolution = 0.4). Spatial clusters patterns were visualized using UMAP within Seurat package (v4.3.0).

Inter-cluster differentially expressed genes were identified via FindMarkers function from Seurat package (v4.3.0), applying Wilcoxon rank sum test with thresholds of BH-adjusted *P* < 0.05 and |avg_log_2_FC| > 0.25. Significant differentially expressed genes were subjected to GO enrichment analysis using clusterProfiler R package (v4.2.2) with a significance threshold of BH-adjusted *P* < 0.05 (qvalueCutoff = 0.05).

To infer the spatial distribution of scRNA-seq-defined cell states, we performed multimodal intersection analysis (MIA) as previously described. Briefly, cell-type-specific gene signatures were derived from scRNA-seq data using differential expression analysis (Wilcoxon rank-sum test, BH-adjusted *P* < 0.05, log₂FC > 0.5). Spatially enriched gene sets were defined from STomics clusters by comparing spots within each cluster to all other spots using the same statistical criteria. The significance of overlap between each scRNA-seq signature and each STomics-derived gene set was assessed using a hypergeometric test. A significant enrichment indicated that the transcriptional program of a given cell type was overrepresented within a specific spatial region, thereby inferring its spatial localization. This strategy was independent of direct label transfer, and it tested for statistical enrichment rather than single-cell co-localization, making it robust to technical variability between modalities.

### 2.5 Immunofluorescence Analysis

Following euthanasia, thoracic cavity was opened, and 200 μL of 4% paraformaldehyde fixative (PFA, Cat# G1101-3ML, Servicebio, China) was instilled into the lung via tracheal cannulation. The lung was excised and immersed in 4% PFA for 24 h, followed by sequential dehydration in an ethanol series (70%, 80%, 95%, and 100%; 1 h each) and xylene (1 h) before paraffin embedding. Serial 5-μm-thick sections from the maximal cross-sectional area were cut using RM2235 Microtome (Leica, Germany) and mounted on adhesive glass slides. For immunofluorescence staining, deparaffinized and rehydrated sections underwent heat-mediated antigen retrieval in sodium citrate buffer (10 mM, pH 6.0, 95°C, 20 min), permeabilized with 0.1% Triton X-100 (Cat# T9284, Sigma-Aldrich, USA) in PBS for 10 min, and blocked with 5% bovine serum albumin (Cat# G5001, Servicebio, China) for 1 h at room temperature. Sections were incubated with primary antibodies overnight at 4°C. Following PBS washes, sections were incubated with fluorophore-conjugated secondary antibodies and DAPI (1 µg/mL) for 1 h at room temperature in the dark. Slides were coverslipped with Antifade Mounting Medium (Cat# G1401, Servicebio, China) and imaged using Pannoramic 250 Flash III Digital Scanner (3DHistech, Hungary) operated by CaseViewer software (v2.4).

### 2.6 Flow Cytometry Analysis

After twice washes with PBS, cell was blocked with CD16/32 antibody in the dark for 10 min. Then, cell was incubated with fluorochrome-conjugated antibodies (Table S2-S4) in the dark for 20 min. After washing, APC-Cy7-conjugated FVD780 (Cat# 65-0865-18, Thermo Fisher Scientific, USA) was added, and cell was incubated in the dark for 15 min. Finally, cell was stored in 1% paraformaldehyde until analysis on LSRFortessa Flow Cytometer (BD Biosciences, USA) operated by FACSDiva software (v8.0.1). Flow cytometry data were analyzed with FlowJo (Tree Star, v10).

### 2.7 Luminex xMAP Analysis

Bronchoalveolar lavage fluid (BALF) samples were examined to measure the levels of pro-inflammatory cytokines (TNF-α, IL-1β, IL-6, and CSF-3) and chemokines (CCL2, CCL3, CCL4, CXCL1, CXCL2, and CXCL10) using ProcartaPlex Mouse Cytokine & Chemokine Convenience Panel 1A 36-Plex (Cat# EPX360-26092-901, Thermo Fisher Scientific, USA).

### 2.8 Cross-dataset Validation and Integrative Analysis

To assess the conservation and specificity of identified hyper-inflammatory cell states across infection models induced by different pathogens, 6 published single-cell RNA sequencing datasets encompassing bacterial, viral, and toxin-induced lung injury were analyzed [7, 9, 21, 22, 23, 24]. All datasets were processed using uniform quality control and cell type annotation procedures. Using the signature gene sets (top 100 up-regulated genes) of the 4 hyper-inflammatory cell states (Fib_3, AT2_2, Mono_3, and Neu_3) defined from our hvKp infection data, module scores were calculated for each cell in every dataset using AddModuleScore function from Seurat package (v4.3.0).

For each dataset and cell state, module scores were calculated for all cells using the corresponding signature gene set. A global threshold was defined as the 75^th^ percentile of module scores across all cells in that dataset. Cell with module scores exceeding this threshold was defined as “positive” for that cell state. The positive rate was calculated as the percentage of positive cell within that broad cell type. This metric reflected the prevalence of the given cell state within the infected microenvironment.

To quantify the infection specificity of each cell state, infected cells were treated as “infected” and control cell as “control”, and receiver operating characteristic curves were constructed based on module scores. The area under the curve (AUC) was then calculated. AUC values ranged from 0.5 (random discrimination) to 1.0 (perfect discrimination). Higher AUC values indicated that the state’s expression profile more specifically distinguished infected cells from homeostatic counterparts.

### 2.9 Pharmacological CXCR2 inhibition

CXCR2 antagonist AZD5069 (Cat# HY-16911, MedChemExpress, USA) was dissolved in vehicle (10% DMSO, 40% PEG 400, 5% Tween-80, and 45% saline). Mice were randomly divided into 4 groups: i) uninfected control—infection-free mice receiving vehicle; ii) infected + vehicle—hvKp-infected mice receiving vehicle; iii) early inhibition—infected mice treated with a single dose of AZD5069 (100 mg/kg, i.p.) at 12 h post infection; and iv) late inhibition—infected mice treated with a single dose of AZD5069 (100 mg/kg, i.p.) at 36 h post infection. Survival was monitored for 7 days. For histology, mice were euthanized at 48 h. Lungs were inflation-fixed with 4% PFA, embedded in paraffin, sectioned, and hematoxylin and eosin (H&E)-stained.

### 2.10 Statistical Analysis

All statistical analyses were performed using GraphPad Prism (v9.0). Data were presented as mean ± standard deviation (SD). Normality of data distribution was first assessed using Shapiro-Wilk test, followed by parametric or non-parametric testing: for comparisons between 2 groups with normal distribution, unpaired two-tailed Student’s *t*-test was applied, while non-normally distributed data were analyzed using Mann-Whitney U test; comparisons among 3 or more groups under normal distribution were subjected to one-way ANOVA with Bonferroni’s post-hoc test for pairwise comparisons, whereas non-parametric Kruskal-Wallis test with Dunn’s multiple comparisons correction was used for skewed distributions. Correlation analyses between continuous variables were conducted using Pearson correlation coefficient. All statistical tests were two-sided, and significance thresholds were defined as follows: * *P*<0.05, ** *P*<0.01, *** *P*<0.001.

## 3 Results

### 3.1 Overview of Spatiotemporal Dynamics of Cell Niches in the Infected Lung

We performed scRNA-seq on the dissociated lung cells at 0, 12, 24, and 48 h post infection (Figure 1A; Figure S1, and Table S5). First, based on the total of 28,300 cells after quality control filtering, dimensionality reduction analysis identified 16 distinct cell populations (Table S6), which were composed of 6 CD45⁻ ones [AT1 (alveolar type 1 epithelial cell), AT2, club cell (Club_cell), endothelial cell (EC), Fib, and smooth muscle cell (SMC)] and 10 CD45⁺ ones [AM, interstitial macrophage (IM), Mono, dendritic cell (DC), Neu, T/B lymphocyte (T/B_cell), natural killer cell (NK), and type 2/3 innate lymphoid cell (ILC2/3)] (Figure 1B; Figure S2). Second, progressive increase in the count of classic CD45⁺ immune cells was observed from 12 h onward, and Mono and Neu exhibited the most pronounced increases and collectively constituted more than half of CD45⁺ cells at 48 h (Figure 1C,D). These temporal changes in Mono and Neu counts were validated by flow cytometry (Figure S3). Third, cross-temporal analysis identified a total of 2037 differentially expressed genes including 846 up-regulated ones, and the 6 pro-inflammatory genes *Ccl3, Ccl4, Cxcl2, Il1b, S100a8,* and *Saa3* were listed among the most significantly up-regulated ones (Figure S4A). The top 10 GO pathways enriched from these 846 up-regulated genes were closely related to inflammatory response (Figure S4B). Fourth, Mono (containing 1,722 differentially expressed genes), Fib (1,602), Neu (1,228), EC (864), and AT2 (852) represented the major gene transcription responders (Figure 1E). Scoring with the acute inflammation gene set GO:0002526 [18] showed that Fib, AT2, Mono, and Neu (rather than EC) stood for the predominant contributors to acute inflammatory response (Figure 1F and S4C). GO enrichment analysis of up-regulated genes revealed cell-type-specific functional polarization: Fib and AT2 enriched in immune/inflammatory processes, Mono in antibacterial defense, and Neu in reactive oxygen species metabolism and respiratory burst (Figure 1G). Taken together, extensive transcriptional alterations were observed across multiple cell populations and the severe acute inflammation in the infected lung, and especially Fib, AT2, Mono, and Neu represented the major contributors to acute inflammatory response. Further analyses would be focused on these 4 cell types.

We meanwhile performed STomics on lung tissue sections at the same timepoints (Figure S5A-E). First, a total of 12,749 tissue-covering spots were analyzed after quality control, and the following unsupervised clustering analysis partitioned them into 10 transcriptionally distinct cell clusters, namely cluster0 to cluster9 (Figure S5F). The spatial abundance of cluster1 or cluster2 had a significant elevation in the lung post infection (Figure S5G). Second, cross-referencing with scRNA-seq-derived signature genes showed that cluster0, cluster1, cluster2 and cluster8 were enriched with the marker genes *Sftpc*, *S100a8*, *Ly6c2* and *Dcn* of AT2, Neu, Mono and Fib, respectively (Figure S5H). Third, as shown by GO enrichment analysis (Figure S5I), cluster0, cluster1, cluster2, and cluster8 were involved in chemotaxis and cytokine signaling, immune regulation, granulocyte trafficking, and leukocyte adhesion and chemotaxis, respectively, and they corresponded to AT2, Neu, Mono and Fib, respectively, as identified by scRNA-seq. Fourth, multimodal integration scoring analysis [25] confirmed strong transcriptional congruence between STomics-based cell clusters and scRNA-seq-based cell populations: cluster0‒AT2, cluster1‒Neu, cluster2‒Mono, and cluster8‒Fib (Figure S5J). Overall, these findings confirmed the considerable spatiotemporal dynamics of Fib, AT2, Mono, and Neu during severe acute bacterial pneumonia.

**FIGURE 1.**
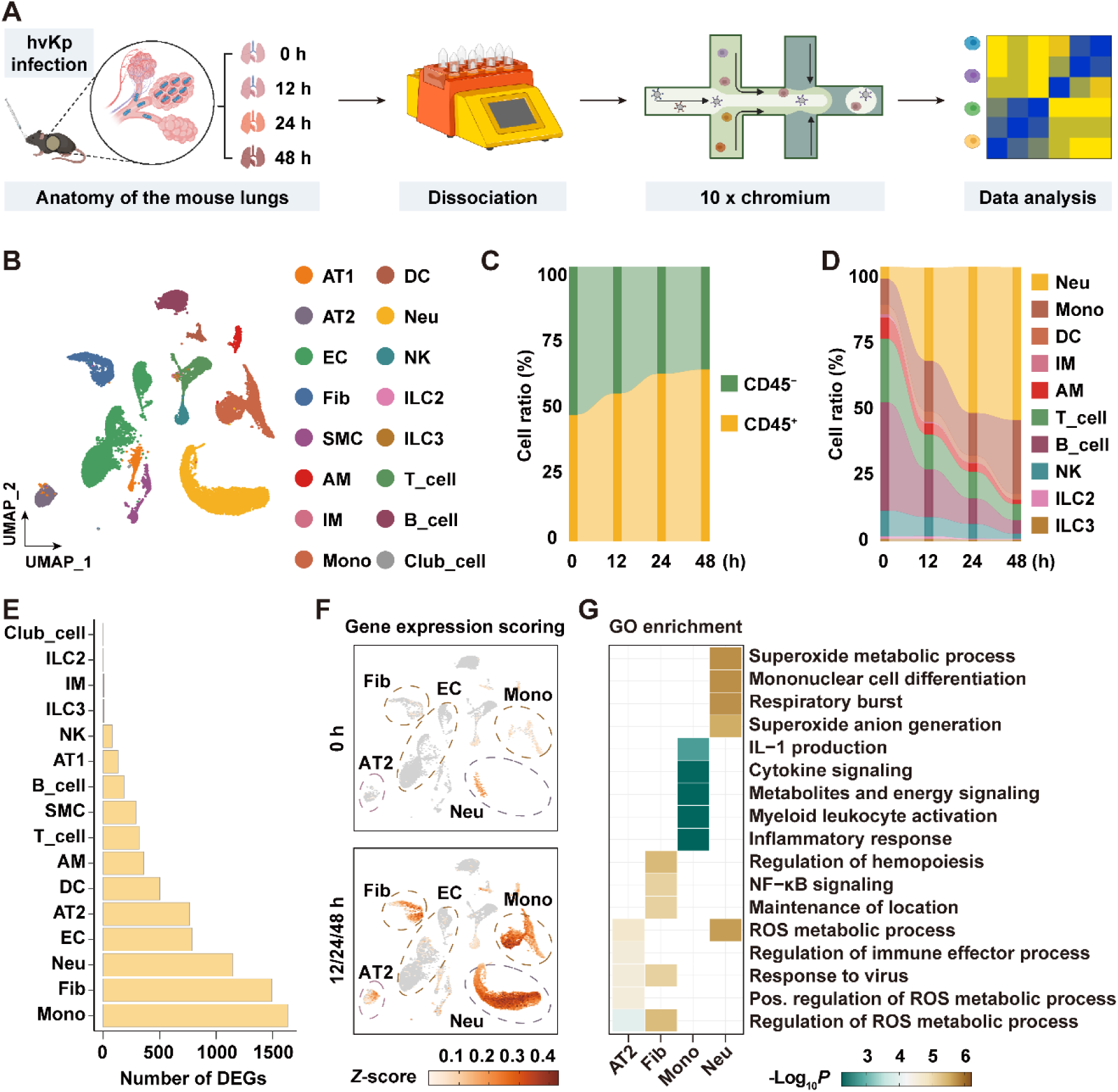
scRNA-seq analysis of cell classification and gene expression in the infected lung. (A) Experimental design for scRNA-seq. (B) UMAP plot of 16 cell types. (C) Count of CD45^⁻^ and CD45^⁺^ cells over time. (D) Count of different CD45^⁺^ cell types over time. (E) Numbers of differentially expressed genes in various cell types at 12/24/48 h relative to 0 h. (F) Scores of acute inflammation gene expression in various cell types at 12/24/48 h relative to 0 h. (G) GO pathways (y-axis) enriched from up-regulated genes for Fib, AT2, Mono, and Neu (x-axis).

### 3.2 Identification of Infection-activated Hyper-inflammatory IL-6 ^+^ CXCL1 ^+^ Fib_3 Subset

Fib, an essential component of pulmonary interstitial structure, had the capacity to respond to diverse signals including infections and subsequently changed into different subsets with diverse functionality, and some subsets could produce pro-inflammatory cytokines and chemokines, thereby regulating migration and infiltration of innate immune cells while exacerbating inflammatory cascades through intercellular interaction [26].

To explore the pro-inflammatory characteristics of Fib, we investigated their heterogeneity in the infected lung. First, scRNA-seq analysis could discriminate the 1,546 Fib cells finally analyzed into 3 transcriptionally distinct subsets Fib_1 to Fib_3 (Figure 2A). At the homeostatic state (0 h), there were Fib_1 and Fib_2 but not Fib_3, and Fib_1 exhibited a much higher proportion than Fib_2; with the progression of infection, the abundance of Fib_1 or Fib_2 was decreased while Fib_3 was increased rapidly, and at 48 h Fib_3 accounted for 97.01% of total Fib count (Figure 2A). The above temporal changes in the abundance of Fib_1 to Fib_3 were validated by STomics (Figure S6) and flow cytometry (Figure S7). Second, Fib_1 highly expressed the homeostatic marker genes such as *Itga8* and *Dcn* [27, 28, 29] and thus represented a quiescent Fib subset at homeostasis, while Fib_2 belonged to another quiescent Fib subset with high expression the homeostatic marker gene *Inmt* and *Npnt* [30]. Compared to Fib_1/2, Fib_3 was characterized by the significant up-regulation of multiple inflammation response pathways (Figure 2B) and pro-inflammatory genes (Figure S8A). In addition, mapping of the expression patterns of acute inflammation gene set GO:0002526 showed that the Fib_3 exhibited the prominent pro-inflammatory characteristics relative to Fib_1 and Fib_2 (Figure S8B,C). Therefore, Fib_3 mostly likely had the identity as an infection-activated hyper-inflammatory Fib subset. Third, as shown by pseudotime trajectory analysis, Fib_1/2 was located at the origin of the continuous trajectory while Fib_3 at its terminus (Figure S8D), and Fib_3 exhibited a higher distribution density at the pseudotime endpoint compared to Fib_1/2 (Figure S8E). Moreover, activation of several pro-inflammatory pathways was observed along the pseudotime trajectory of Fib cells (Figure S8F,G). These transcriptional dynamics were consistent with, though not proof of, a potential transition from homeostatic Fib_1/2 toward the hyper-inflammatory Fib_3 state. Fourth, a total of 6 pro-inflammatory cytokine (IL-6) and chemokine (CXCL1/10/14/16/19) genes were up-regulated in Fib_3 relative to Fib_1/2, and particularly IL-6 and CXCL1 could be recognized as the markers (Table S1) to discriminate Fib_3 from Fib_1/2 because of extreme low-levels of transcription of these 2 genes in Fib_1/2 (Figure 2C). Accordingly, multiplex immunofluorescence assays (Figure 2D) confirmed that the abundance of IL-6 ^+^ CXCL1 ^+^ Fib_3 was significantly increased in the lung at 48 h relative to 0 h.

Collectively, lung infection would induce the transition from homeostatic Fib_1/2 into infection-activated hyper-inflammatory Fib_3, which was characteristic of raised release of IL-6 and CXCL1. It was well-known that IL-6 and CXCL1 functioned as the crucial checkpoint activators of Neu trafficking during inflammatory response [31, 32]. The elevated production of IL-6 and CXCL1 by Fib_3 would promote Neu recruitment and inflammation progression in the infected lung (Figure 2E).

**FIGURE 2.**
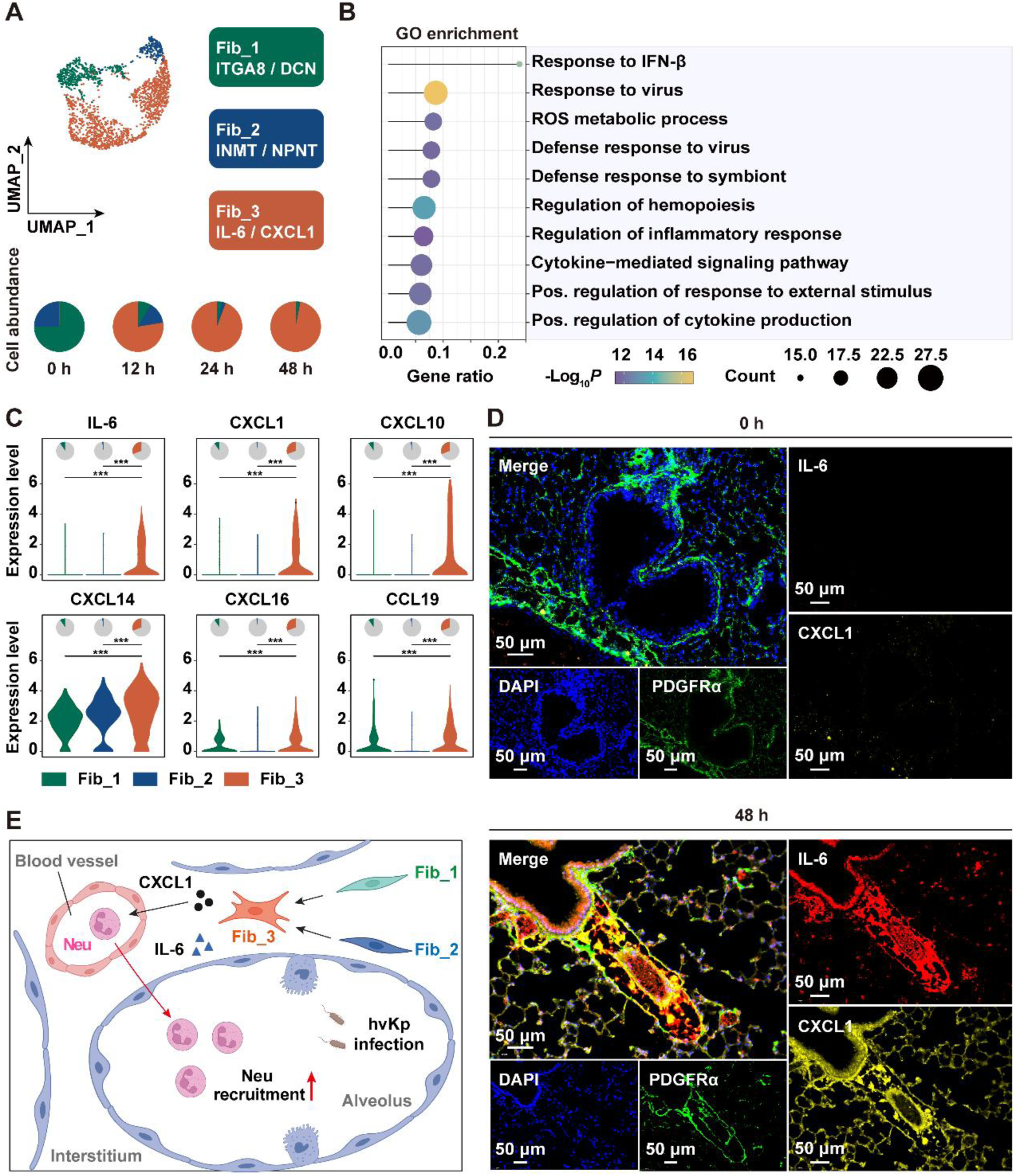
Emergence and function of IL-6 ^+^ CXCL1 ^+^ Fib_3 subset in the infected lung. (A) UMAP plot of Fib_1–Fib_3 with their markers (upper), together with pie charts (lower) showing temporal changes in cell abundance. See also the markers of Fib_1/2 in Figure S8A, and those of Fib_3 in (D). (B) Dot plot showing the top 10 GO pathways enriched from up-regulated genes in Fib_3 compared to Fib_1/2. All these pathways are closely related to inflammation response. (C) Violin plots showing the regulation of the 6 pro-inflammatory cytokine and chemokine genes in Fib_3 relative to Fib_1/2. Pie charts showing percentages of cells expressing corresponding genes. Significance is analyzed using one-way ANOVA with Bonferroni correction. *** P<0.001. All the above results are derived from scRNA-seq data. (D) Immunofluorescence staining of PDGFRA, IL-6, and CXCL1 in the lung tissues to detect IL-6 ^+^ CXCL1 ^+^ Fib_3 (infection-activated hyper-inflammatory subset). PDGFRα is used as a Fib-specific marker [30]. Representative images from n = 5 biologically independent mice per time point. (E) Schematic illustration of transition from homeostatic Fib_1/2 into infection-activated hyper-inflammatory Fib_3. Black arrows represent cell transition, while red arrows indicate cell recruitment. Fib_3 shows an elevated release of IL-6 and CXCL1, and will promote recruitment of Neu into the infected lung through the known CXCL1–CXCR2 axis [33].

### 3.3 Identification of Infection-activated Hyper-inflammatory CD14 ^+^ CXCL1 ^+^ AT2_2 Subset

As a primary natural barrier against respiratory pathogens, alveolar epithelial cells—including AT1 (covering 90% of alveolar surface) and AT2 (covering 10%)—played vital roles in pulmonary innate defense [34]. They recognized invading pathogens and swiftly initiated immune response by generating local inflammatory signals and modulating expression of cytokines and chemokines [34].

We investigated the heterogeneity of AT2 in the infected lung to explore its pro-inflammatory characteristics. First, 2 transcriptionally distinct subsets AT2_1 and AT2_2 were identified the 1,014 AT2 cells finally analyzed by scRNA-seq (Figure 3A; Figure S9). Under the homeostatic condition (0 h), there was massive AT2_1 but negligible AT2_2; with the progression of infection, the abundance of AT2_1 was decreased while AT2_2 was increased rapidly, and at 48 h AT2_2 accounted for 96.37% of total AT2 count (Figure 3A). The above temporal changes in the abundance of AT2_1 and AT2_2 were validated by STomics (Figure S10) and flow cytometry (Figure S11). Second, AT2_1 demonstrated high expression of the homeostatic marker gene *Etv5* [35], thereby representing a quiescent AT2 subset at homeostasis (Figure S10). Compared to AT2_1, AT2_2 was characterized by the significant up-regulation of multiple inflammation response pathways (Figure 3B) and pro-inflammatory genes (Figure S12A). In addition, mapping of the expression patterns of the acute inflammation gene set GO:0002526 [18] (Figure S12B,C) and the pro-inflammatory NF-κB/TNF/Hypoxia pathways from PROGENy [36] (Figure 3C) further confirmed the pro-inflammatory signatures in AT2_2 compared to AT2_1. These analyses established that AT2_2 might represent an infection-activated hyper-inflammatory AT2 subset. Third, pseudotime trajectory analysis revealed that AT2_1 was located at the initiation point of the continuous trajectory, while AT2_2 occupied the terminal endpoint (Figure S12D). Additionally, 2 pro-inflammatory pathways were activated along the pseudotime trajectory of AT2 cells (Figure S12E), suggesting a potential developmental relationship between homeostatic AT2_1 and infection-activated AT2_2 in the infected lung. Fourth, AT2_2 demonstrated the up-regulation of a total of 10 genes encoding pro-inflammatory cytokine (CSF2), chemokines (CXCL1, CXCL2, CXCL15, and CXCL17), and pattern recognition receptors (TLR2, TLR3, TLR4, TLR7, and CD14) relative to AT2_1 (Figure 3D). We defined CD14 (a co-receptor of TLR4 bounded by bacterial lipopolysaccharide to trigger inflammatory signaling [37]) and CXCL1 as the markers (Table S1) of AT2_2. Accordingly, multiplex immunofluorescence analysis (Figure 3E) confirmed a significant increase in the abundance of CD14 ^+^ CXCL1 ^+^ AT2_2 at 48 h compared to 0 h in the lung.

In summary, pulmonary infection drove the transition of homeostatic AT2_1 into pro-inflammatory AT2_2, which was characterized by elevated CD14 expression and amplified CXCL1 secretion to exacerbate Neu recruitment and inflammation progression in the infected lung (Figure 3F). In addition, the elevated secretion of CXCL1 by activated lung structural cell subsets Fib_3 and AT2_2 would initially trigger recruitment of Neu into the infected lung, potentially establishing the foundational pro-inflammatory immune microenvironment for subsequent inflammatory amplification.

**FIGURE 3.**
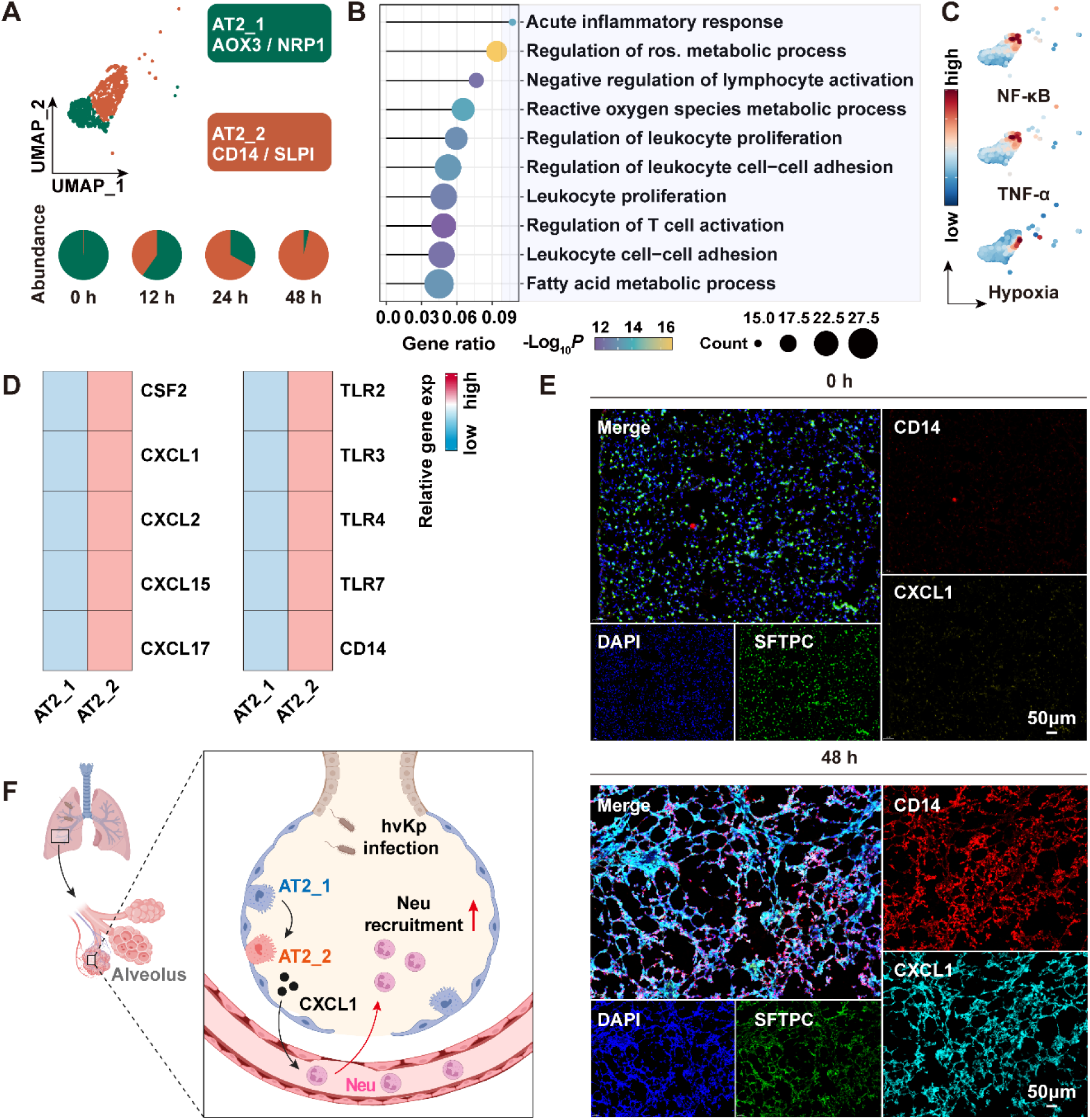
Emergence and function of CD14 ^+^ CXCL1 ^+^ AT2_2 subset in the infected lung. *(A)* UMAP plot of AT2_1 and AT2_2 with their markers (upper), together with pie charts (lower) showing temporal changes in cell abundance. See also the marker ETV5 of AT2_1 and the marker CD14 of AT2_2 in Figure S12A, and the marker CXCL1 of AT2_2 in (D). *(B)* Dot plot showing the top 10 GO pathways enriched from up-regulated genes in AT2_2 compared to AT2_1. All these pathways are closely related to inflammation response. (C) UMAP plots showing activity scores of NF-κB/TNF/Hypoxia pathways in AT2_1 and AT2_2. (D) Heatmaps showing expression levels of pro-inflammatory cytokines and chemokines (left) and pattern recognition receptors (right) in AT2_1 and AT2_2. All the above results are derived from scRNA-seq data. (E) Immunofluorescence staining of SFTPC, CD14, and CXCL1 in the lung tissues to detect CD14 ^+^ CXCL1 ^+^ AT2_2 (infection-activated hyper-inflammatory subset). SFTPC was used as an AT2-specific marker [38]. Representative images from n = 5 biologically independent mice per time point. (F) Schematic illustration of transition from homeostatic AT2_1 into infection-activated hyper-inflammatory AT2_2. Black arrows show cell transition, while red arrows indicate cell recruitment. AT2_2 displays an amplified release of CXCL1, and will promote recruitment of Neu into the infected lung through the known CXCL1–CXCR2 axis [33].

### 3.4 Identification of Infection-activated Hyper-inflammatory ARG1 ^+^ CXCL2 ^+^ Mono_3 Subset

As a circulating mononuclear phagocyte, Mono was recruited to the infected lung in response to activated signals of cytokines and chemokines, aiming to eliminate pathogens through phagocytosis and reactive oxygen species (ROS) production [3]. Mono could be classified into classical pro-inflammatory subset Mono^pi^ (CX3CR1^low^ Ly6C ^+^ CCR2 ^+^ ) and non-classical anti-inflammatory subset Mono^ai^ (CX3CR1^high^ Ly6C^-^ CCR2^-^) in mice [39].

We investigated the heterogeneity of Mono in the infected lung to explore its anti- and pro-inflammatory characteristics. First, scRNA-seq identified a total of 3 transcriptionally distinct subsets Mono_1 to Mono_3 from the 2904 Mono cells finally analyzed (Figure 4A; Figure S13). At the homeostatic state (0 h), there were Mono_1 and Mono_2 but not Mono_3, and Mono_1 exhibited a higher proportion than Mono_2; with the progression of infection, the abundance of Mono_1 was decreased, while Mono_2 and Mono_3 were increased rapidly, accounting for 41.50% and 45.77% of total Mono count at 48 h (Figure 4B). The above temporal changes in the abundance of Mono_1 to Mono_3 were validated by STomics (Figure S14) and flow cytometry (Figure S15). Second, as shown in Figure S16A, Mono_1 represented the non-classical anti-inflammatory Mono subset because of its high expression of ITGAL and CX3CR1 [39], while Mono_2 represented the classical pro-inflammatory Mono subset due to the high expression of Ly6C2 and CCR2 [39]. Compared to Mono_1/2, Mono_3 was characterized by the significant up-regulation of multiple inflammation response pathways (Figure 4C) and pro-inflammatory genes (Figure S16 B). In addition, mapping of the expression patterns of acute inflammation gene set GO:0002526 showed that the Mono_3 exhibited the prominent pro-inflammatory characteristics relative to Mono_1/2 (Figure S16C-E). Therefore, Mono_3 was recognized as an infection-activated hyper-inflammatory Mono subset, being different from the classic pro-inflammatory Mono_2 subset. Third, as shown by pseudotime trajectory analysis, Mono_1/2 were located at the origin of the continuous trajectory while Mono_3 at its terminus (Figure S16F), coinciding with up-regulated expression of acute inflammation and chemotaxis genes along the trajectory (Figure S16G). This suggested the potential transition from Mono_1/2 to Mono_3 in the infected lung. Fourth, a total of 12 pro-inflammatory cytokine (IL-1β, IL-36, and CSF3, Figure 4D) and chemokine (CCL2/3/4/5/7 and CXCL1/2/3/16, Figure 4E) genes were up-regulated in Mono_3 relative to Mono_1/2. We defined ARG1 (one of the most significantly top 10 up-regulated genes of Mono_3) and CXCL2 (a key Neu chemoattractant [40]) as the markers (Table S1) of Mono_3. Accordingly, multiplex immunofluorescence analysis (Figure 4F) confirmed a significant increase in the abundance of ARG1 ^+^ CXCL2 ^+^ Mono_3 at 48 h compared to 0 h in the lung.

In summary, we identified an infection-activated hyper-inflammatory subset Mono_3 in the infected lung, in addition to well-known Mono^ai^ (Mono_1) and Mono^pi^ (Mono_2). Pulmonary infection facilitated the transition of Mono_1/2 into Mono_3, with increased release of CXCL2. Since CXCL2 served as a powerful chemotactic factor for Neu [33], the heightened production of CXCL2 by Mono_3 would exacerbate Neu recruitment and inflammation progression in the infected lung (Figure 4G).

**FIGURE 4.**
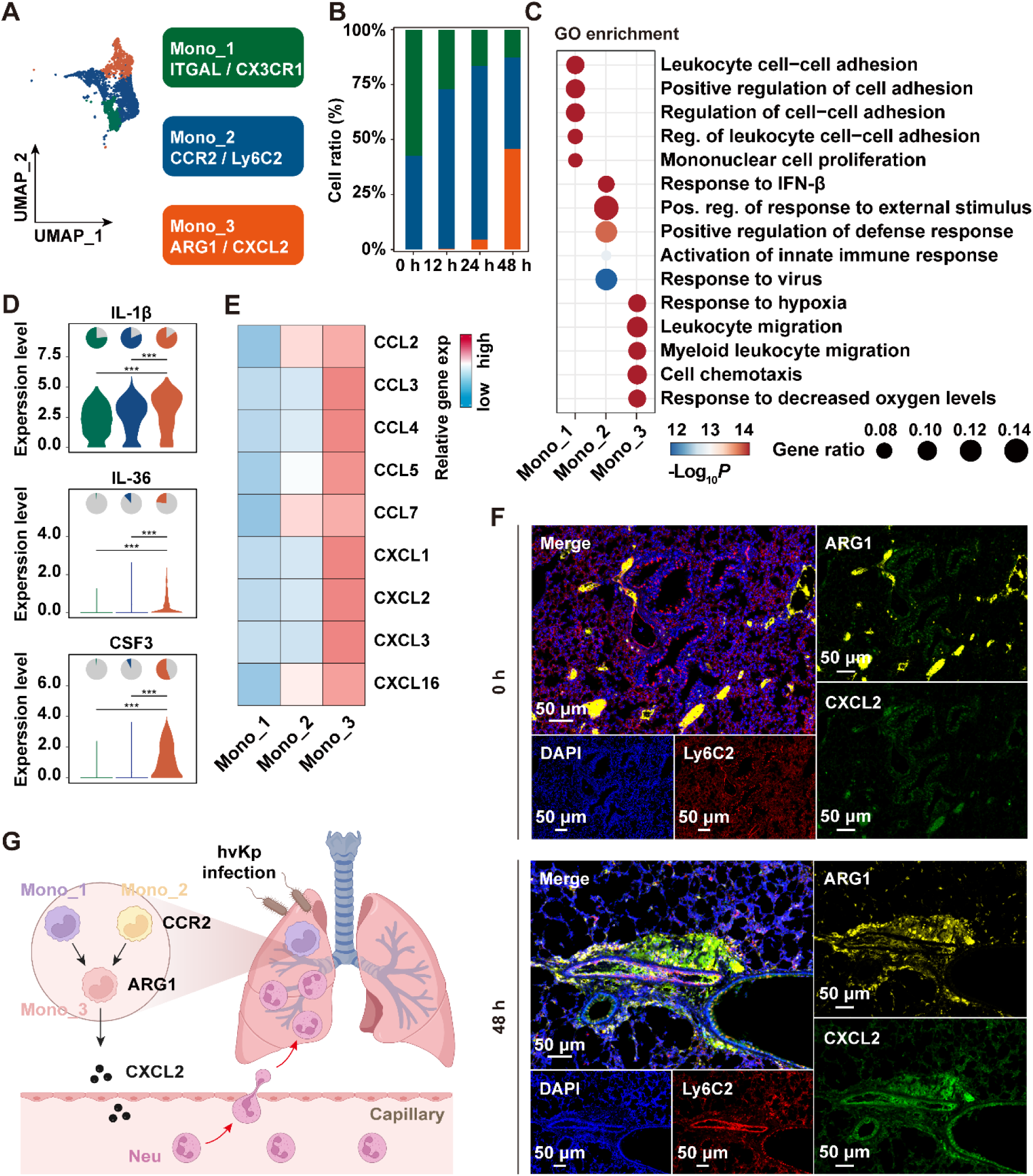
Emergence and function of ARG1 ^+^ CXCL2 ^+^ Mono_3 subset in the infected lung. (A) UMAP plot of Mono_1–Mono_3 with their markers (upper, see also Figure S16A), together with pie charts (lower) showing temporal changes in cell abundance. (B) Distribution of Mono subsets over time. The distinct cell subsets are differentiated by the color-coding scheme presented in (A). (C) Dot plot showing the top 10 GO pathways enriched from up-regulated genes in Mono_3 related to Mono_1/2. (D) Violin plots showing expression levels of pro-inflammatory cytokine genes in Mono_3 related to Mono_1/2. Pie charts show percentages of cells expressing corresponding genes. The distinct cell subsets are differentiated by the color-coding scheme presented in (A). Significance is analyzed using one-way ANOVA with Bonferroni correction. *** P<0.001. (E) Heatmap showing expression levels of chemokine genes in Mono_3 related to Mono_1/2. All the above results are derived from scRNA-seq data. (F) Immunofluorescence staining of Ly6C2, ARG1, and CXCL2 in the lung tissues to detect ARG1 ^+^ CXCL2 ^+^ Mono_3 (infection-activated hyper-inflammatory subset). Ly6C2 is recognized as a marker shared by Mono_2 and Mono_3 (Figure S15). Representative images from n = 5 biologically independent mice per time point. (G) Schematic illustration of transition from Mono_1/2 into infection-activated hyper-inflammatory Mono_3. Black arrows denote cell transition, while red arrows indicate cell recruitment. Mono_3 exhibits an improved release of CXCL2, and will promote recruitment of Neu into the infected lung through the known CXCL2–CXCR2 axis [33]. Pro-inflammatory Mono_2 subset will be recruited (not shown herein) into the infected lung through the known CCL2–CCR2 axis [39].

### 3.5 Identification of Infection-activated Hyper-inflammatory CD274 ^+^ CXCL2 ^+^ Neu_3 Subset

Neu circulated in the bloodstream and rapidly transmigrated across endothelium into pulmonary parenchyma upon lung infection, functioning as a pivotal effector cell to attack invading pathogens through degranulation, phagocytosis, reactive oxygen species (ROS) generation, and formation of Neu extracellular traps [3]. However, excessive Neu infiltration led to uncontrolled infections and immunopathology [3]. Recent high-throughput studies disclosed the existence of functionally diverse Neu subsets in pathological conditions, and moreover this cell heterogeneity differed among diseases [41, 42, 43].

We delineated the heterogeneity of Neu in the infected lung to explore its anti- and pro-inflammatory characteristics. First, a total of 3 distinct Neu subsets (Neu_1–Neu_3) were identified from the 6,324 Neu cells finally analyzed by scRNA-seq (Figure 5A). Under homeostatic conditions (0 h), only Neu_1 was detectable in the lung. With infection progression, Neu_1 abundance was progressively declined, while Neu_2 and Neu_3 exhibited rapid expansion, accounting for 24.08% and 75.65% of total pulmonary Neu count at 48 h, respectively. The above temporal changes in the abundance of Neu_1 to Neu_3 were validated by STomics (Figure S17) and flow cytometry (Figure S18). Second, Neu_1 exhibited the up-regulation of mature homeostatic Neu marker genes (such as *Cxcr2* and *Mmp8* [44]) (Figure S19A), thus representing the homeostatic anti-inflammatory Neu population. Neu_2 displayed the up-regulation of various granule protein genes (such as *Camp*, *Ngp*, and *Ltf* [45]) (Figure S19A), along with the higher expression scores of granule gene sets (Figure S19B). Neu_3 showed the up-regulation of multiple inflammatory pathways (Figure 5B) and pro-inflammatory genes (such as *Saa3*, *Ccl3 and Ccl4)* (Figure S19A), along with the higher expression scores of the following 2 gene sets: acute inflammation (Figure 5C), and cell chemotaxis (Figure S19B). In addition, Neu_3 emitted robust signals related to cell adhesion, chemotaxis, and inflammation, which acted on Neu_1/2 (Figure S20). Therefore, Neu_3 mostly likely had the identity as an infection-activated hyper-inflammatory Neu subset, being different from the classic degranulation-related pro-inflammatory Neu subset (Neu_2). Third, trajectory analysis showed the start from Neu_1 toward Neu_2 and Neu_3, respectively (Figure S21). Fourth, a total of 10 genes encoding pro-inflammatory cytokines (TNF-α and G/M-CSF) and chemokines (CCL3/4/5/9 and CXCL2/3/10) were up-regulated in Neu_3 relative to Neu_1/2 (Figure 5D). We defined CD177 and CYBB (both encoding up-regulated granule genes) as the markers of Neu_2, and additionally CD274 (one of the most significantly 10 up-regulated genes of Neu_3) and CXCL2 (a key Neu chemoattractant [40]) as the markers of Neu_3 (Table S1). Accordingly, multiplex immunofluorescence analysis (Figure 5E) confirmed a significant increase in the abundance of CD177 ^+^ CYBB ^+^ Neu_2 and CD274 ^+^ CXCL2 ^+^ Neu_3 at 48 h compared to 0 h in the lung.

To further explore whether the hyper-inflammatory characteristics of Neu_3 exhibited lung specificity, we performed the second-round scRNA-seq to compare Neu samples sorted from the bloodstream and lung. We integrated the 7,908 Neu cells from the second-round sequencing with the 6,324 Neu cells from the first-round for clustering analysis, and similarly identified 3 Neu subsets designated C_1–C_3. Systematic analysis revealed that C_1–C_3 showed the high consistency with Neu_1–Neu_3, respectively, with respect to cellular abundance changes, differential gene expression, and pseudotemporal development (Figure S22). Flow cytometry verified the increasing trend for the abundance of Neu_2 and Neu_3 in both the bloodstream and lung over time (Figure S18). The presence of C_1–C_3 (corresponding to Neu_1–Neu_3) in both the bloodstream and lung confirmed that the heterogeneity of Neu observed in the lung had already occurred in the bloodstream.

In summary, pulmonary infection would promote the transition of Neu_1 into infection-activated hyper-inflammatory Neu_3, with improved release of CXCL2 to promote excessive recruitment of Neu into the infected lung (Figure 5F).

**FIGURE 5.**
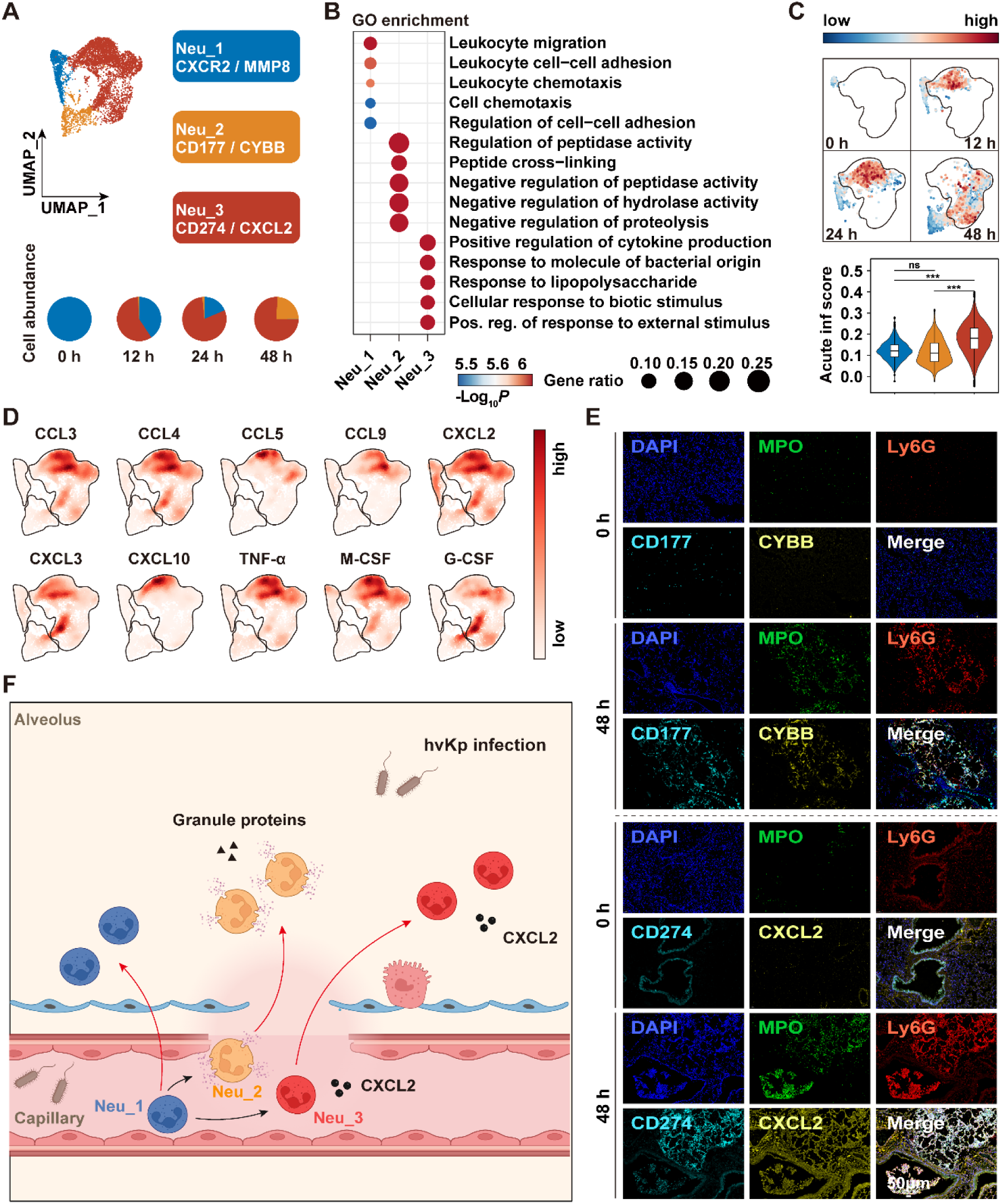
Emergence and function of CD274 ^+^ CXCL2 ^+^ Neu_3 subset in the infected lung. (A) UMAP plot of Neu_1–Neu_3 with their markers (upper), together with pie charts (lower) showing temporal changes in cell abundance. See also the markers of Neu_1/2 in Figure S16A, and those of Neu_3 in (D). (B) Dot plot showing the top 10 GO pathways enriched from up-regulated genes in Neu_1–Neu_3. (C) UMAP plots showing expression patterns of acute inflammation gene set GO:0002526 in Neu_1 to Neu_3, together with violin plot showing statistical scores of acute inflammation gene expression over time. Significance is analyzed using one-way ANOVA with Bonferroni correction. ns, not significant; *** P<0.001. (D) UMAP plots showing expression patterns of the 10 pro-inflammatory cytokine and chemokine genes. All the above results are derived from scRNA-seq data. (E) Immunofluorescence staining of MPO, Ly6G, CD177, and CYBB in the lung tissues to detect CD177 ^+^ CYBB ^+^ Neu_2 (upper), and that of MPO, Ly6G, CD274, and CXCL2 to detect CD274 ^+^ CXCL2 ^+^ Neu_3 (lower) (infection-activated hyper-inflammatory subset). MPO and Ly6G are used as the Neu-specific markers [46]. Representative images from n = 5 biologically independent mice per time point. (F) Schematic illustration of cell transition of Neu_2/3. Black arrows represent cell transition, while red arrows indicate cell recruitment. It seemed that Neu_3 and Neu_2, both exhibiting pro-inflammatory property, are separately differentiated from Neu_1, a homeostatic anti-inflammatory Neu subset. This cell transition has already occurred in the bloodstream. Neu_2 represents the classic granule protease-secreting Neu subset [47], while Neu_3 is an infection-activated hyper-inflammatory Neu subset highly secreting CXCL2. Through the known CXCL2–CXCR2 axis [48], Neu_3 will promote the recruitment of Neu_1/2/3 in the infected lung. With infection progression, excessive Neu accumulation in the infected lung will exacerbate lung injury.

### 3.6 Cell–cell Communication among Fib_3, AT2_2, Mono_3, and Neu

Emerging evidences highlighted a complex crosstalk between lung structural and innate immune cells, which fine-tuned the circuitry of immune response and finally determined immune and pathologic outcomes of lung inflammation and damage [49].

We analyzed intercellular communication patterns among Fib_3, AT2_2, Mono_3, and Neu to further confirm their roles in recruiting Neu during pulmonary infection. First, CellChat analysis (Figure 6A) revealed that there was no detectable cell–cell signaling among Fib_3, AT2_2, Mono_3, and Neu at homeostasis (0 h), and moreover the former 3 cell types were virtually absent under infection-free conditions. Following infection, Fib_3 and AT2_2 emerged at 12 h and since then communicated with Neu, while Mono_3 occurred at 24 h and since then communicated with Neu. The temporal escalation of these cell–cell interaction was further corroborated by comparative analysis of global communication networks over time (Figure S23). Second, a total of 7 pro-inflammatory pathways, including 6 chemotaxis pathways CSF, COMPLEMENT, CXCL, and TNF [50], CCL [51], IL-6 [52], and IL-1 [53, 54] alongside one adhesion pathway ICAM [55], were involved in communicational actions among Fib_3, AT2_2, Mono_3, and Neu (Figure 6B). Fib_3 emitted CSF, COMPLEMENT, CXCL, and IL-6 signals to Neu. AT2_2 transmitted CSF, COMPLEMENT, ICAM, and CXCL signals to Neu. Mono_3 delivered COMPLEMENT, CCL, CXCL, IL-1, and IL-6 signals to Neu. Neu drove all these pathway except for IL-6. All these 4 cell types delivered CXCL signals to Neu (Figure 6B,C; Table S7). Third, CXCL signals used by these 4 cell types to communicate with Neu primarily involved the following 5 predominant CXCL–CXCR axes: CXCL1–CXCR2, CXCL2–CXCR2, CXCL3–CXCR2, CXCL5–CXCR2, and CXCL12–CXCR4 (Figure S24). Except for CXCL12–CXCR4 [56], all the other 4 axes were known to contribute to recruit Neu into infected mucosal sites [57]. Specifically, Fib_3 secreted CXCL1, AT2_2 produced CXCL1/5, while Mono_3 and Neu released CXCL2/3, and all these produced CXCL ligands were capable of interacting with CXCR2 receptor on Neu surface (Figure 6D). These findings were consistent with the expression patterns of corresponding genes: CXCL1 showed elevated expression in Fib_3 and AT2_2, CXCL5 was highly expressed in AT2_2, CXCL2/3 exhibited abundant expression in Mono_3 and Neu, and CXCR2 expression was exclusively enriched in Neu (Figure 6E; Figure S25). Multiplex immunofluorescence analysis confirmed that the co-localization of CXCR2 with each of Fib_3, AT2_2, Mono_3, and Neu in the lung was enhanced at 48 h relative to 0 h (Figure S26).

In summary, there was an active multicellular crosstalk involving Fib_3, AT2_2, Mono_3, and Neu in the infected lung (Figure 6F). All these 4 cell types acted as the source cells, while only Neu was recognized as the primary target cell. CXCL–CXCR signaling acted as the principal contributor of this cell–cell communication. At least 4 different CXCL–CXCR axes were involved in this communication, depended on interaction of CXCL1/2/3/5 ligands, secreted by the 4 source cells, with CXCR receptor on the target Neu. These 4 CXCL–CXCR axes would collectively act to recruit Neu into the infected lung.

**FIGURE 6.**
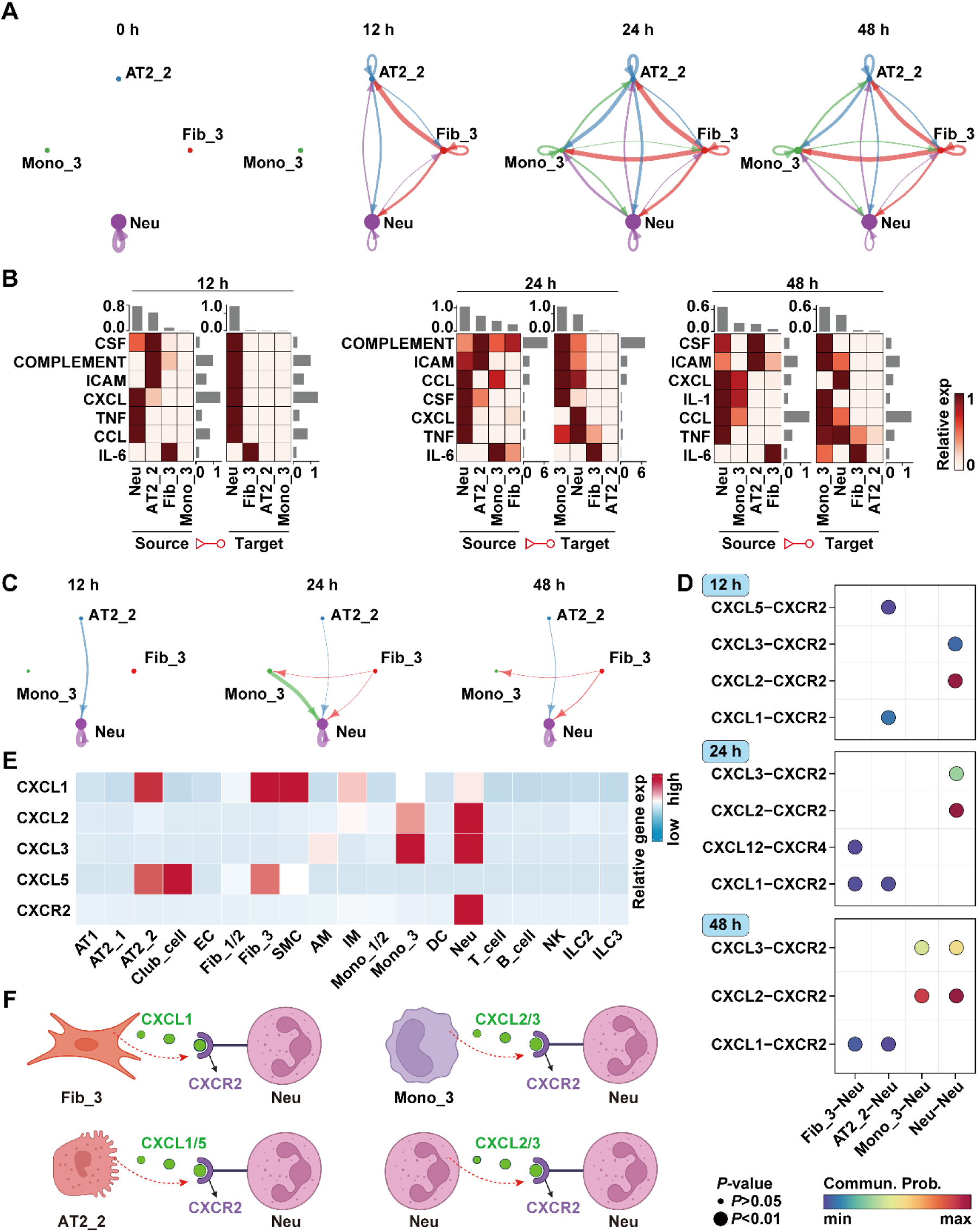
Cell–cell communication among Fib_3, AT2_2, Mono_3, and Neu in the infected lung. All the results were derived from scRNA-seq data. (A) Circle plots showing interaction networks revealed by CellChat analysis. Two potentially crosstalk-engaged cell types are connected by trajectory arrows. Arrow colors indicate signals secreted by source cell types. Line thicknesses show interaction frequencies between two cell types. Circles represent auto-secretory patterns. (B) Heatmaps showing intercellular signaling patterns of the 7 pro-inflammatory pathways (x-axis) between source and target cells (y-axis) over time. Upper bar charts quantify emission (left) and reception (right) signals for different cell types, while right-side bar charts quantify emission (left) and reception (right) signals for different pathways. (C) Circle plots of showing interaction of CXCL pathways with cells. Two potentially crosstalk-engaged cell types are connected by trajectory arrows. Arrow colors indicate CXCL signals secreted by source cell types. Line thicknesses show interaction frequencies between two cell types. Circles represent auto-secretory patterns. (D) CXCL–CXCR axes identified for source–target cell pairs. (E) Heatmap showing expression levels of CXCL1/2/3/5 and CXCR2 in all identified cell types. (F) Schematic illustration of action of CXCL–CXCR axes in promoting Neu recruitment. CXCL1/2/3/5 ligands are secreted by Fib_3, AT2_2, Mono_3, and Neu, and interact with CXCR2 receptor on Neu surface.

### 3.7 Neu_3 as a Signaling Amplifier Driving Lung Inflammation Progression

As revealed by ELISA measurement of BALF samples (Figure S27A) as well as scRNA-seq analysis of lung tissues (Figure S27B), there was a marked up-regulation of at least 10 major pro-inflammatory cytokines (TNF-α, IL-1β, IL-6, and CSF-3) and chemokines (CCL2, CCL3, CCL4, CXCL1, CXCL2, and CXCL10) in the infected lung. In addition, scoring with the cytokine production gene set GO:0001819 (including 716 genes) and the chemokine production gene set GO:0032642 (comprising 132 genes) revealed that the infected lung exhibited notable pro-inflammatory signatures (Figure S27C,D). Importantly, expression scores of these 2 gene sets in Neu_3 were significantly higher than those in all the other identified cell types (Figure S27E-F). Furthermore, CellChat analysis (Figure S28) revealed that, among all identified cell types, Neu_3 had the strongest overall communication strength by activating a collection of 13 major pro-inflammatory pathways (TNF, IL-1, IL-6, CCL, CXCL, COMPLEMENT, ICAM, VCAM, MIF, PAR, CSF, SPP1, and GALECTIN) [58, 59, 60]. These findings suggested that inflammation progression in the infected lung was primarily driven by Neu_3.

To better understand the roles of Neu_3 in mediating inflammation progression, we investigated intercellular communication networks between Neu_3 and all identified cell types. First, we found that there was no communication associated with Neu_3 in the infection-free lung, as Neu_3 was absent at homeostasis (0 h). However, CellChat analysis (Figure 7A) revealed that Neu_3 exhibited strong signaling to structural cells (AT1, AT2, AT2_2, Fib, Fib_3, SMC, EC) and immune ones (Mono, Mono_3, AM, IM, DC, Neu_1, Neu_2, Neu_3, NK, ILC3) in the infected lung. Second, Neu_3 activated 7 (ICAM, COMPLEMENT, CSF, CCL, CXCL, TNF, and IL-1) out of the above 13 pro-inflammatory pathways, which targeted 9 target cell types including IM, Mono, AM, Neu_1, Neu_2, Neu_3, NK, DC, and ILC3 (Figure S29). Third, ligand-receptor pairing analysis showed that Neu_3 (Figure 7B) exhibited the up-regulation of 7 pro-inflammatory cytokines and chemokines, which interacted with their corresponding receptors. These included TNF-α (targeting TNFRSF1A and TNFRSF1B), CSF-3 (targeting CSF-3R), IL-1β (targeting IL-1RAP), CCL3 (targeting CCR1), CCL4 (targeting CCR5), CXCL2 (targeting CXCR2), and CXCL10 (targeting CXCR3). Fourth, multiplex immunofluorescence assays (Figure 7C) confirmed an increased abundance of TNF-α and CCL3 within Neu_3 in the lung at 48 h compared to 0 h.

In summary, once recruited to the infected lung, Neu_3 released several pro-inflammatory cytokines and chemokines to communicate with its target cells including itself, hereby functioning as a signal amplifier to promote inflammation progression (Figure 7D). This study presented a diagram outlining the newly identified infection-activated hyper-inflammatory Neu_3 subset, which mediated dysregulated inflammatory amplification during cell–cell interaction between pulmonary structural and innate immune cells in the context of a lethal bacterial lung infection.

**FIGURE 7.**
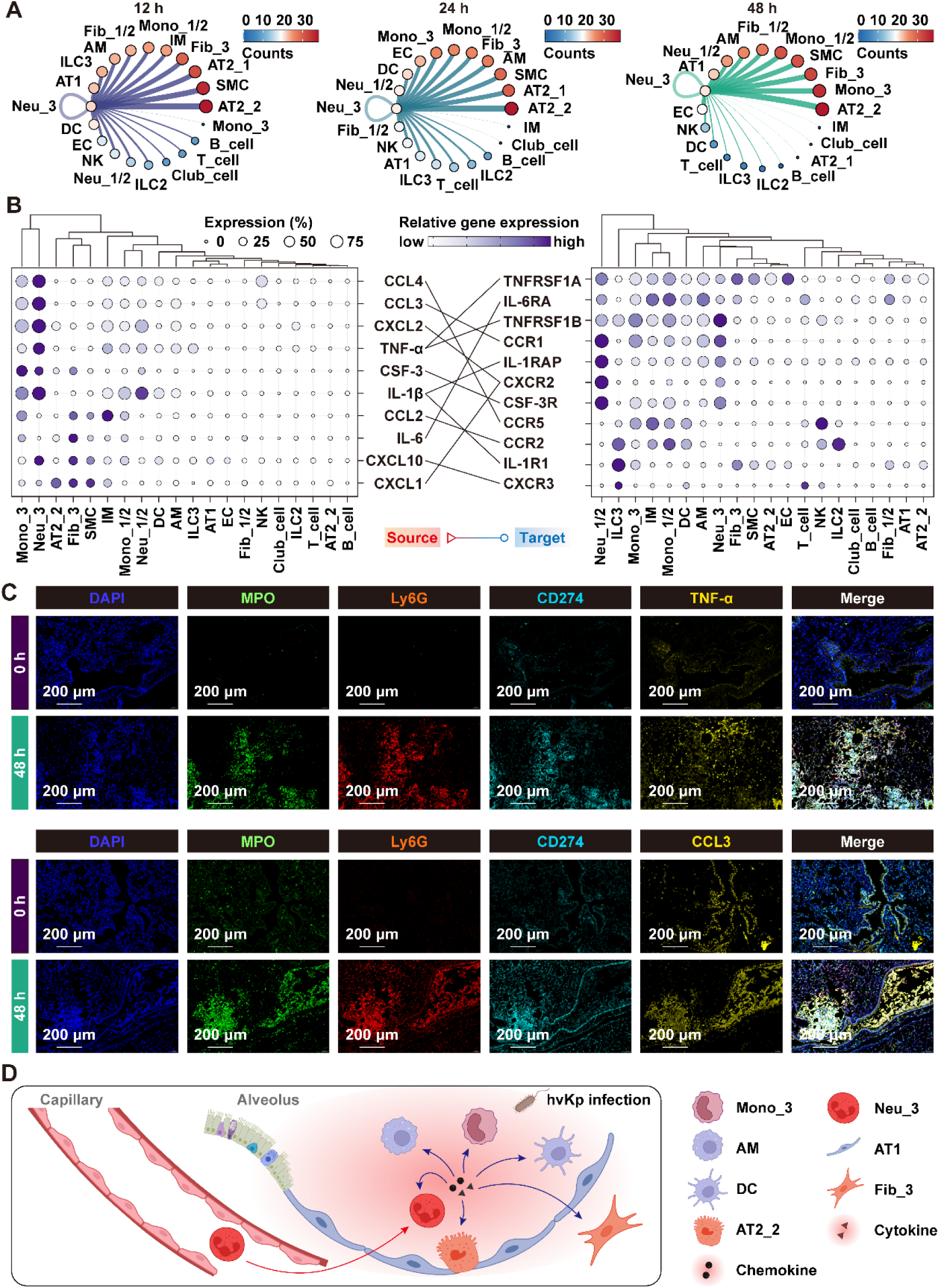
Signal-amplifying role of Neu_3 during inflammation progression. (A) Circle plots showing interaction networks between Neu_3 and all identified cell types revealed by CellChat analysis. Each circle represents a cell type. Circle colors and line thicknesses show interaction strengths between two cell types. (B) Dotplot showing ligand-receptor pairing analysis of cytokines and chemokines. Left: expression profiles of cytokine and chemokine genes across cell types at single-cell resolution. Right: expression profiles of corresponding receptor genes. Matched ligand-receptor pairs are interconnected by lines. All the above results are derived from scRNA-seq data. (C) Immunofluorescence staining of MPO, Ly6G, CD274, and TNF-α (upper), and MPO, Ly6G, CD274, and CCL3 (lower) to detect CD274 ^+^ Neu_3 in the lung. Representative images from n = 5 biologically independent mice per time point. (D) Schematic illustration of signal-amplifying role of Neu_3. Red arrows indicate cell recruitment, while blue arrows stand for action of cytokines or chemokines on target cells. Neu_3, as a source cell, releases multiple pro-inflammatory cytokines and chemokines, communicating with its target cells including itself.

### 3.8 Cross-pathogen Conservation of Hyper-inflammatory Cell States and Cellular Communication

To investigate whether hyper-inflammatory cell states observed in our hvKp infection model similarly occurred in pneumonia induced by other common pathogens, we mapped the specific signatures of Fib_3, AT2_2, Mono_3, and Neu_3 to the following 6 public scRNA-seq datasets (Figure 8A): bacterial pneumonia induced by *Klebsiella pneumoniae* [KP] [9], *Pseudomonas aeruginosa* [PA] [24], or *Staphylococcus aureus* [SA] [21], mixed microbial/sepsis model (CLP) [22], acute lung injury caused by ricin [RT] [7], and pneumonia resulted from influenza virus [IV] [23].

First, except for dataset IV which lacked structural cells and thus showed no AT2_2- or Fib_3-positive cells, the hyper-inflammatory cell subsets Fib_3, AT2_2, Mono_3, and Neu_3 analogous to those in hvKp infection were detected across all other pneumonia models (Figure 8B). In bacterial infection contexts, all these 4 cell states showed robust conservation, with predicted proportions of positive subsets ranging from 15% to 92% across infection models. Second, compared to steady-state controls, hyper-inflammatory cell subsets exhibited significantly elevated signature scores in the infected lung (Figure 8C). Specifically, AT2_2 and Neu_3 scores were higher than controls in all infection groups, while Fib_3 and Mono_3 displayed infection-specific increases in KP and RT models. Third, 10 key cytokines and chemokines (CXCL1/2/10, CCL2/3/4, IL-6, TNF-α, IL-1β, and CSF-3) were broadly up-regulated in all pneumonia models except CLP, with higher fold-changes (>2) in bacterial models (Figure 8D). Fourth, ligand–receptor analysis revealed a conserved cell–cell communication network centered on CXCL–CXCR2 axes, among which CXCL2–CXCR2 showed the highest communication probability and thus was recognized as the predominant axis (Figure 8E–F).

Collectively, the hyper-inflammatory cell states and cell–cell communication circuits defined in hvKp infection represented a conserved host program in bacterial pneumonia contexts, in which Fib_3/AT2_2/Mono_3/Neu_3 together with CXCL–CXCR2 axes played key pro-inflammatory roles (Figure 8G).

**FIGURE 8.**
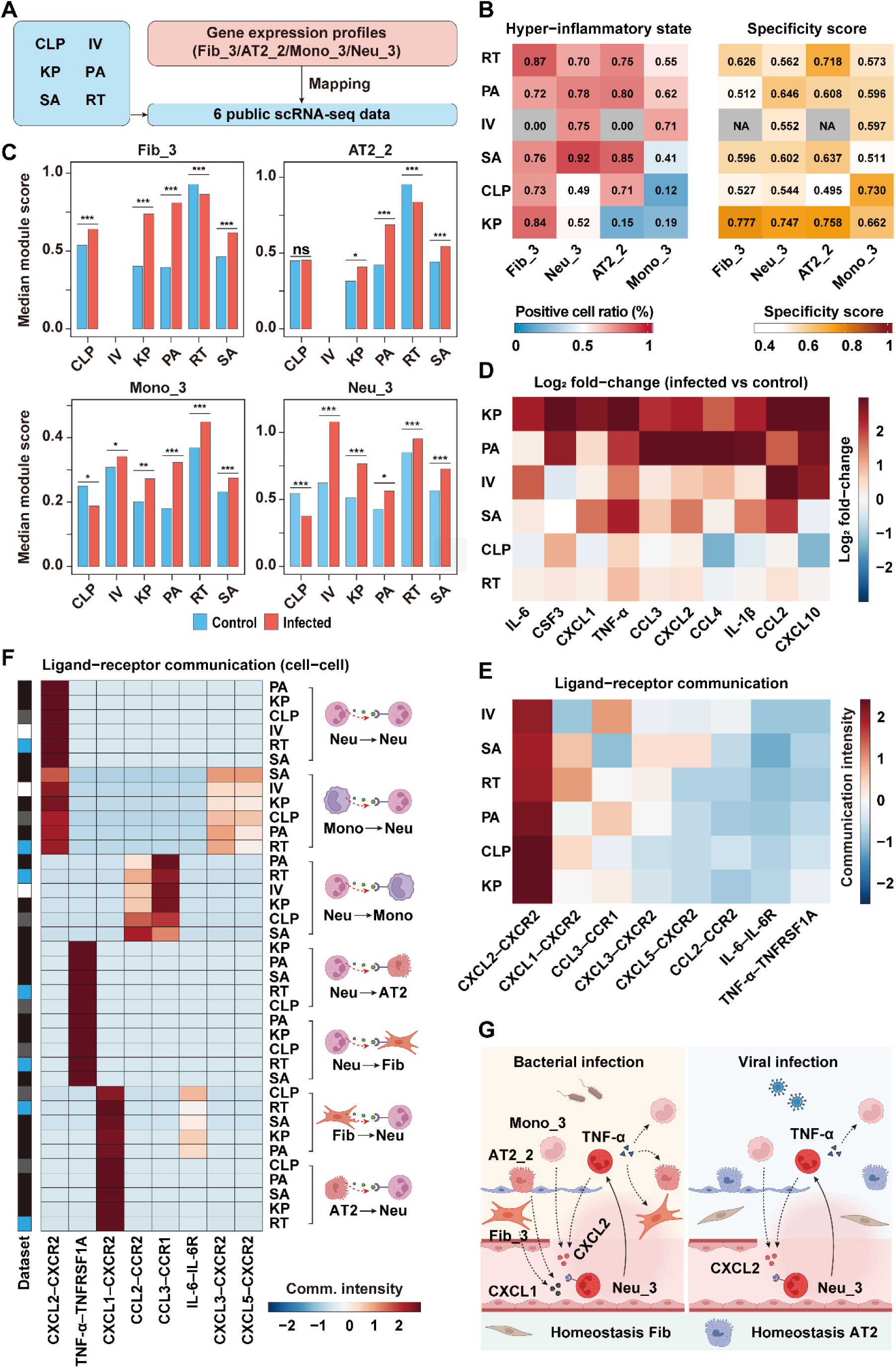
Cross-pathogen analysis of hyper-inflammatory cell states and cell–cell communication. (A) Mapping workflow and datasets. The 6 public scRNA-seq datasets (i.e. 6 distinct pneumonia models) were analyzed by using lineage-stratified signature scoring based on our hvKp atlas. (B) Heatmap showing fractions of signature-positive cells (left), and specificity scores for enrichment of hvKp-derived signatures (right) in public scRNA-seq datasets. (C) Bar plots showing median signature (module) scores for Fib_3, AT2_2, Mono_3, and Neu_3 within their respective lineages in each dataset. Blue: control. Red: infection. Significance is analyzed using one-way ANOVA with Bonferroni correction. ns, not significant, * P<0.05, ** P<0.01, *** P<0.001. (D) Heatmap showing expression levels of pro-inflammatory cytokines and chemokines in the infected lung across datasets. (E) Heatmap showing intercellular signaling intensities across 4 pro-inflammatory pathways (CXCL, CCL, TNF, and IL-6) in the infected lung across datasets. (F) Heatmap showing intercellular signaling intensities across 4 pro-inflammatory pathways (CXCL, CCL, TNF, and IL-6) between source–target pairs in the infected lung across datasets. (G) Schematic illustrating of common hyper-inflammatory cell states and cell–cell communication circuits across 6 pneumonia models. Black arrows denote cell recruitment, whereas red arrows indicate secretion of pro-inflammatory mediators. In bacterial pneumonia contexts, Fib_3, AT2_2, Mono_3, and Neu_3 collectively drive Neu recruitment and inflammatory amplification via CXCL1/2–CXCR2 axes. By contrast, in viral pneumonia contexts, Mono_3 and Neu_3 primarily mediate Neu recruitment and inflammation amplification through the same axes.

### 3.9 Temporal CXCR2 Inhibition Unmasked a Therapeutic Window

Given the central role of CXCL2–CXCR2 axis in Neu recruitment, we hypothesized that blocking this pathway to limit Neu influx would ameliorate disease severity. To interrogate the temporal role of CXCR2 signaling, we administered CXCR2 inhibitor AZD5069 at the early (12 h) or late (36 h) stage in our lethal hvKp model (Figure 9A). Survival analysis showed that all infected cohorts ultimately succumbed, but with distinct kinetics (Figure 9B). Vehicle-treated controls had a median survival of approximately 1.5 d, with complete mortality by day 2.5. Early inhibition accelerated mortality, with all mice dying by day 2. By contrast, late inhibition delayed disease progression, postponing the onset of mortality, extending median survival to 2.5 d, and delaying complete death until day 3. Histopathology at 48 h (the peak stage of inflammation) mirrored the survival results (Figure 9C). The vehicle-treated and early-inhibition groups exhibited severe lung injury characterized by hemorrhage, alveolar damage, and edema. The late-inhibition group showed markedly reduced parenchymal injury.

Taken together, although late CXCR2 inhibition did not ultimately prevent death in this high-inoculum model, it clearly delayed death and mitigated acute lung injury. These functional data supported that Neu was massively recruited at the late stage (48 h) of infection—likely manifesting as Neu_3 amplification—which propagated lung injury primarily via CXCL2–CXCR2 axis (Figure 9D). Effective therapy using CXCR2 inhibitor AZD5069 at the late stage (48 h) identified a potential therapeutic window.

**FIGURE 9.**
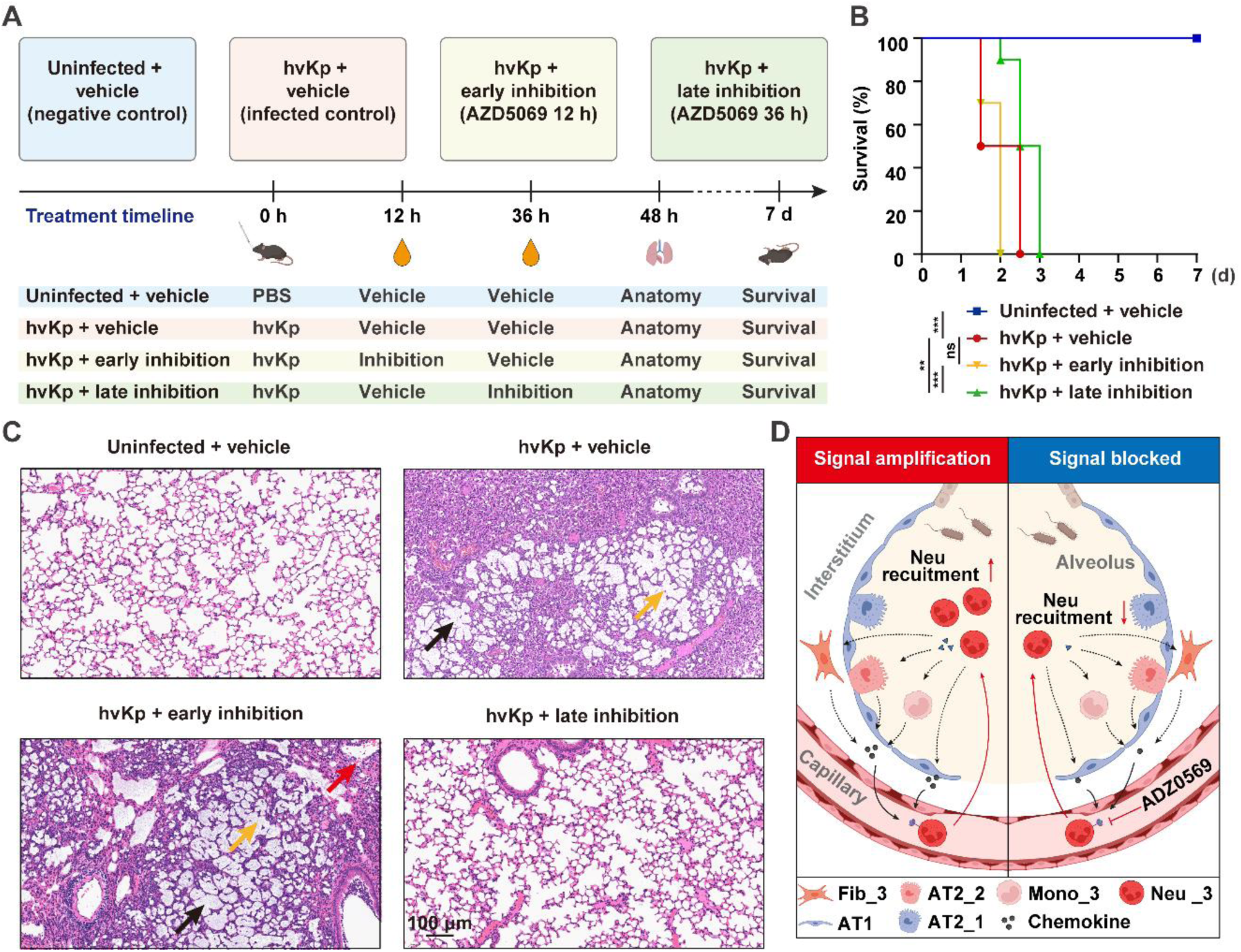
Effect of CXCR2 inhibition during infection. (A) Experimental design. Mice are intratracheally infected with hvKp and treated with CXCR2 inhibitor AZD5069 at early (12 h) or late (36 h) stage post infection. Vehicle-treated mice served as controls. Top: group designations. Bottom: treatment timeline relative to infection. (B) Kaplan–Meier survival curves. Late inhibition significantly delays mortality compared to vehicle control, whereas early inhibition accelerates lethality. Statistical significance is assessed by log-rank (Mantel–Cox) test. ns, not significant, ** P<0.01, *** P<0.001. n = 10 biologically independent mice per group. (C) Representative H&E-stained lung sections at 48 h. Vehicle-treated and early-inhibition groups exhibit severe inflammation. By contrast, late inhibition markedly attenuates lung pathology. Black arrowheads indicate edema. Yellow arrowheads denote alveolar structure disruption. Red arrowheads mark hemorrhage. Scale bar: 100 µm. Representative images from n = 4 biologically independent mice per group. (D) Diagram illustrating action of AZD5069 inhibition. Hyper-inflammatory cell subsets Fib_3, AT2_2, Mono_3, and Neu_3 secrete CXCL1/2 (black dots), which recruit additional Neu via CXCR2 (black arrows). Recruited Neu releases pro-inflammatory mediators (triangles, dashed lines), amplifying inflammation. Late CXCR2 inhibition using AZD5069 disrupts this feed-forward loop, reducing pathological Neu influx and mitigating lung injury. This inhibition can delay death but cannot alter ultimate mortality in this lethal infection model.

## 4 Discussion

Lethal bacterial pneumonia remained a leading cause of respiratory mortality, yet the cellular dynamics underlying its immunopathology were incompletely understood. By integrating scRNA-seq, STomics, and conventional immunological approaches in a mouse model of hvKp-induced lethal pneumonia, this study aimed to provide a systems-level view of cellular ecosystem in the infected lung. We delineated the heterogeneity and intercellular crosstalk among structural cells (Fib and AT2) and innate immune cells (Mono and Neu) in the infected lung (Figure 10). The findings revealed that homeostatic cell subsets—Fib_1/2, AT2_1, and Mono_1—could transform into infection-activated hyper-inflammatory subsets—Fib_3, AT2_2, and Mono_3, respectively, in the infected lung. At the same time, homeostatic Neu_1 could change into the classic degranulation-related pro-inflammatory Neu_2, as well as the infection-activated hyper-inflammatory Neu_3, in the peripheral blood. All together, we identified a total of 4 infection-activated hyper-inflammatory cell subsets Fib_3, AT2_2, Mono_3, and Neu_3, which significantly secreted the hallmarked CXCL chemokines and thereby facilitated recruitment of Neu into pulmonary sites (Figure 10). Importantly, analogous hyper-inflammatory cell states were detected across multiple independent datasets of bacterial pneumonia (Figure 8), indicating that the observed cellular reprogramming represented a broadly conserved host response to severe pulmonary insults rather than a pathogen-specific phenomenon [41, 42].

This work found an active multicellular crosstalk among Fib_3, AT2_2, Mono_3, and Neu, all of which functioned as the source cells to act on the primary target cell Neu, and CXCL–CXCR signaling acted as the principal contributor of this cell–cell communication (Figure 7). Notably, recruited Neu_3 significantly released multiple pro-inflammatory cytokines and chemokines that acted on Fib_3, AT2_2, Mono_3, and even itself. As a result, Neu_3 functioned as an amplifier of pre-inflammatory signals, leading to excessive Neu infiltration into the infected lung. In summary, bacterial lung infection profoundly altered the cellular heterogeneity of pulmonary Fib, AT2, Mono, and Neu, polarizing them toward an infection-activated hyper-inflammatory phenotype (i.e. reprogramming of Fib_3, AT2_2, Mono_3, and Neu_3) that promoted excessive Neu recruitment and ultimately resulted in acute lung injury (Figure 10).

**FIGURE 10.**
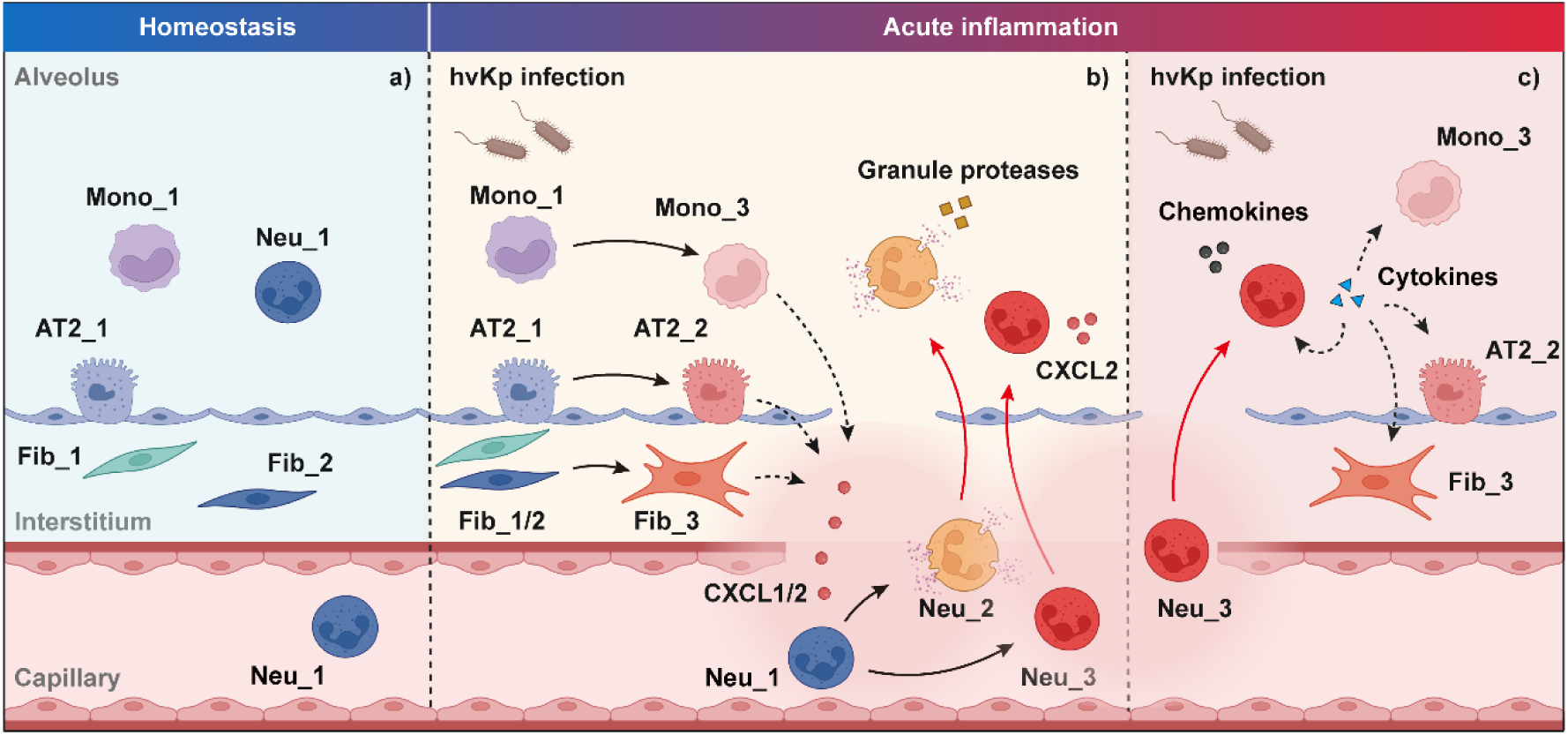
Schematic illustration of interaction among Fib, AT2, Mono, and Neu in the infected lung. a) Homeostatic cell subsets, including quiescent Fib_1/2, AT2_1, and Mono_1, as well as circulating Neu_1, were presented in the lung at homeostasis. b) Homeostatic Fib_1/2, AT2_1, and Mono_1 converted into infection-activated hyper-inflammatory Fib_3, AT2_2, and Mono_3 in the infected lung, respectively, and these 3 subsets secreted CXCL1 and/or CXCL2, promoting Neu recruitment. Concurrently, homeostatic anti-inflammatory Neu_1 differentiated into 2 distinct pro-inflammatory subsets Neu_2 and Neu_3 in the bloodstream. Neu_2 represented the classic granule protease-secreting Neu subset, while Neu_3 was an infection-activated hyper-inflammatory Neu subset highly secreting CXCL2. c) Recruited Neu_3 secreted multiple pro-inflammatory cytokines and chemokines including CXCL2, which interacted with Fib_3, AT2_2, Mono_3, and itself. Neu_3 functioned as a signal amplifier to drive massive Neu influx, ultimately causing acute lung injury. See Table S1 for protein markers of all these cell subsets.

Remarkably, Neu_3 functioned as an inflammatory amplifier—recruited Neu_3 secreted multiple cytokines (e.g. TNF-α, IL-1β, and CSF-3) and chemokines (e.g. CCL3, CCL4, CXCL2, and CXCL10) that targeted Fib, AT2, Mono, and Neu itself, creating a positive feedback loop that propagated inflammation (Figure 7). The presence of Neu_3-like programs in circulating Neu suggested that this phenotype was at least partially pre-configured before tissue entry, with the inflamed lung microenvironment further stabilizing the state. Similar amplifier-like Neu subsets were described in other pathological contexts [41, 45], suggesting a conserved transition trajectory under severe inflammatory stress.

A central mechanism driving pathology was CXCL–CXCR2 axes—Fib_3 and AT2_2 secreted CXCL1, and Mono_3 and Neu_3 produced CXCL2/3 (Figure 7). All these CXCL molecules would converge on CXCR2 expressed on Neu [33, 50]. Early CXCR2 blockade (12 h) likely impaired the Neu-dependent host-defense phase required for bacterial containment, whereas late blockade (36 h) interrupted a maladaptive amplification loop driven by hyper-inflammatory Neu. Our results showed that timed CXCR2 inhibition revealed a critical therapeutic window: blockade at 12 h accelerated mortality, whereas blockade at 36 h significantly attenuated lung injury and delayed death (Figure 9). This dichotomy underscored the dual role of Neu in host defense and immunopathology, and highlighted the importance of therapeutic timing.

Notably, emerging evidence from human infection datasets supported the clinical relevance of our observations. Recent scRNA-seq study on bacterial pneumonia patients identified S100A8/A9 and CXCL8 as the core mediators of inflammatory cytokine storm, primarily produced by specific macrophage and Neu subsets in severe cases [8]. This was aligned with our findings that Neu_3 and other hyper-inflammatory subsets drove excessive Neu recruitment via CXCL chemokines. In COVID-19 patients, multi-omic profiling revealed widespread innate immune dysregulation, particularly including the emergence of dysfunctional Mono and activated Neu in severe cases [61], paralleling the infection-activated phenotypes observed in this study. Single-nucleus analysis of COVID-19 patient lungs similarly demonstrated Fib activation [62], conceptually mirroring Fib_3 subset identified in this work. While the specific molecular mediators differed from each other—COVID-19 was characterized by interferon signatures, while bacterial pneumonia by CXCL chemokines—both conditions underscored that multi-cellular dysregulation drove severe pulmonary immunopathology.

In conclusion, this study presented a cellular and molecular immunological atlas of the infected lung, delineating the heterogeneity, transition trajectories, and intercellular communication networks among structural and immune cells. The identification of infection-activated hyper-inflammatory cell subsets and their convergence on CXCL–CXCR2 signaling provided a conceptual framework for understanding immune dysregulation in severe bacterial pneumonia. Data presented here would provide a deeper understanding of cellular and molecular mechanisms underlying immune dysregulation in lethal bacterial pneumonia, suggesting broader therapeutic prospects for developing targeted pharmacological interventions.

This study had several limitations. First, although our atlas and timed CXCR2 inhibition experiments supported the pathological relevance of Neu_3-enriched inflammatory program, definitive Neu_3-specific causality would require subset-selective ablation, adoptive transfer, or ex vivo co-culture studies. Second, the single high-dose hvKp model might not fully capture the heterogeneity of human pneumonia, although our cross-pathogen analysis partially supported the broader conservation of identified hyper-inflammatory cell states. Third, pseudotime trajectories and Visium-based spatial mapping provided inferential rather than definitive evidence of cell-state transitions and single-cell spatial relationships, despite validation by multiplex immunofluorescence. Future studies using non-lethal infection models, higher-resolution spatial approaches, and targeted perturbation experiments would help determine whether the Neu_3 amplifier state was specifically associated with lethal outcomes and guide the development of therapeutic strategies that limited immunopathology while preserving host defense.

## Supplementary Materials

**Figure S1.**
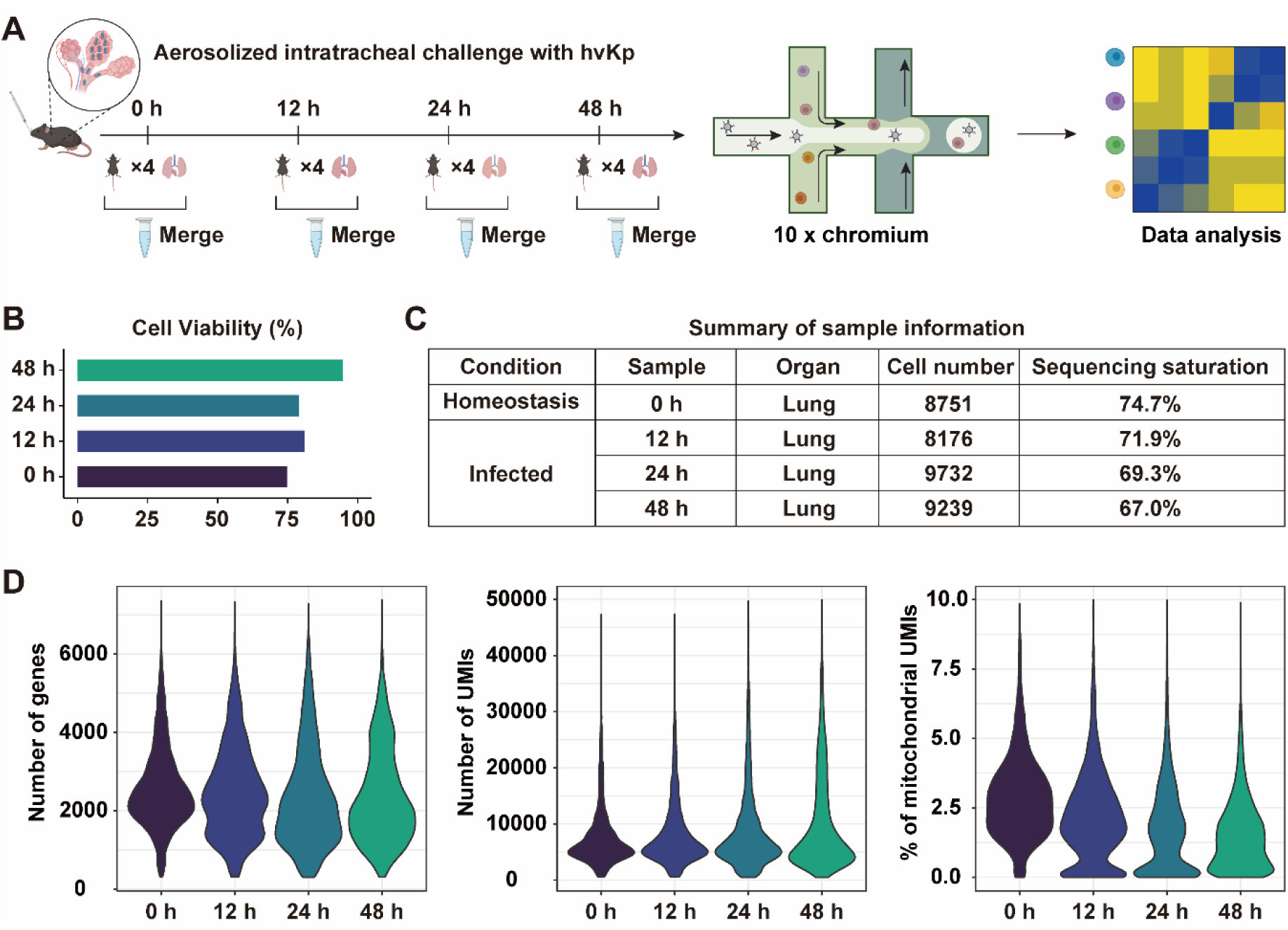
Sample preparation and quality control of scRNA-seq analysis. (A) Experimental design of scRNA-seq. At each time point, lung or blood single-cell suspensions are prepared and pooled from 4 mice for further scRNA-seq. (B) Cell viability determines prior to loading of cells into 10× Chromium Controller. (C) Summary of sample information. (D) Violin plots showing number of genes, number of UMIs, and mitochondria count percentage of all quality control-passed cells.

**Figure S2.**
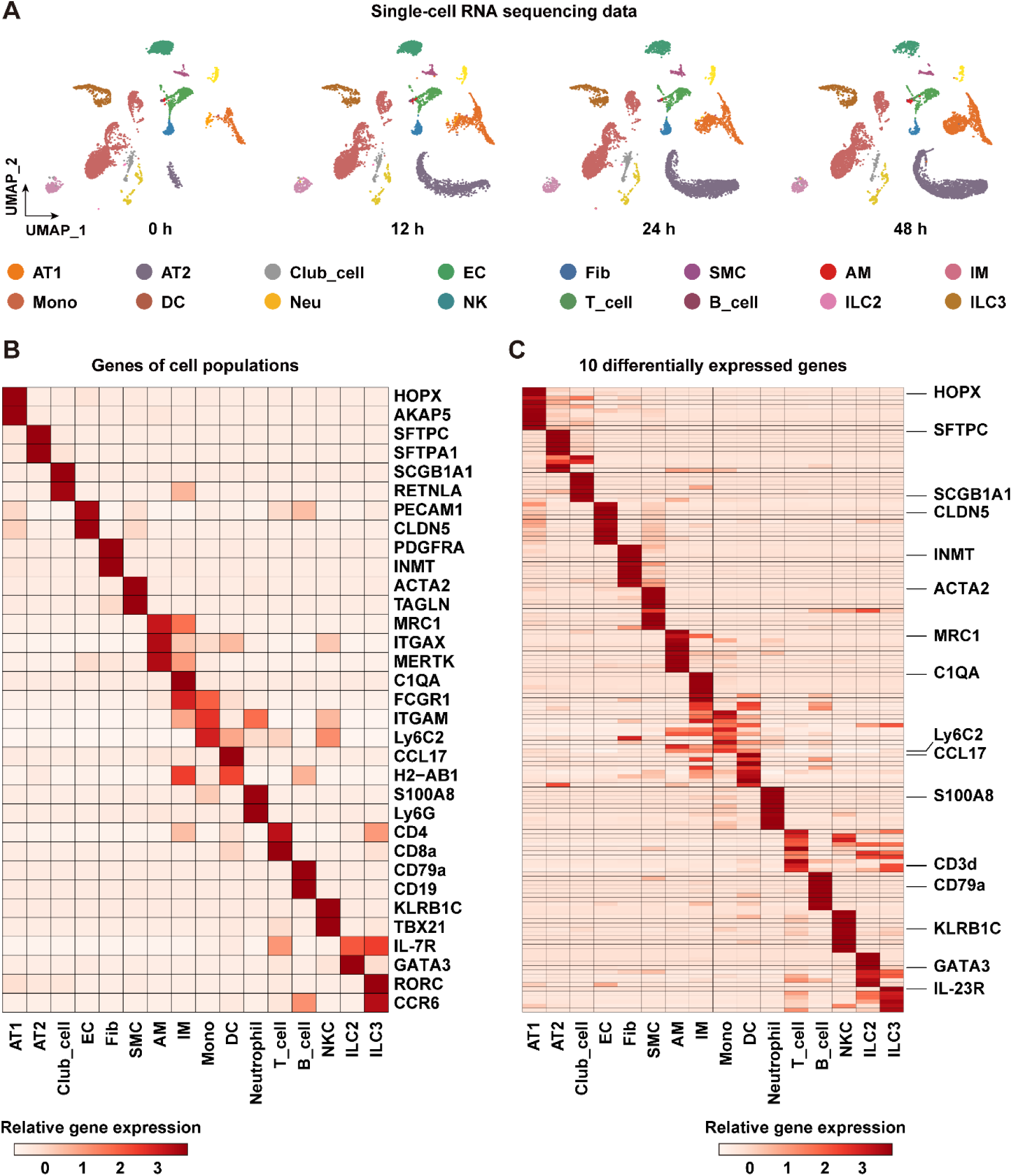
scRNA-seq analysis of cell distribution and gene expression profiles in the infected lung. (A) UMAP plots showing cell distribution over time. (B) Heatmap showing expression levels of major signature genes (*y*-axis) in different cell types (*x*-axis). (C) Heatmap showing expression levels of the top 10 differentially expressed genes (*y*-axis) in different cell types (*x*-axis).

**Figure S3.**
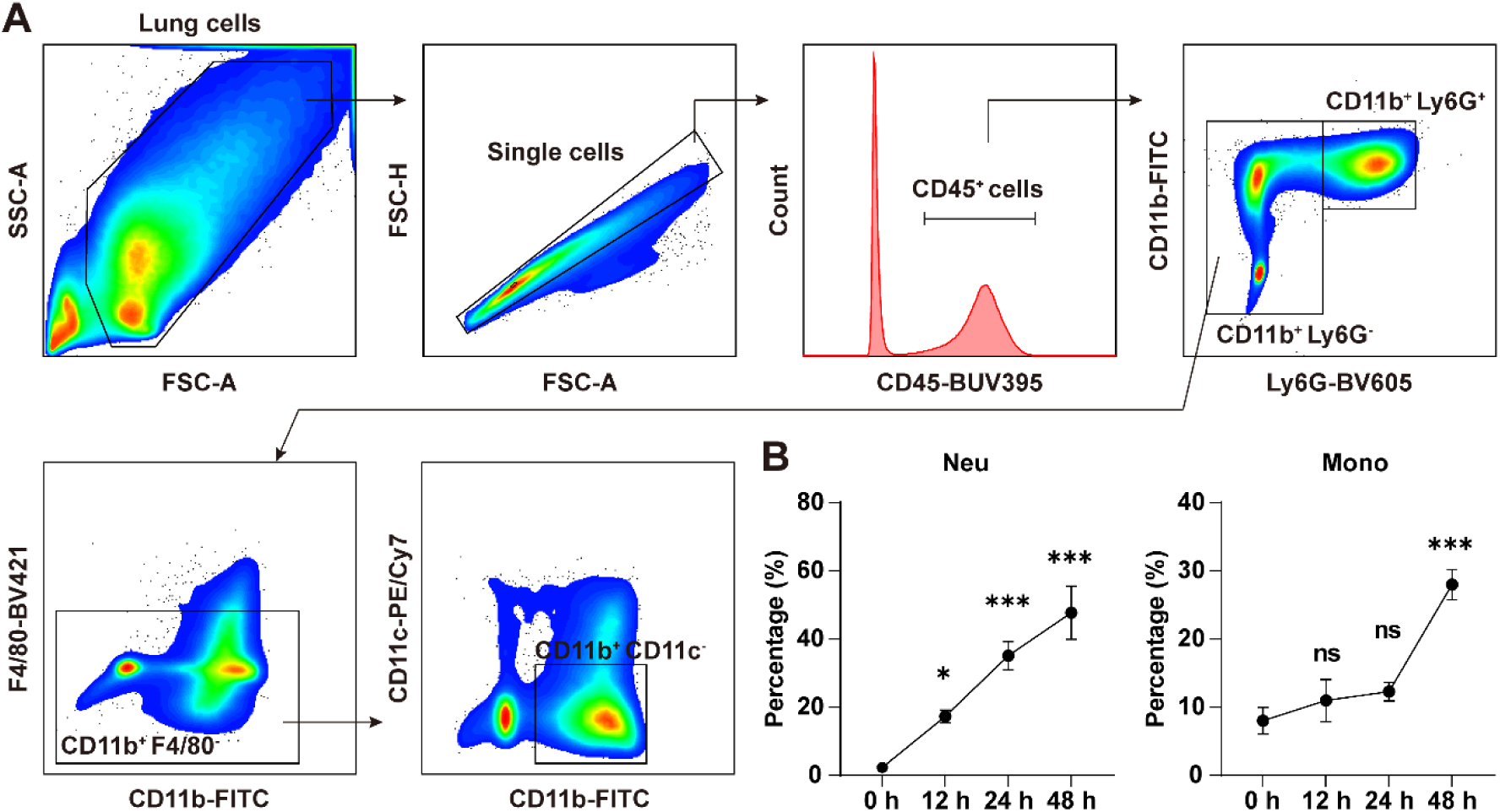
Flow cytometry analysis of Mono and Neu in the infected lung. (A) Gating strategy for Mono (CD45^+^ CD11b^+^ Ly6G^-^ F4/80^-^ CD11c^-^) and Neu (CD45^+^ CD11b^+^ Ly6G^+^). (B) Count of Mono and Neu over time. n=3 biologically independent mice. Results are expressed as mean ± SD. Significance is analyzed using one-way ANOVA with Bonferroni correction. ns, not significant, * *P*<0.05, ** *P*<0.01, *** *P*<0.001.

**Figure S4.**
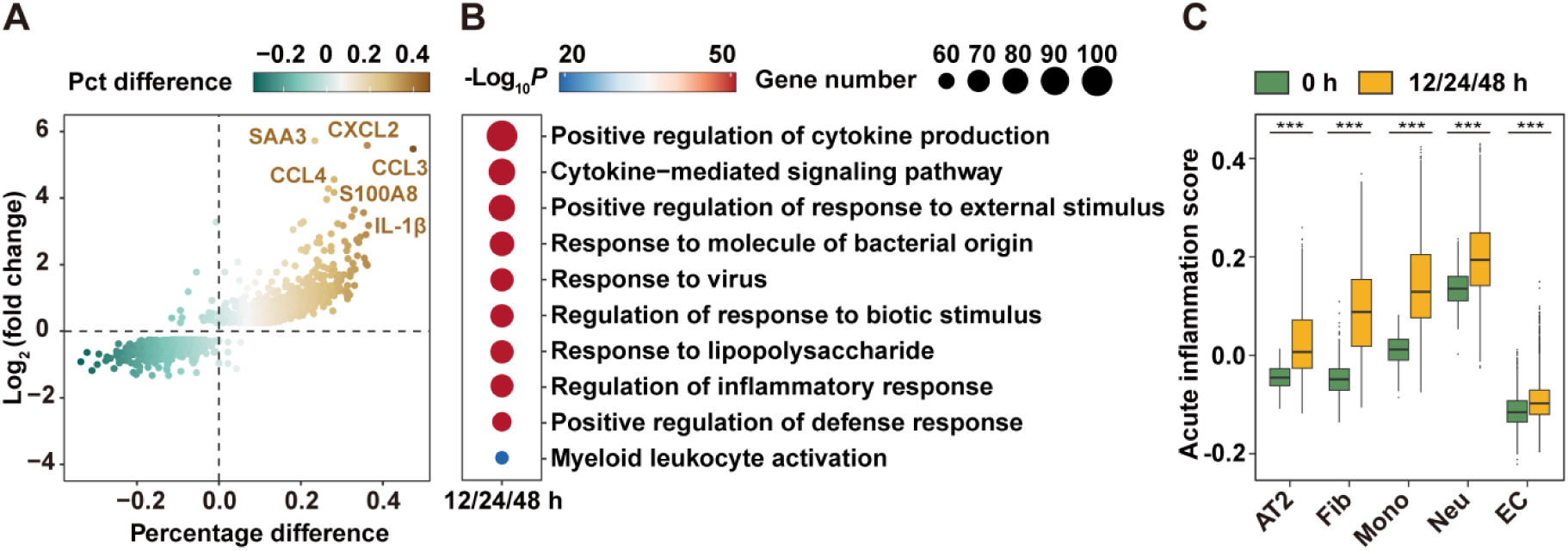
scRNA-seq analysis of gene differential expression in the infected lung. (A) Differentially expressed genes at 12/24/48 h relative to 0 h. The *y*-axis showing the fold change in differential regulation, and the *x*-axis indicates the percentage difference between samples. (B) Dot plot showing the top 10 GO pathways enriched from the up-regulated genes at 12/24/48 h relative to 0 h. (C) Statistics of acute inflammation gene expression in various cell types at 12/24/48 h relative to 0 h. Significance is analyzed using one-way ANOVA with Bonferroni correction. ns, not significant, * *P*<0.05, ** *P*<0.01, *** *P*<0.001.

**Figure S5.**
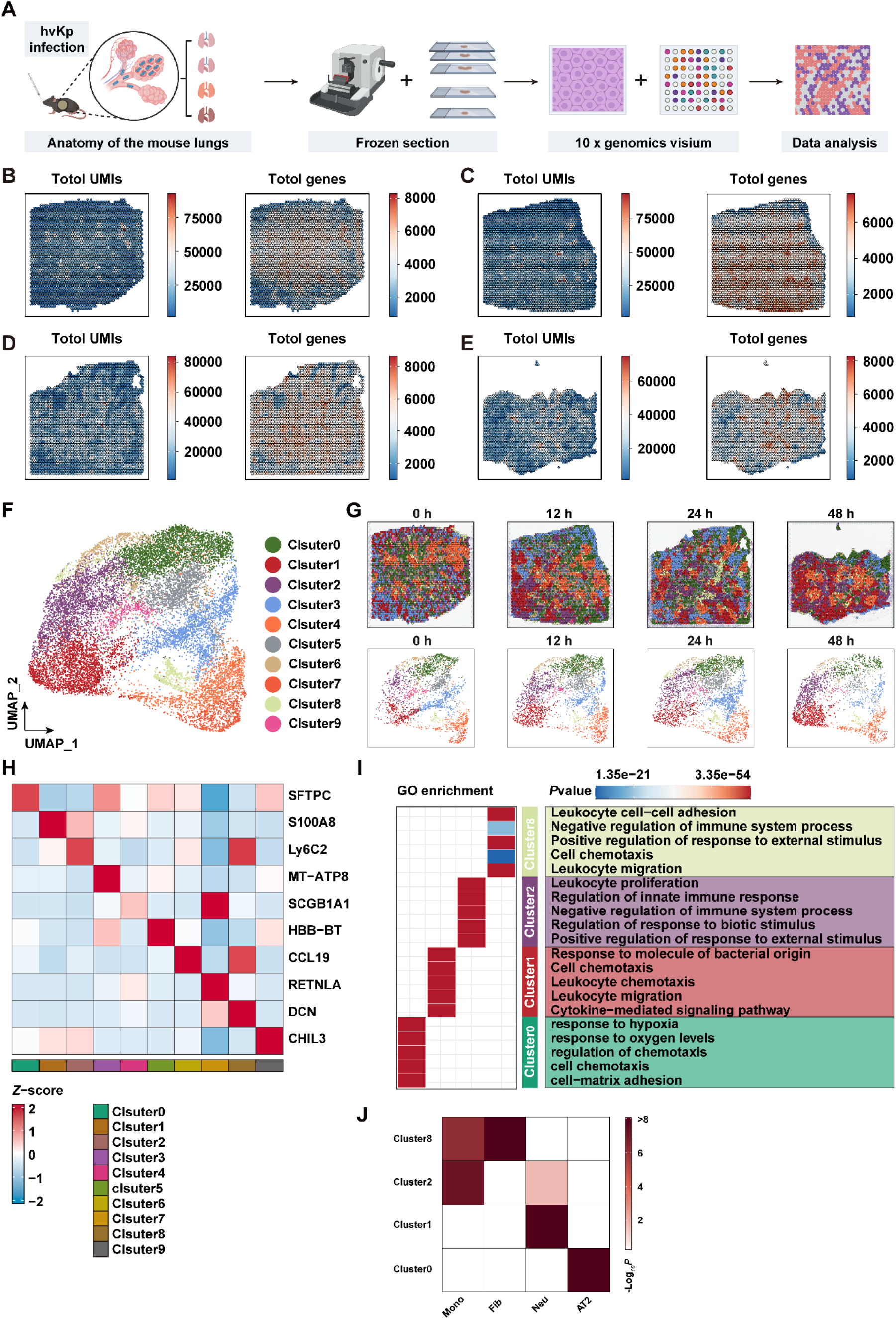
STomics analysis of cell classification and gene expression in the infected lung. (A) Workflow for STomics. At each time point, one section of frozen mouse lung tissue is subjected to STomics. (B–E) Visualization of distribution of total detected UMIs and genes per spatial transcriptomics spot over time. (B) to (E) correspond to the 4 time points 0 h, 12 h, 24 h, and 48 h, respectively. (F) UMAP plots of 10 cell clusters. (G) Spatial distribution of the 10 cell clusters in the lungs over time. The integrated data are first normalized and subjected to graph-based clustering, and then mapping on spatial slices across the lung (up) and the UMAP plot of 10 cell clusters (down). (H) Heatmap showing expression levels of major signature genes (*y*-axis) in different cell clusters (*x*-axis). (I) Heatmap showing GO pathways enriched from up-regulated genes for cluster0, cluster1, cluster2, and cluster8. (J) Heatmap showing -log10(adjusted *P*-values) from hypergeometric tests that measure enrichment of scRNA-seq signature genes in STomics clusters. Stronger enrichment (darker red) indicates greater transcriptional congruence (adjusted *P* < 0.05, Benjamini-Hochberg).

**Figure S6.**
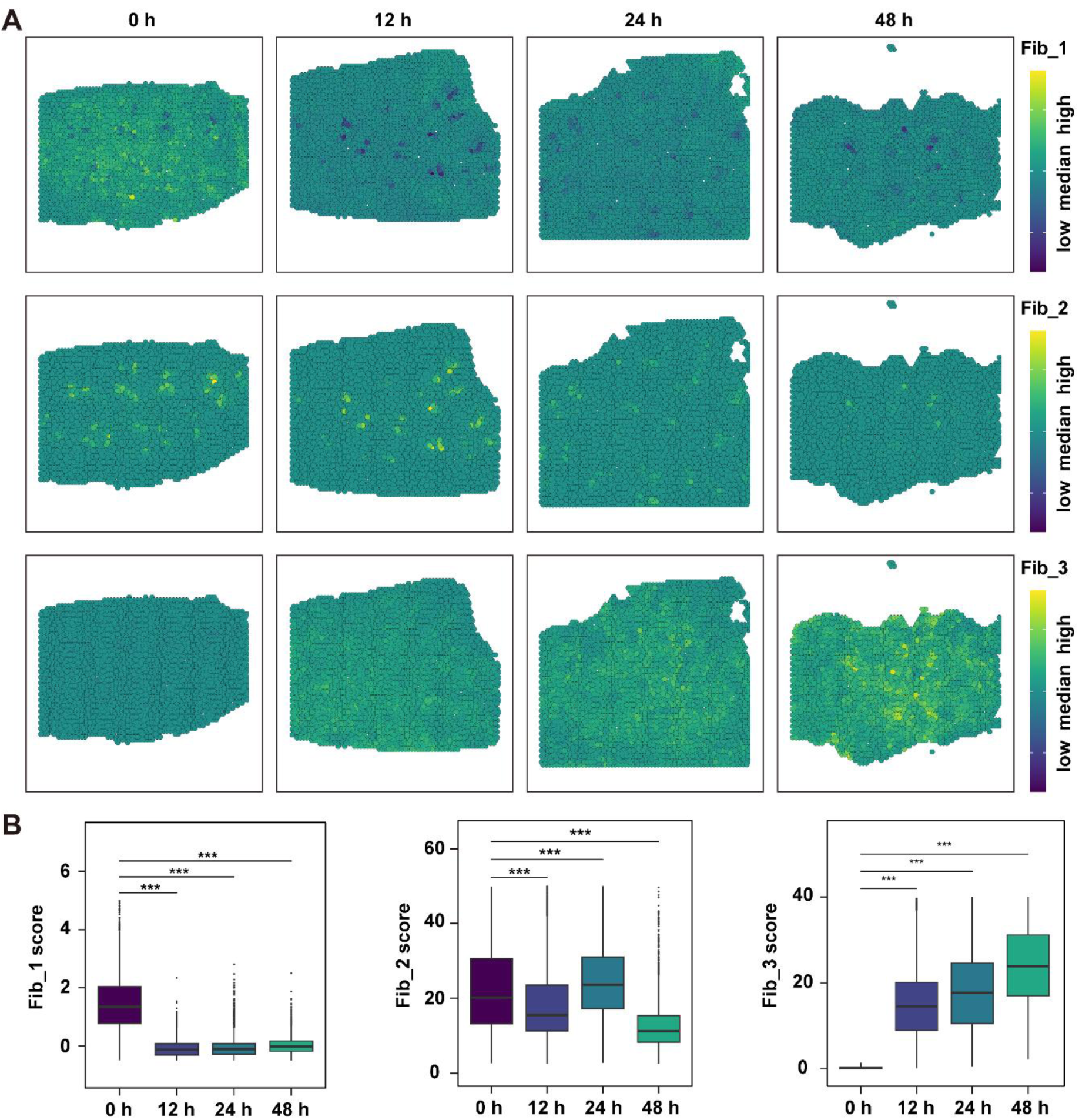
STomics analysis of expression patterns of the top 100 differentially regulated genes in Fib_1 to Fib_3. (A) Spatial feature plots visualizing spatial distribution of the top 100 up-regulated genes (ranked by Log₂FC, FDR < 0.05, identified by scRNA-seq) identified in Fib_1 to Fib_3. (B) Boxplots showing quantitative measures from (A). Significance is analyzed using one-way ANOVA with Bonferroni correction. ns, not significant, * *P*<0.05, ** *P*<0.01, *** *P*<0.001.

**Figure S7.**
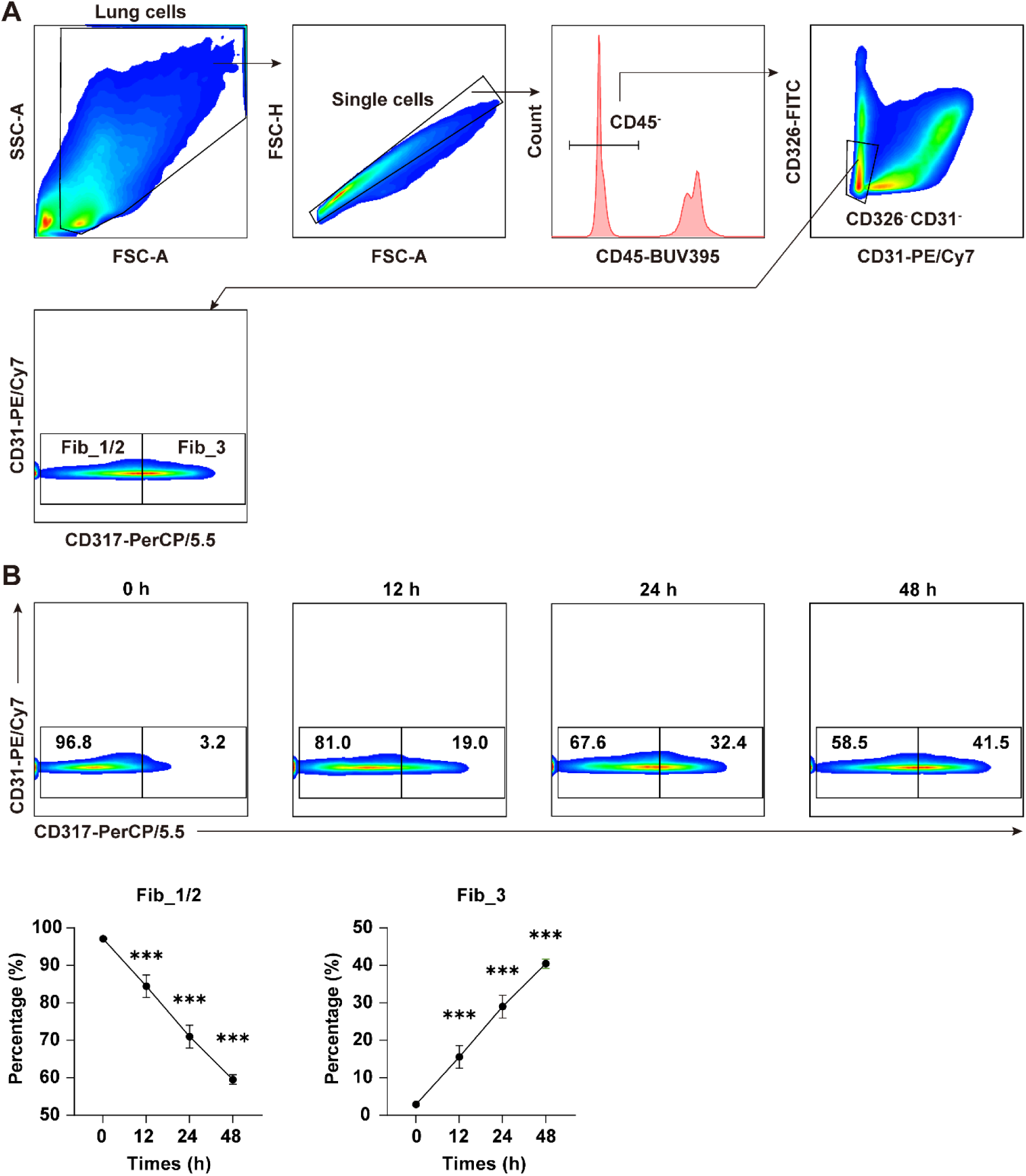
Flow cytometry analysis of Fib_1/2 and Fib_3 in the infected lung. (A) Gating strategy for Fib_1/2 (CD45^-^ CD31^-^ CD326^-^ BST2^low^) and Fib_3 (CD45^-^ CD31^-^ CD326^-^ BST2^high^). scRNA-seq showing the significant up-regulation of BST2 in Fib_3 compared to Fib_1/2, and thus BST2[1] is used as a marker to distinguish Fib_3 from Fib_1/2 in flow cytometry. (B) Count of Fib_1/2 and Fib_3 over time. n=3 biologically independent mice. Results are expressed as mean ± SD. Significance is analyzed using one-way ANOVA with Bonferroni correction. ns, not significant, * *P*<0.05, ** *P*<0.01, *** *P*<0.001.

**Figure S8.**
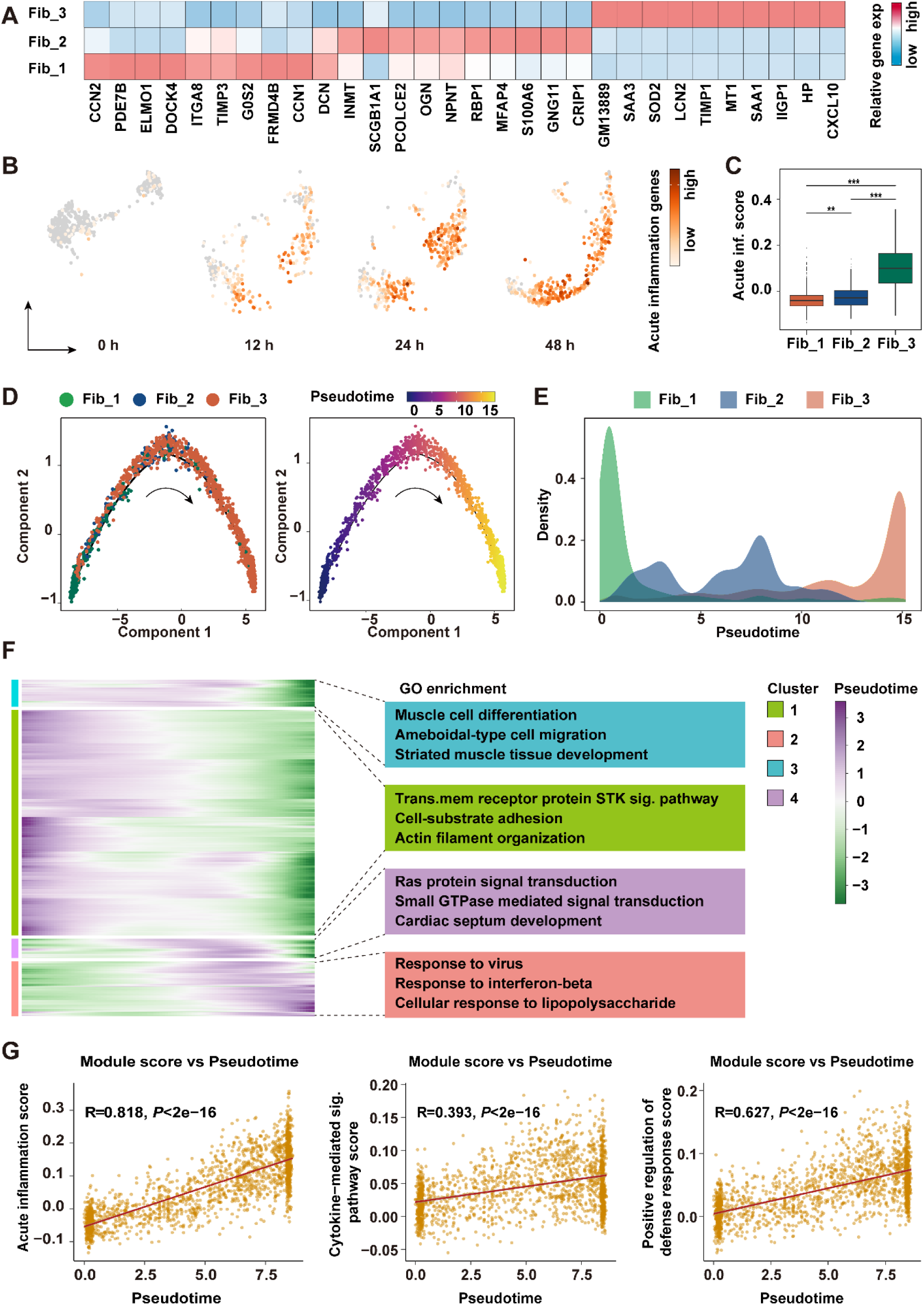
scRNA-seq analysis of gene expression profiles of Fib_1 to Fib_3. (A) Heatmap showing the 10 most significantly up-regulated genes in each of Fib_1 to Fib_3. (B) UMAP plots showing expression patterns of acute inflammation gene set in Fib_1 to Fib_3. (C) Boxplots showing statistical scores of acute inflammation gene set GO:0002526 expression in Fib_1 to Fib_3. Significance is analyzed using one-way ANOVA with Bonferroni correction. ns, not significant, * *P*<0.05, ** *P*<0.01, *** *P*<0.001. (D)Trajectory analysis of Fib_1 to Fib_3 by pseudotime ordering and cell type coloring. (E) Density analysis of Fib_1 to Fib_3 by pseudotime ordering and cell type coloring. (F) Heatmap illustrating distribution of gene expression across pseudotime alongside the results of GO enrichment analysis. Shown are the top 3 most significant (*P* < 0.05) pathways associated with the pattern. (G) Scatter plots depicting pseudotemporal trajectory of gene set scores for inflammatory response pathways (GO:0002526, GO:0019221, GO:0031349) [2], calculated using Seurat’s AddModuleScore algorithm. A linear model is fitted to illustrate the overall trend. A positive correlation trend is defined as *R* > 0.3 & *P* < 0.05, a negative correlation as *R* < -0.3 & *P* < 0.05, and the other cases indicate no significant correlation.

**Figure S9.**
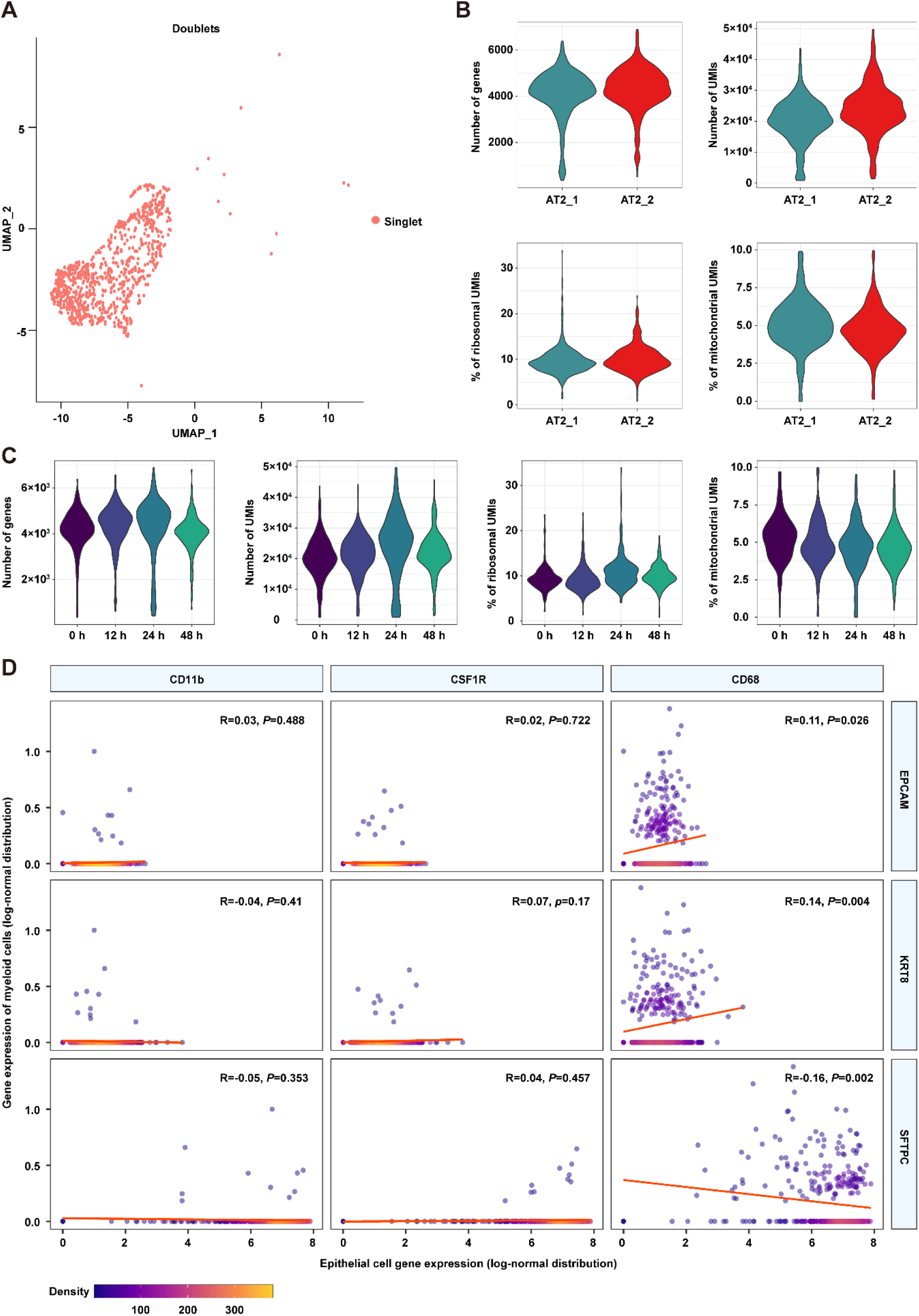
Quality control of AT2 subset in the infected lung. (A) UMAP plot visualizing doublet detection results. (B) Violin plots showing number of genes, number of UMIs, ribosomal count percentage and mitochondria count percentage of AT2_1 and AT2_2. (C) Violin plots showing number of genes, number of UMIs, ribosomal count percentage and mitochondria count percentage of AT2 cells over time. (D) Scatter plots illustrating co-expression patterns of marker genes for myeloid cells (*CD11b*, *Csf1r*, *Cd68*) and epithelial cells (*Epcam*, *Krt8*, *Sftpc*) within AT2 cells. Each point represented a single cell type, with color gradient indicating co-expression intensity. *x*-axis denotes expression levels of epithelial marker genes, while *y*-axis represented myeloid marker gene expression. Red lines illustrate co-expression trends. A positive correlation trend is defined as *R* > 0.3 & *P* < 0.05, a negative correlation as *R* < -0.3 & *P* < 0.05, and the other cases indicate no significant correlation.

**Figure S10.**
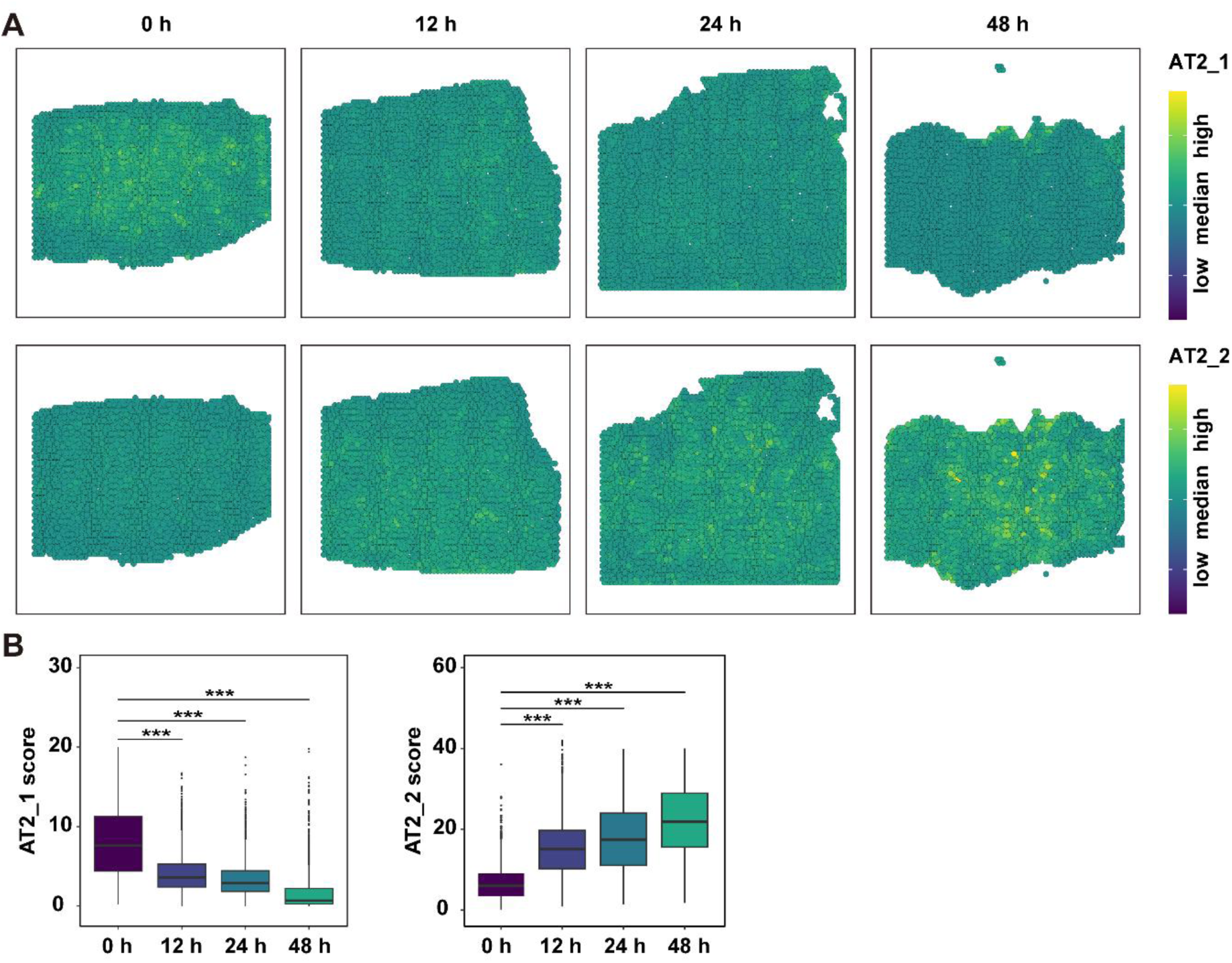
STomics analysis of expression patterns of the top 100 differentially regulated genes in AT2_1 and AT2_2. (A) Spatial feature plots visualizing spatial distribution of the top 100 up-regulated genes (ranked by Log₂FC, FDR < 0.05, identified by scRNA-seq) identified in AT2_1 and AT2_2. (B) Boxplots showing quantitative measures from (A). Significance is analyzed using one-way ANOVA with Bonferroni correction. ns, not significant, * *P*<0.05, ** *P*<0.01, *** *P*<0.001.

**Figure S11.**
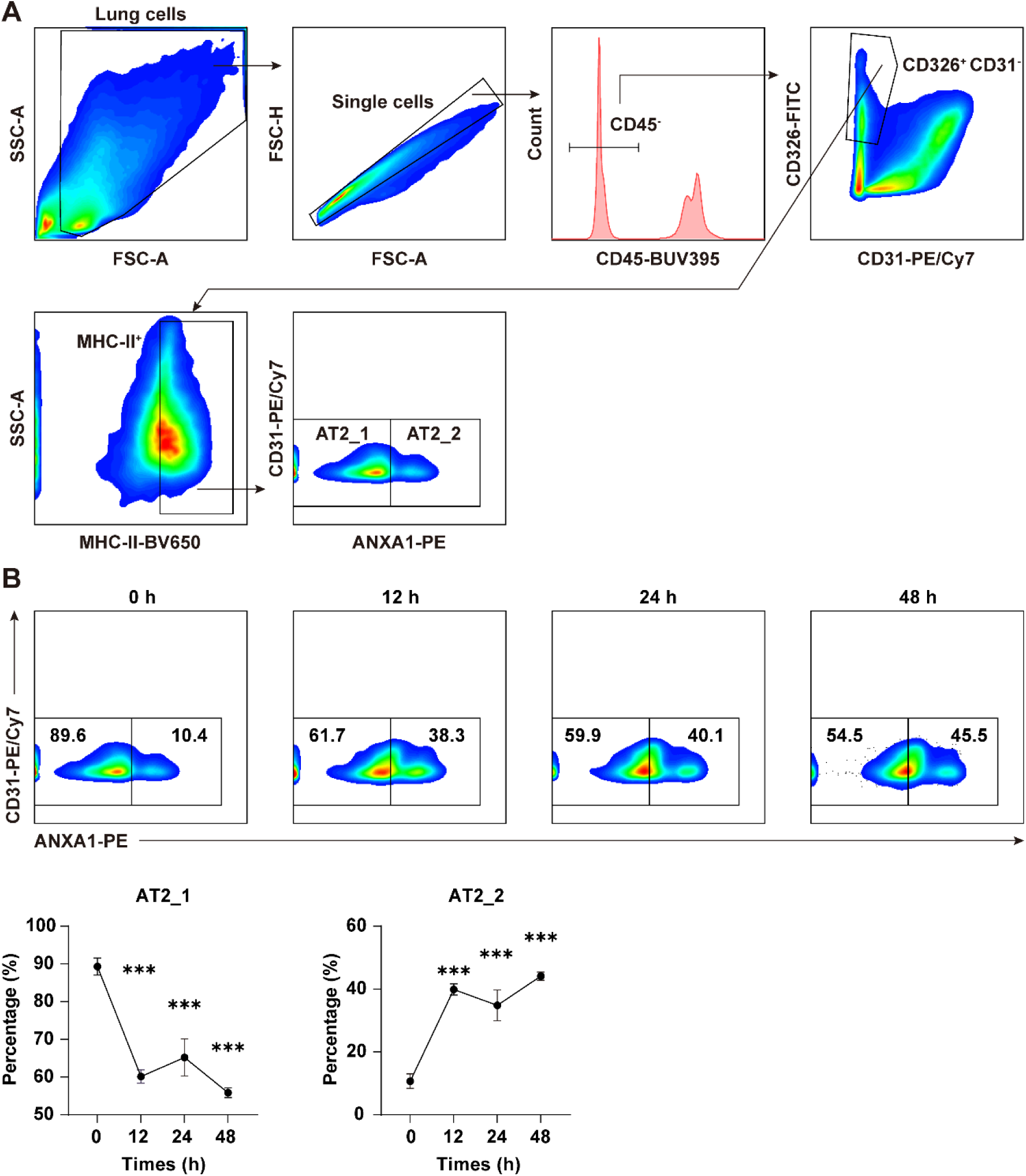
Flow cytometry analysis of AT2_1 and AT2_2 in the infected lung. (A) Gating strategy for AT2_1 (CD45^-^ CD31^-^ CD326^+^ MHC-II^+^ ANXA1^-^) and AT2_2 (CD45^-^ CD31^-^ CD326^+^ MHC-II^+^ ANXA1^+^). scRNA-seq showing the significant up-regulation of ANXA1 in AT2_2 compared to AT2_1, and thus ANXA1 is used as a marker to distinguish AT2_2 from AT2_1 in flow cytometry. (B) Count of AT2_1 and AT2_2 over time. n=3 biologically independent mice. Results are expressed as mean ± SD. Significance is analyzed using one-way ANOVA with Bonferroni correction. ns, not significant, * *P*<0.05, ** *P*<0.01, *** *P*<0.001.

**Figure S12.**
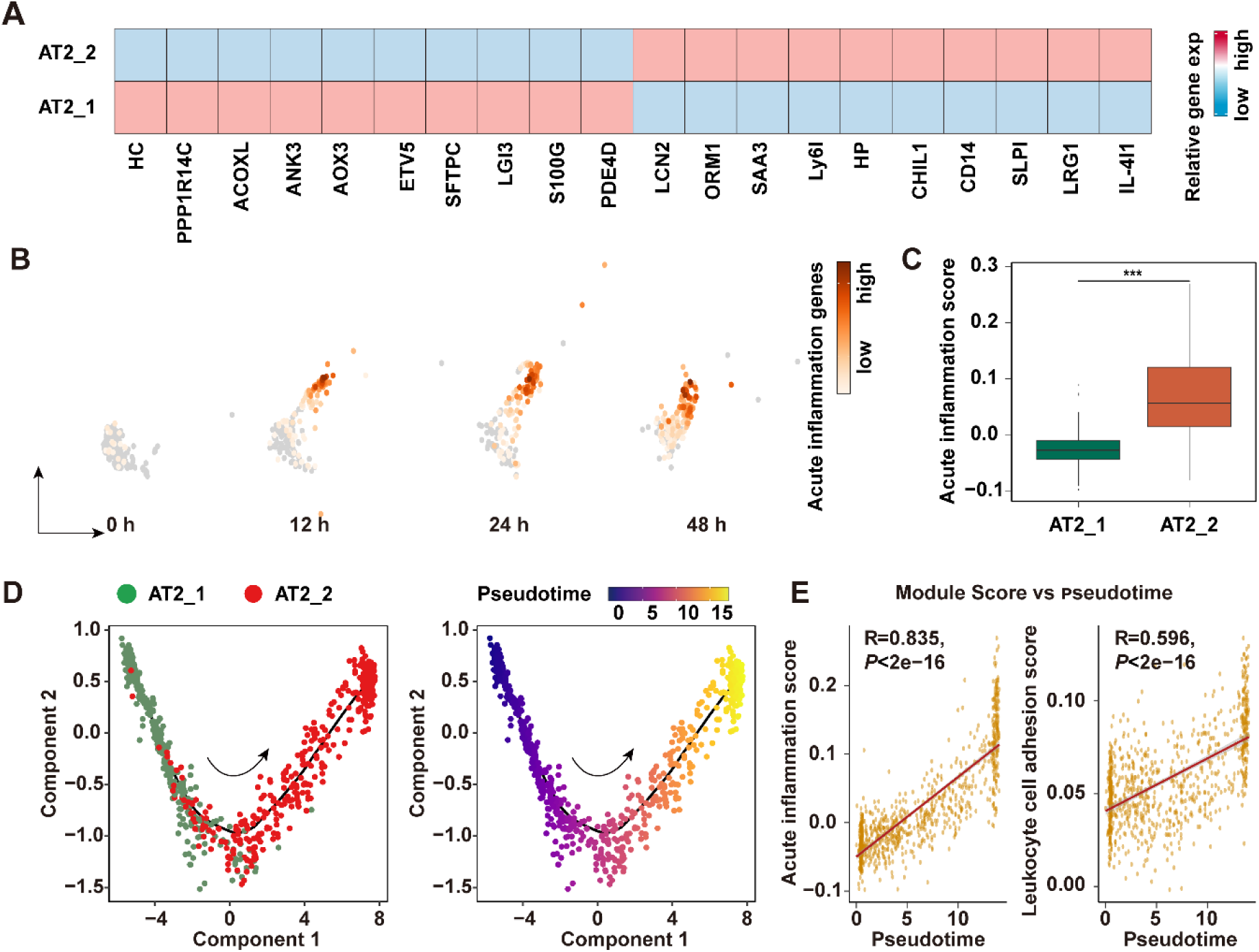
scRNA-seq analysis of gene expression profiles of AT2_1 and AT2_2. (A) Heatmap showing the 10 most significantly up-regulated genes in each of AT2_1 and AT2_2. (B) UMAP plots showing expression patterns of acute inflammation gene set in AT2_1 and AT2_2. (C) Boxplots showing statistical scores of acute inflammation gene expression in AT2_1 to AT2_2. Significance is analyzed using one-way ANOVA with Bonferroni correction. ns, not significant, * *P*<0.05, ** *P*<0.01, *** *P*<0.001. (D) Trajectory analysis of AT2_1 and AT2_2 by pseudotime ordering (right) and cell type coloring (left). (E) Scatter plots depicting pseudotemporal trajectory of gene set scores for inflammatory response pathways (GO:0002526, GO:0007159) [2], calculated using Seurat’s AddModuleScore algorithm. A linear model is fitted to illustrate the overall trend. A positive correlation trend is defined as *R* > 0.3 & *P* < 0.05, a negative correlation as *R* < -0.3 & *P* < 0.05, and the other cases indicate no significant correlation.

**Figure S13.**
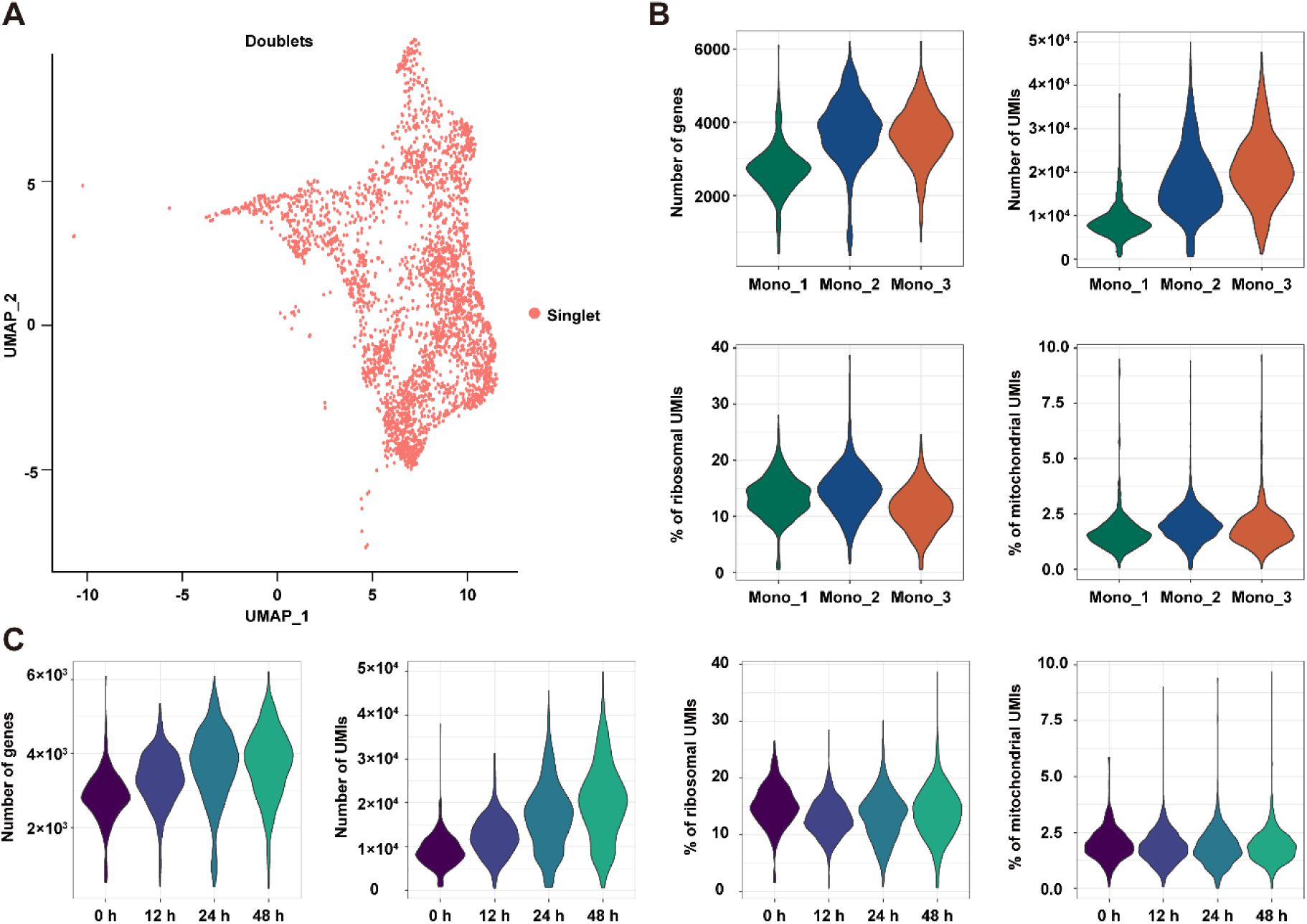
Quality control of Mono subset in the infected lung. (A) UMAP plot visualizing doublet detection results. (B) Violin plots showing number of genes, number of UMIs, ribosomal count percentage and mitochondria count percentage of Mono_1 and Mono_3. (C) Violin plots showing number of genes, number of UMIs, ribosomal count percentage and mitochondria count percentage of Mono cells over time.

**Figure S14.**
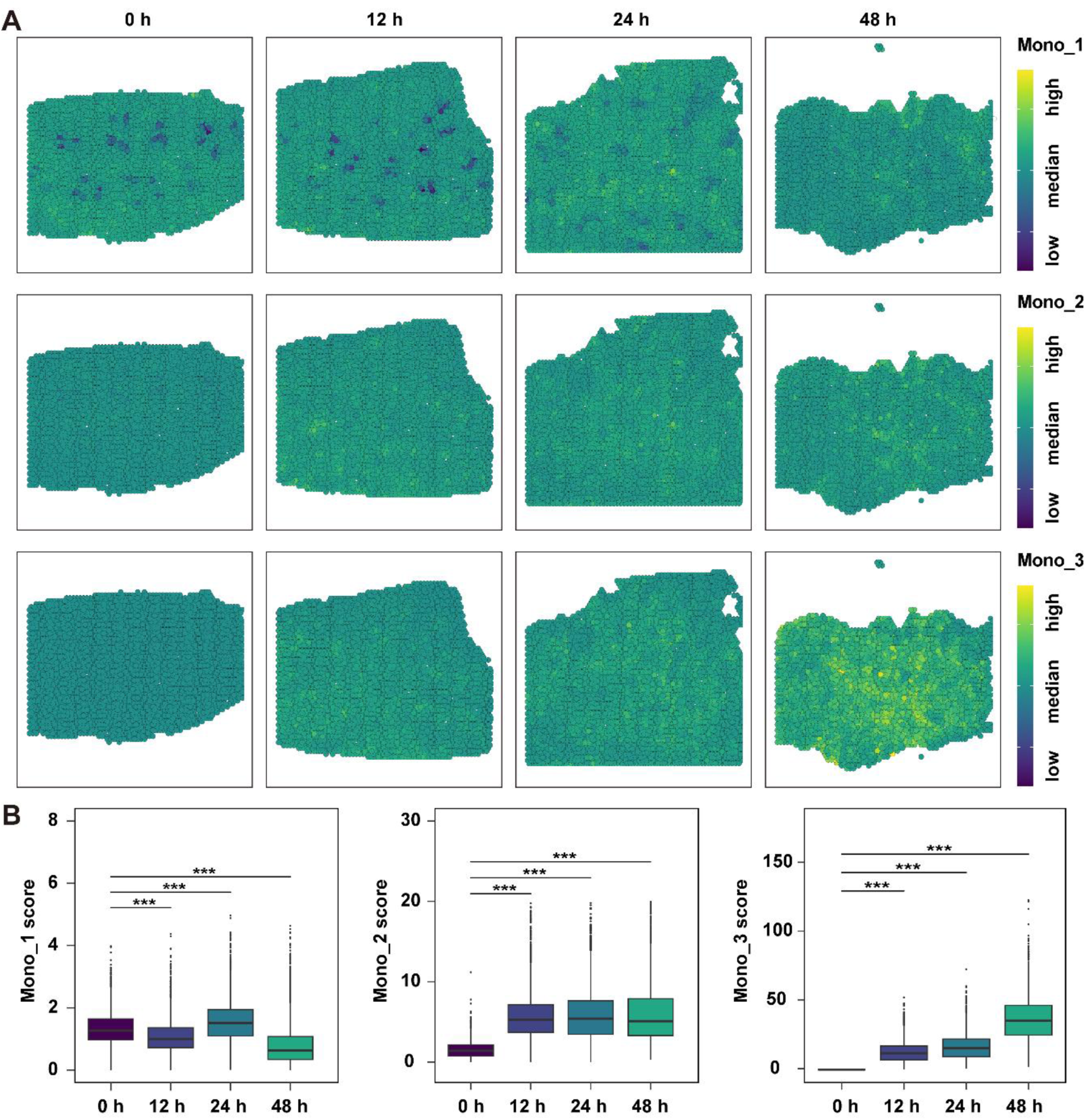
STomics analysis of expression patterns of the top 100 differentially regulated genes in Mono_1 to Mono_3. (A) Spatial feature plots visualizing spatial distribution of the top 100 up-regulated genes (ranked by Log₂FC, FDR < 0.05, identified by scRNA-seq) identified in Mono_1 through Mono_3. (B) Boxplots showing quantitative measures from (A). Significance is analyzed using one-way ANOVA with Bonferroni correction. ns, not significant, * *P*<0.05, ** *P*<0.01, *** *P*<0.001.

**Figure S15.**
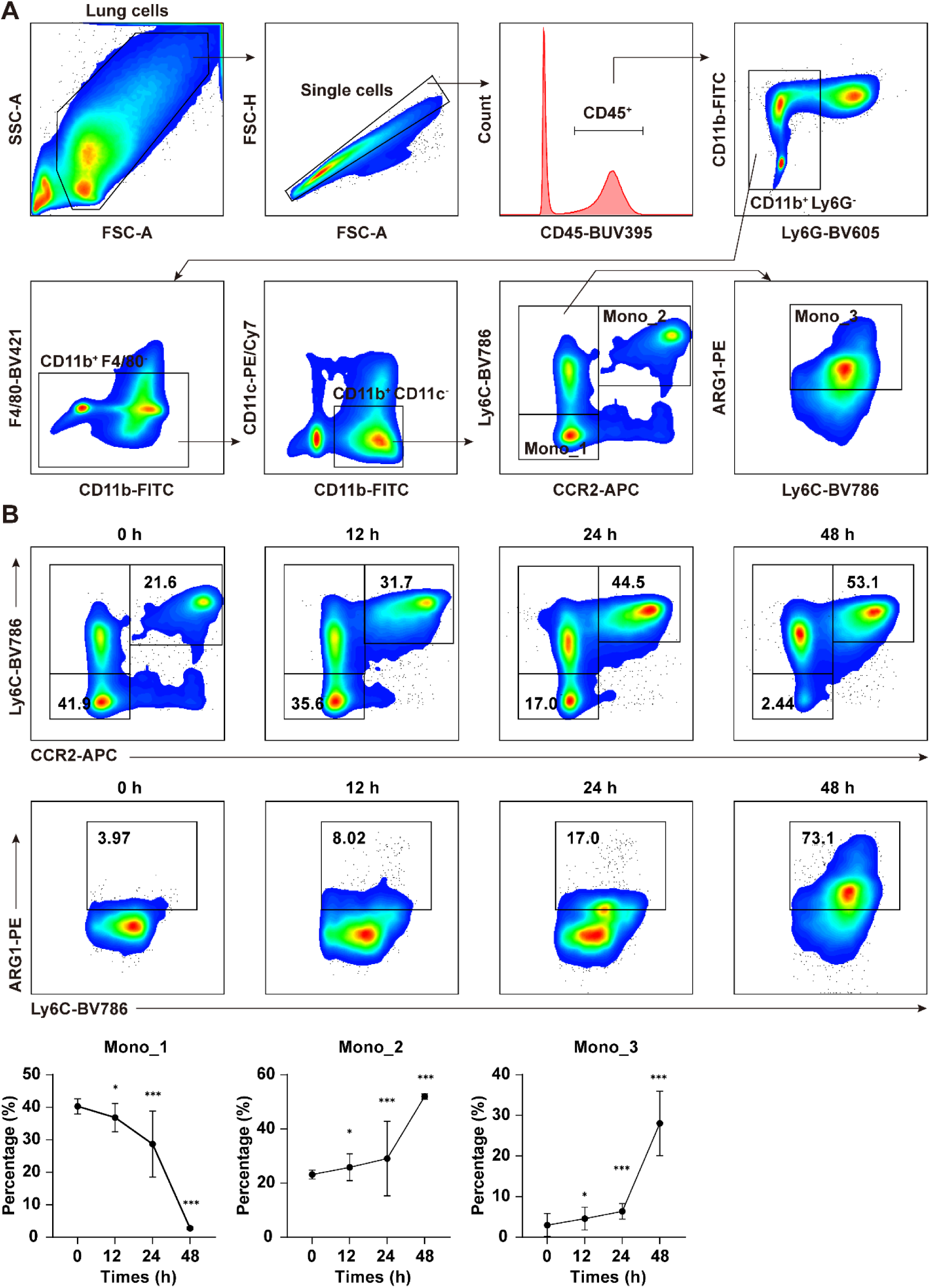
Flow cytometry analysis of Mono_1 to Mono_3 in the infected lung. (A) Gating strategy for Mono_1 (CD45^+^ CD11b^+^ Ly6G^-^ F4/80^-^ CD11c^-^ Ly6C2^-^ CCR2^-^), Mono_2 (CD45^+^ CD11b^+^ Ly6G^-^ F4/80^-^ CD11c^-^ Ly6C2^+^ CCR2^+^), and Mono_3 (CD45^+^ CD11b^+^ Ly6G^-^ F4/80^-^ CD11c^-^ Ly6C2^+^ CCR2^-^ ARG1^+^). scRNA-seq showing the significant up-regulation of ARG1 in Mono_3 compared to Mono_1/2, and thus ARG1 is used as a marker to distinguish Mono_3 from Mono_1/2 in flow cytometry. (B) Count of Mono_1 to Mono_3 over time. n=3 biologically independent mice. Results are expressed as mean ± SD. Significance is analyzed using one-way ANOVA with Bonferroni correction. ns, not significant, * *P*<0.05, ** *P*<0.01, *** *P*<0.001.

**Figure S16.**
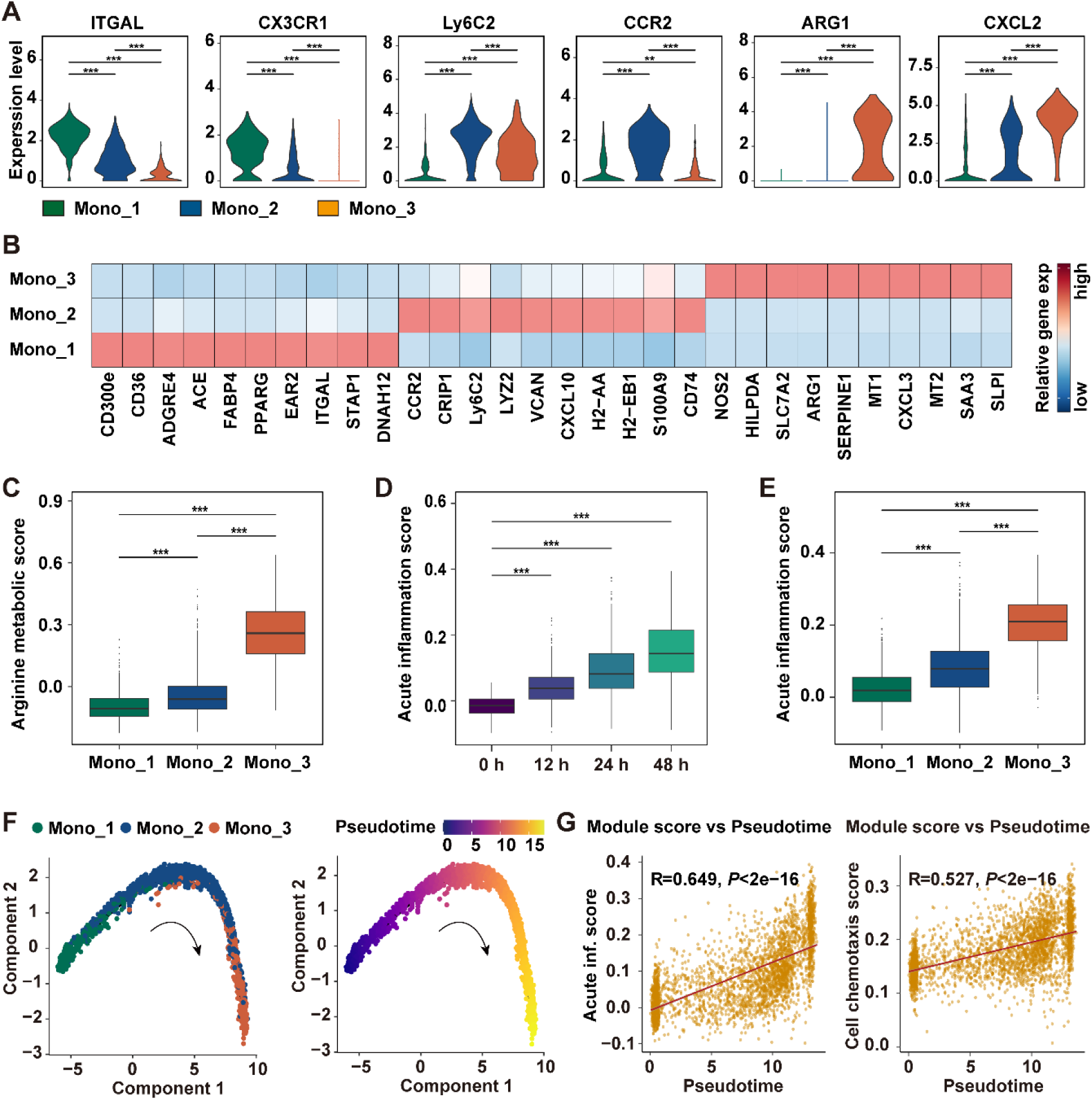
scRNA-seq analysis of gene expression profiles of Mono_1 to Mono_3. (A) Violin plots of expression levels of major signature genes (see also Fig. 4A) in Mono_1 to Mono_3. (B) Heatmap showing the 10 most significantly up-regulated genes in each of Mono_1 to Mono_3. (C) Boxplots showing statistical scores of arginine metabolic process gene set GO:0006525 expression in Mono_1 to Mono_3. Significance is analyzed using one-way ANOVA with Bonferroni correction. ns, not significant, * *P*<0.05, ** *P*<0.01, *** *P*<0.001. (D)-(E) Boxplots showing statistical scores of acute inflammation gene set GO:0002526 expression in Mono cells over time (or among Mono_1 to Mono_3 subset). Significance is analyzed using one-way ANOVA with Bonferroni correction. ns, not significant, * *P*<0.05, ** *P*<0.01, *** *P*<0.001. (F) Trajectory analysis of Mono_1 to Mono_3 by pseudotime ordering (right) and cell type coloring (left). (G) Scatter plots depicting the pseudotemporal trajectory of gene set scores for inflammatory response pathways (GO:0002526 and GO:0097529) [2], calculated using Seurat’s AddModuleScore algorithm. A linear model is fitted to illustrate the overall trend. A positive correlation trend is defined as *R* > 0.3 & *P* < 0.05, a negative correlation as *R* < -0.3 & *P* < 0.05, and the other cases indicate no significant correlation.

**Figure S17.**
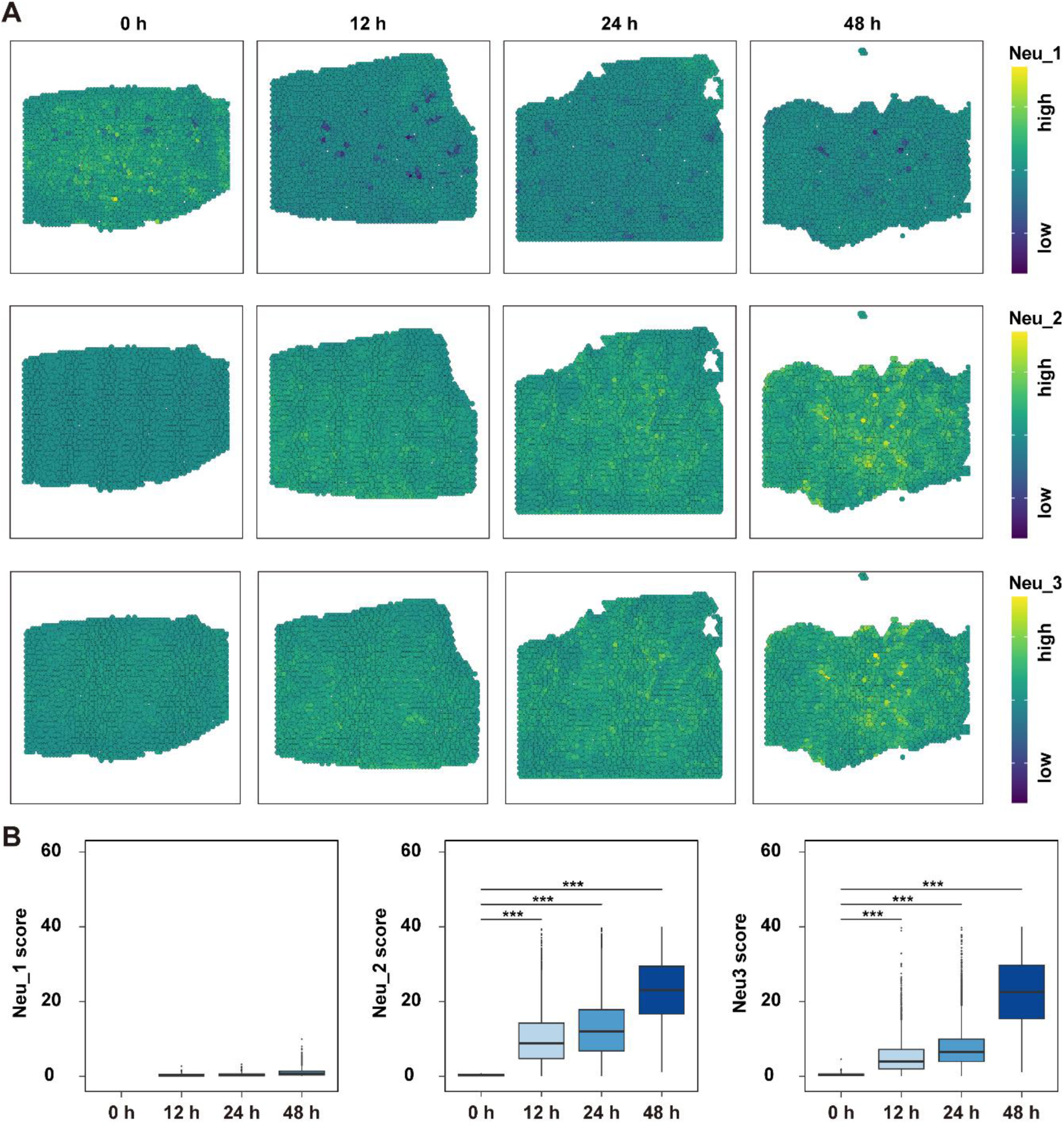
STomics analysis of expression patterns of the top 100 differentially regulated genes in Neu_1 to Neu_3. (A) Spatial feature plots visualizing spatial distribution of the top 100 up-regulated genes (ranked by Log₂FC, FDR < 0.05, identified by scRNA-seq) identified in Neu_1 to Neu_3. (B) Boxplots showing quantitative measures from (A). Significance is analyzed using one-way ANOVA with Bonferroni correction. ns, not significant, * *P*<0.05, ** *P*<0.01, *** *P*<0.001.

**Figure S18.**
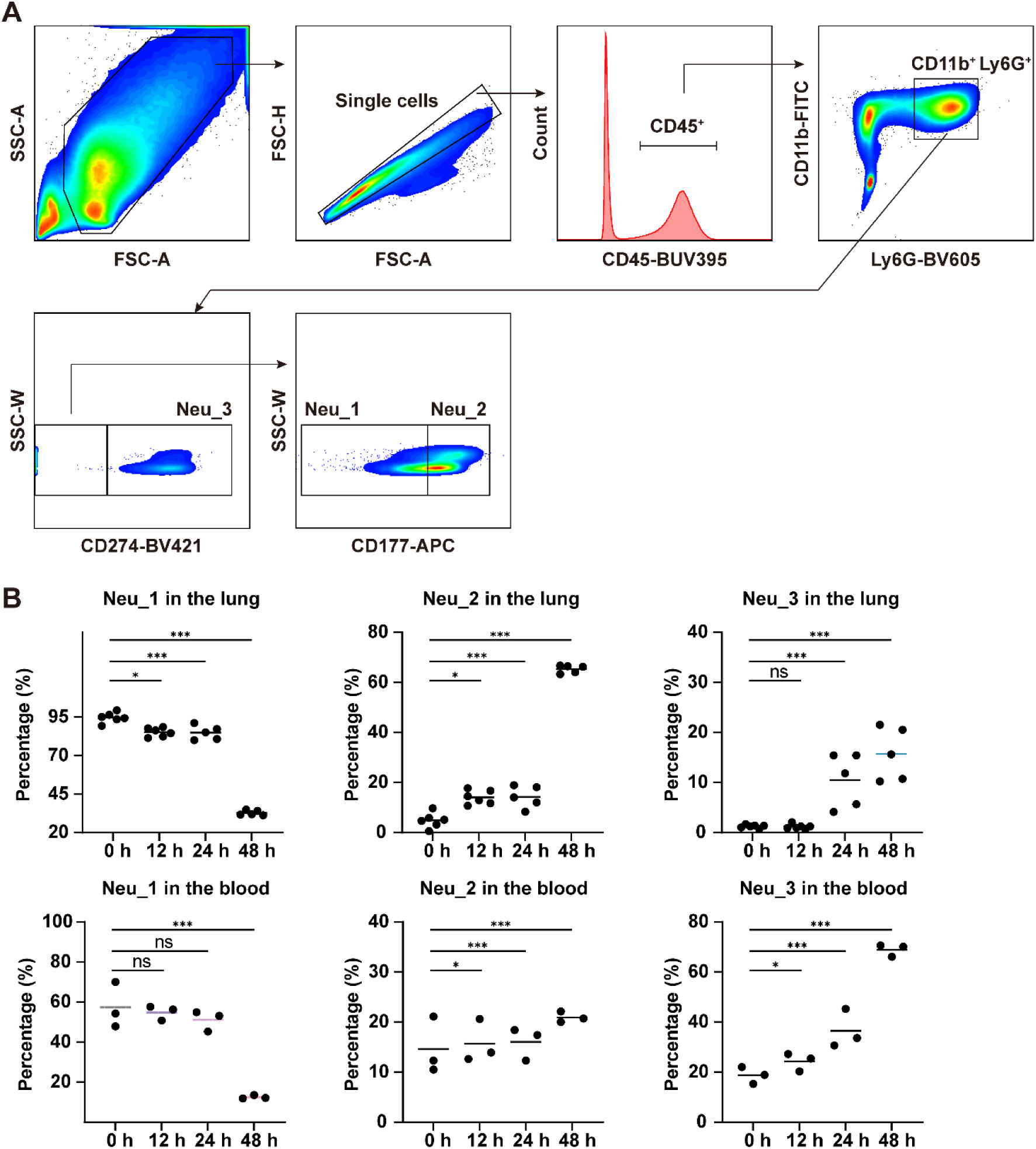
Flow cytometry analysis of Neu_1 to Neu_3 in the infected lung. (A) Gating strategy for Neu_1 (CD45^+^ CD11b^+^ Ly6G^+^ CD274^-^ CD177^-^), Neu_2 (CD45^+^ CD11b^+^ Ly6G^+^MPO^+^ CD274^-^ CD177^+^), and Neu_3 (CD45^+^ CD11b^+^ Ly6G^+^ MPO^+^ CD274^+^). scRNA-seq showing the significant up-regulation of CD274 in Neu_3 compared to Neu_1/2, and thus CD274 is used as a marker to distinguish Neu_3 from Neu_1/2 in flow cytometry. (B) Count of Neu_1 to Neu_3 over time. n=3-6 biologically independent mice. Results are expressed as mean ± SD. Significance is analyzed using one-way ANOVA with Bonferroni correction. ns, not significant, * *P*<0.05, ** *P*<0.01, *** *P*<0.001.

**Figure S19.**
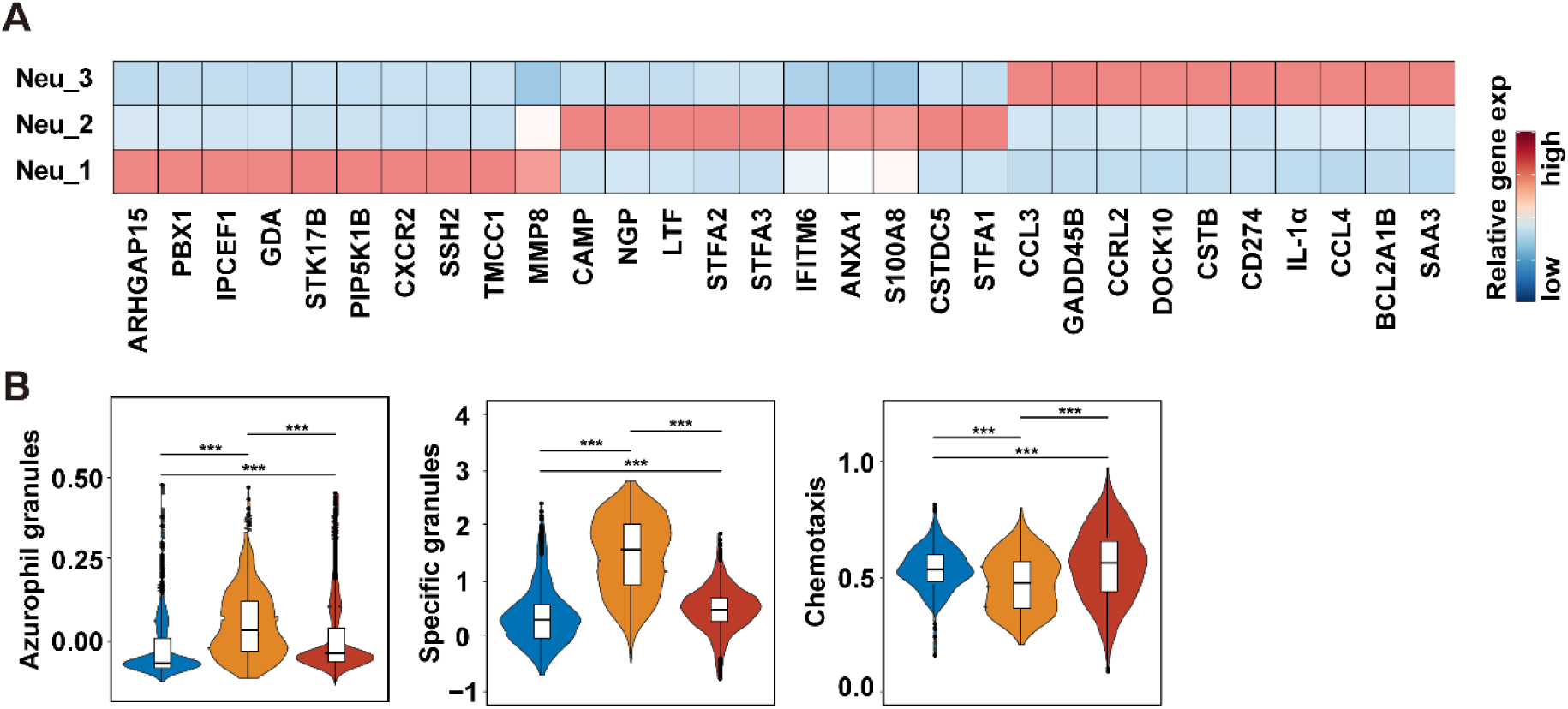
scRNA-seq analysis of gene expression profiles of Neu_1 to Neu_3. (A) Heatmap showing the 10 most significantly up-regulated genes in each of Neu_1 to Neu_3. (B) Violin plots showing expression scores of distinct gene sets in Neu_1 to Neu_3. The two granule gene sets, as previously described [3], are highly correlated to Neu degranulation activation, while the chemotaxis gene set GO:0030593 to pro-inflammatory levels [2]. Significance is analyzed using one-way ANOVA with Bonferroni correction. ns, not significant, * *P*<0.05, ** *P*<0.01, *** *P*<0.001.

**Figure S20.**
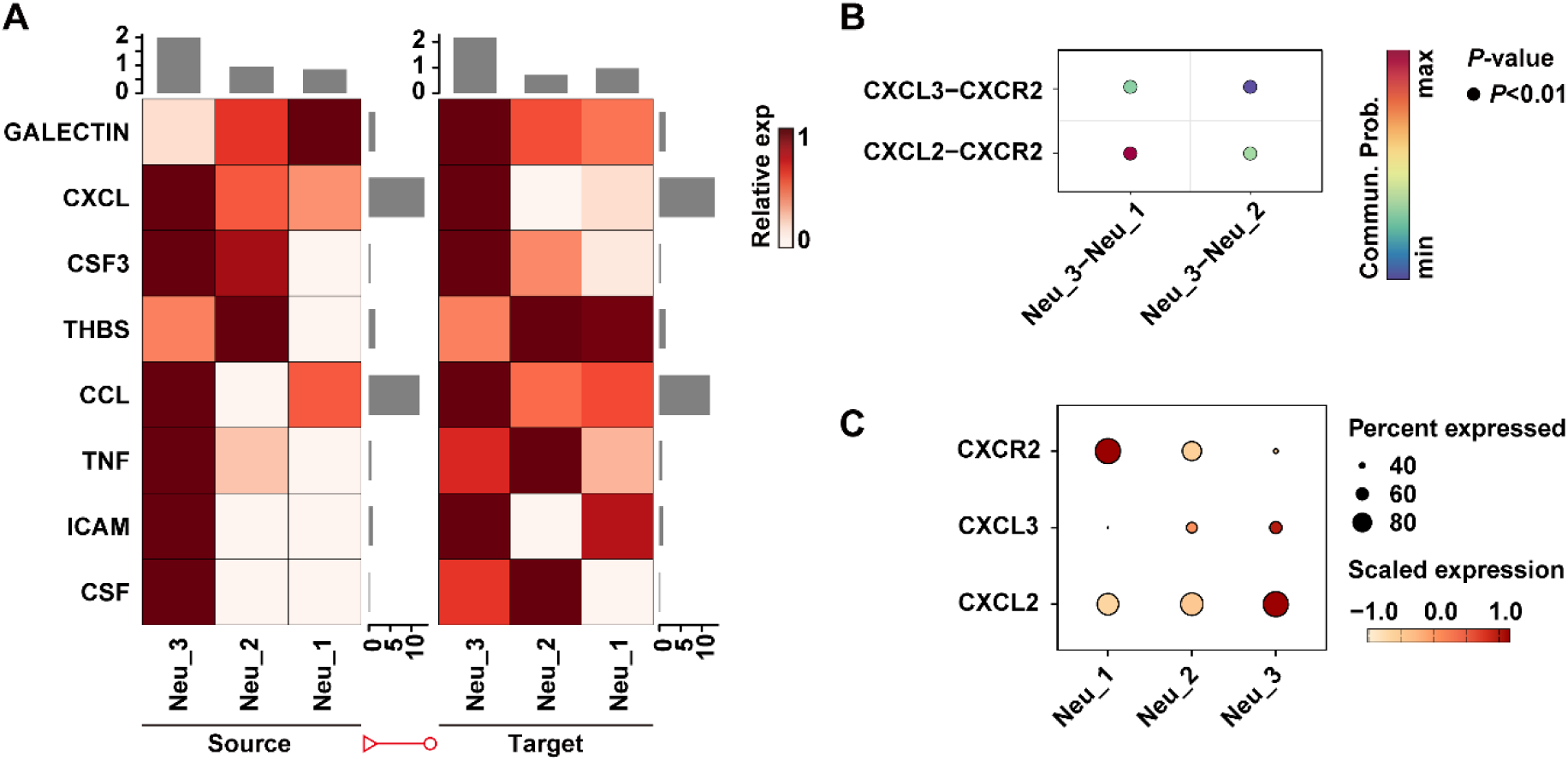
Cell–cell interaction among Neu_1 to Neu_3 derived from scRNA-seq data. Neu_3 emits the signals related to cell adhesion (ICAM), chemotaxis (CXCL, CCL, CSF, and CSF3), and inflammation (TNF, THBS, and GALECTIN), which acted on Neu_1/2. (A) Heatmaps showing intercellular signaling patterns between source cells and target cells. Upper bar charts quantifying emission (left) and reception (right) signals for different cell subsets, while right-side bar charts quantying emission (left) and reception (right) signals for different pathways. (B) CXCL-CXCR axes identified for source–target cells pairs. (C) Dotplot showing expression levels of CXCL-CXCR genes in Neu_3 related to Neu_1/2.

**Figure S21.**
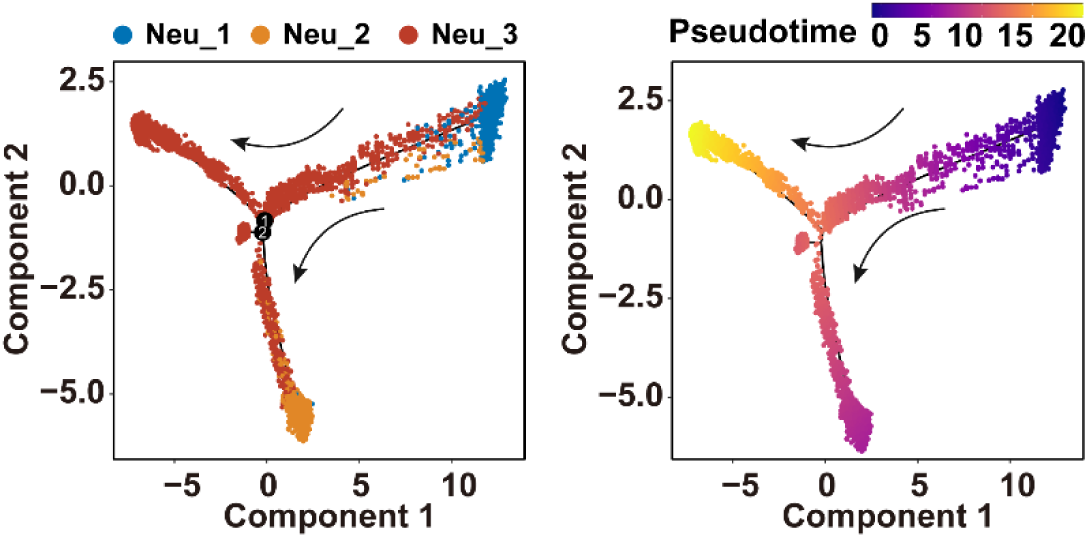
Trajectory analysis of Neu_1 to Neu_3 by pseudotime ordering (right) and cell type coloring (left).

**Figure S22.**
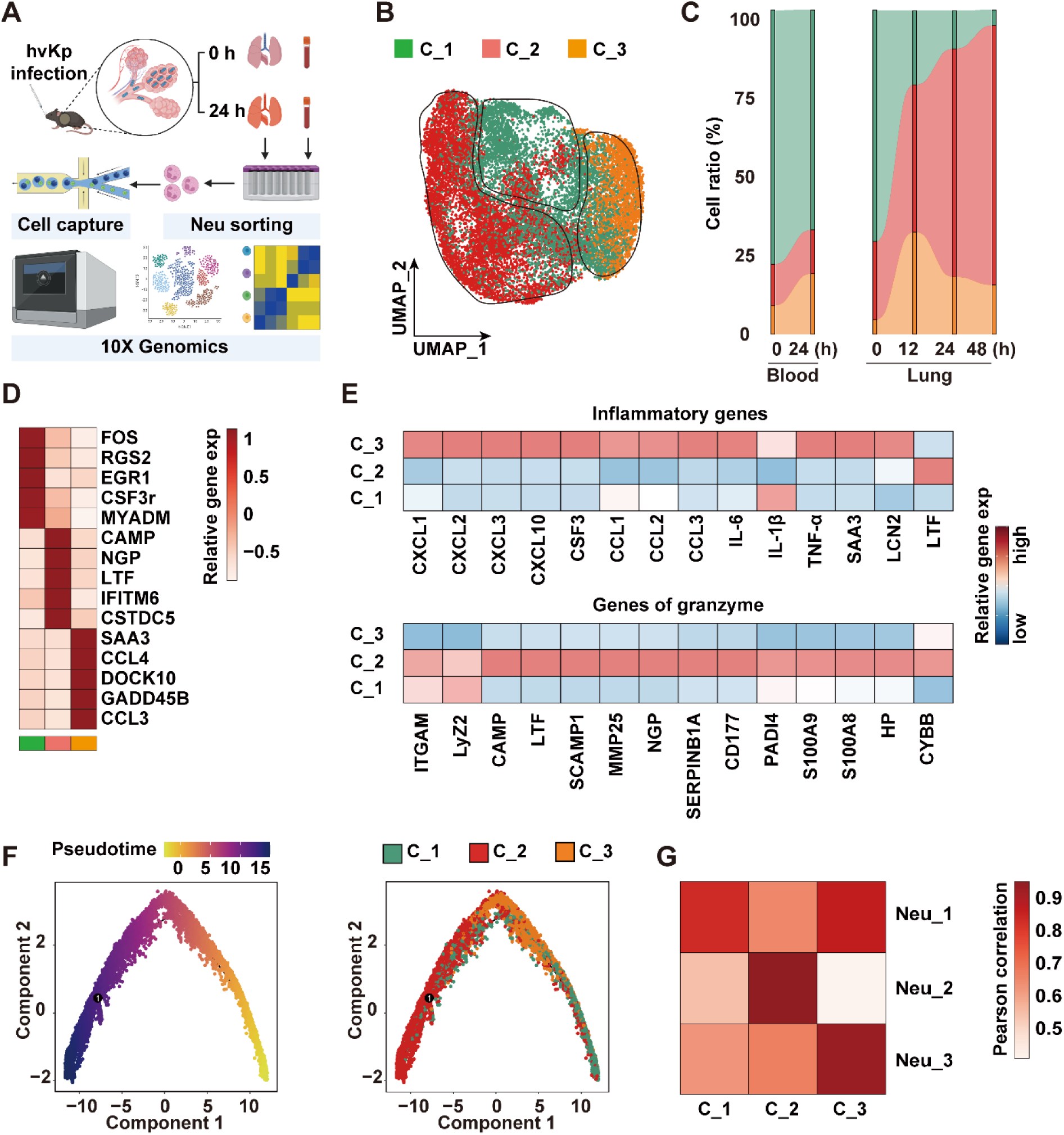
scRNA-seq comparison of Neu subsets in the infected bloodstream and lung. (A) Workflow for the second-round scRNA-seq. (B) UMAP plot of 3 Neu subsets (C_1– C_3). (C) Distribution of C_1–C_3 over time in the bloodstream and lung. (D) Heatmap showing the 10 most significantly up-regulated genes in each of C_1–C_3. (E) Heatmaps showing expression levels of inflammatory and granzyme genes in C_1–C_3. (F) Trajectory analysis of C_1–C_3 by pseudotime ordering (left) and cell type coloring (right). (G) Correlation of C_1–C_3 from the second-round scRNA-seq with Neu_1 to Neu_3 from the first-round. Coefficient matrix showing deconvolution results of bulk profiles of indicated Neu subsets. The 200 most significantly differentially regulated genes from each of C_1– C_3 are selected as the signatures for deconvolution. Each column is normalized by column sums.

**Figure S23.**
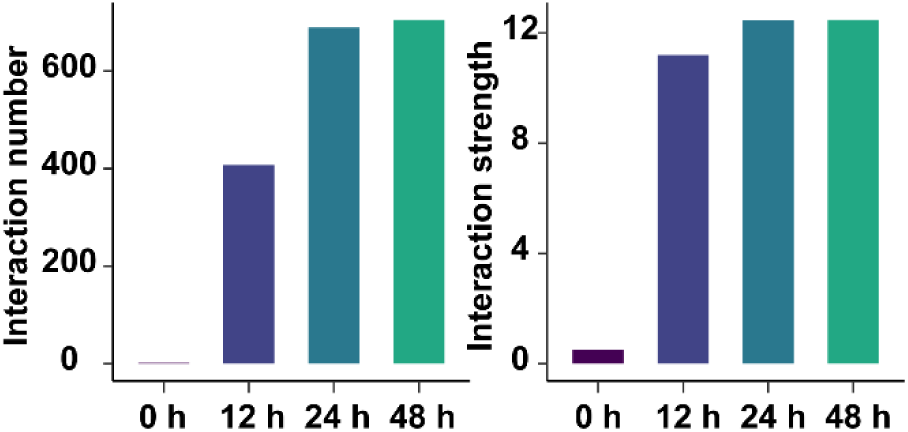
Overall number (left) and strength (right) of cell–cell interaction among Fib_3, AT2_2, Mono_3, and Neu over time.

**Figure S24.**
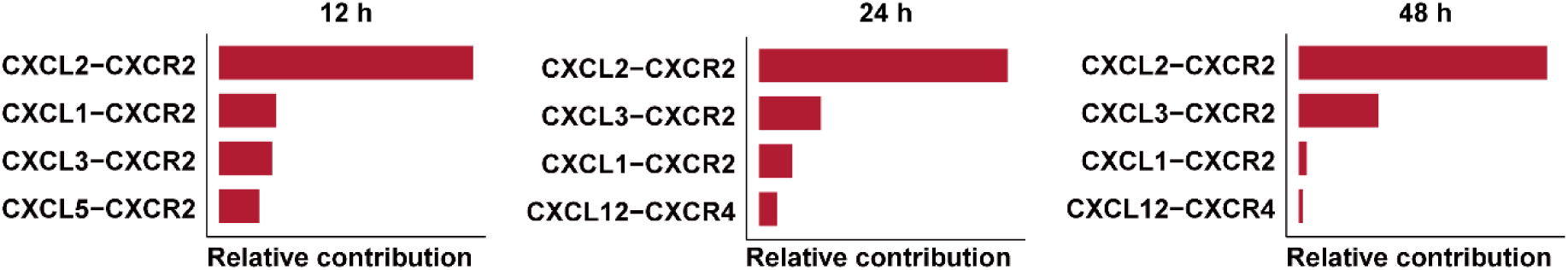
Relative contribution of CXCL-CXCR pairs to cell–cell communication among Fib_3, AT2_2, Mono_3, and Neu over time.

**Figure S25.**
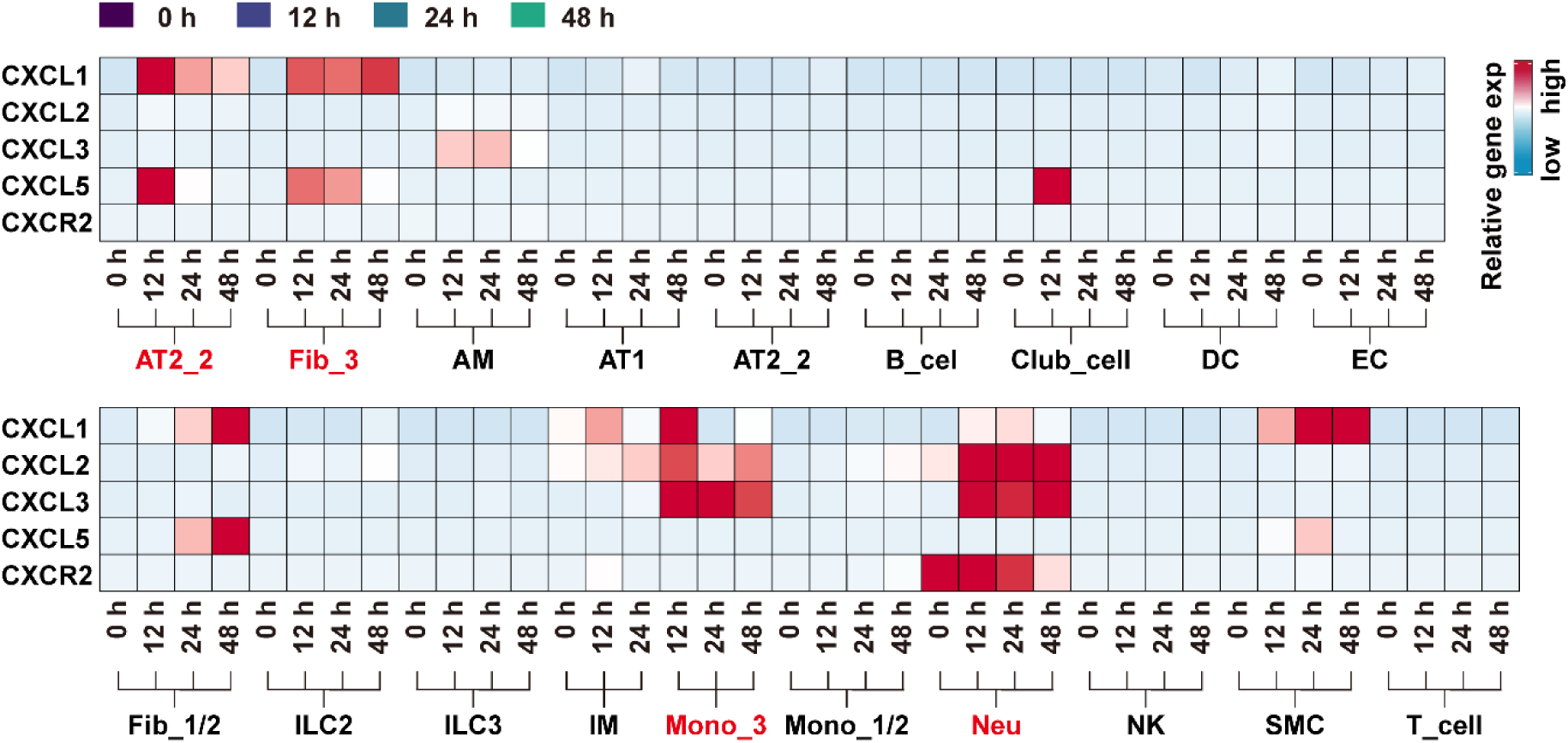
Heatmap showing expression levels of CXCL-CXCR pairs in different cell types over time.

**Figure S26.**
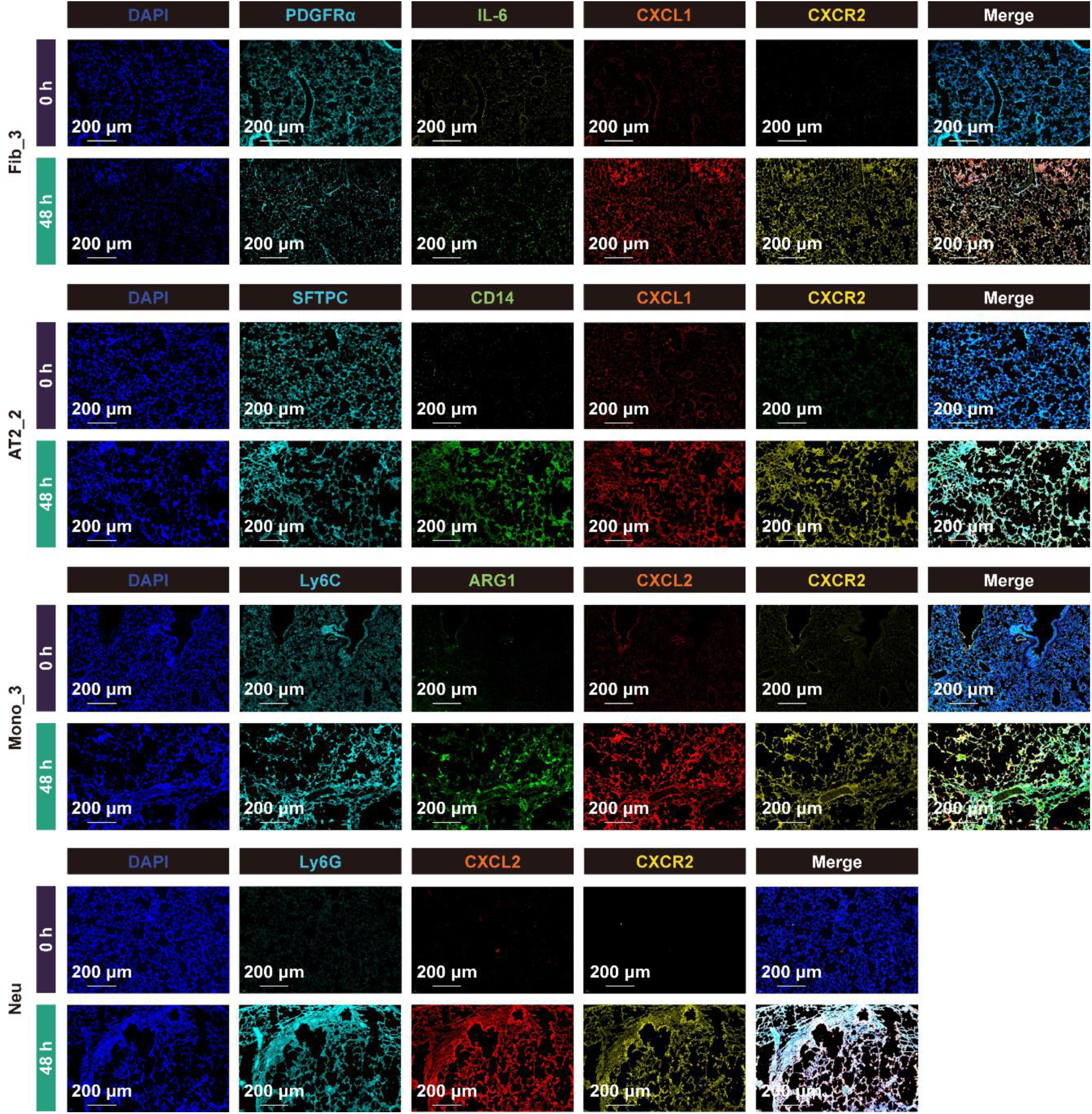
Immunofluorescence staining of PDGFRα, IL-6, SFTPC, CD14, CXCL1, Ly6C, ARG1, Ly6G, CXCL2, and CXCR2 in the lung tissues. The results showing that the co-localization of CXCR2 with each of Fib_3 (PDGFRα^+^ IL-6^+^ CXCL1^+^), AT2_2 (SFTPC^+^ CD14^+^ CXCL1^+^), Mono_3 (ARG1^+^ Ly6C^+^ CXCL2^+^), and Neu (Ly6G^+^ CXCL2^+^) are enhanced at 48 h relative to 0 h. Representative images from n=5 biologically independent mice per time point.

**Figure S27.**
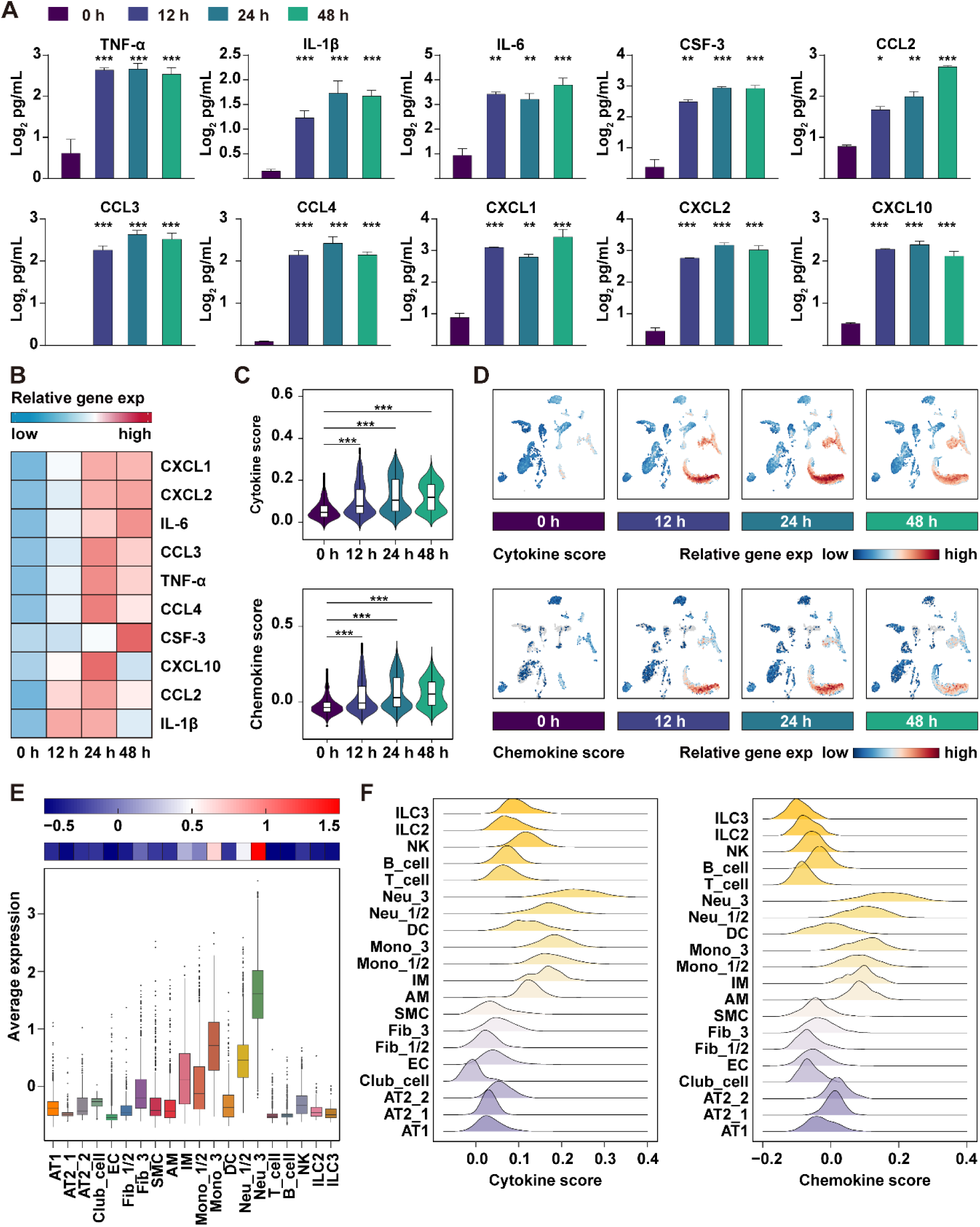
Hyper-inflammatory cascades driven by Neu_3 in the infected lung. (A) Count of the 10 major pro-inflammatory cytokines (TNF-α, IL-1β, IL-6, and CSF-3) and chemokines (CCL2, CCL3, CCL4, CXCL1, CXCL2, and CXCL10) in BALF over time. n=3 biologically independent mice. Significance is analyzed using one-way ANOVA with Bonferroni correction. ns, not significant, * *P*<0.05, ** *P*<0.01, *** *P*<0.001. Data of (B) to (F) are derived from scRNA-seq. (B) Heatmap showing expression levels of the above 10 pro-inflammatory cytokines and chemokines over time. (C) Violin plots showing expression scores of the 2 gene sets over time. Cytokine score (upper): cytokine production gene set GO:0001819. Chemokine score (lower): chemokine production gene set GO:0032642. Significance is analyzed using one-way ANOVA with Bonferroni correction. ns, not significant, * *P*<0.05, ** *P*<0.01, *** *P*<0.001. (D) UMAP plots showing expression scores of the above 2 gene sets in all identified cell types over time. (E) Boxplot showing expression levels of the above 10 cytokines and chemokines in all identified cell types, together with heatmap (upper) showing normalized gene expression levels. (F) Ridge plots showing expression scores of the above 2 gene sets in all identified cell types.

**Figure S28.**
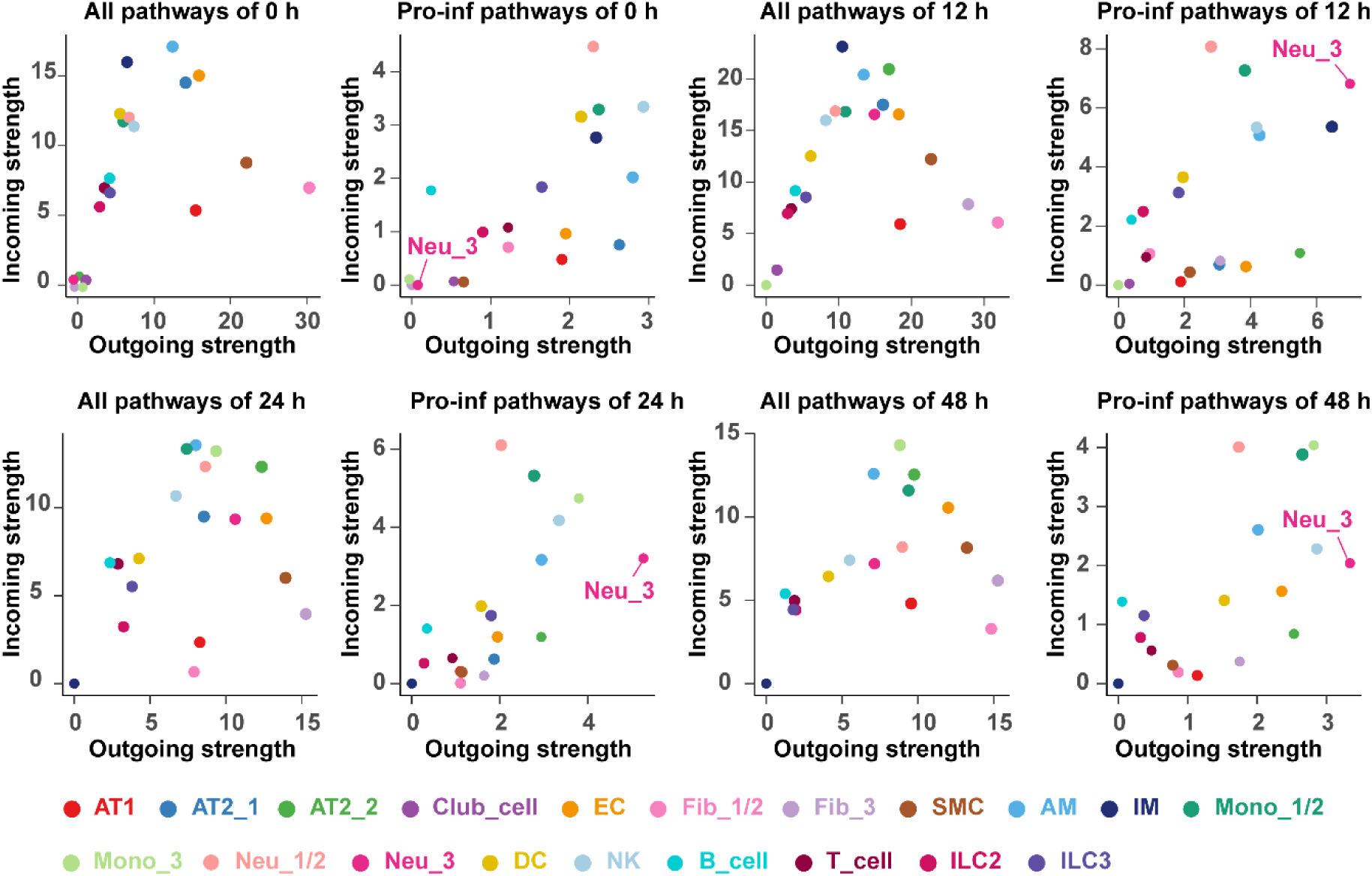
Global signaling interactomes and core pro-inflammatory pathways in all identified cell types over time. Cell types are highlighted by different colors. The *x*-axis indicates signal emission intensity, and the *y*-axis indicates signal reception intensity.

**Figure S29.**
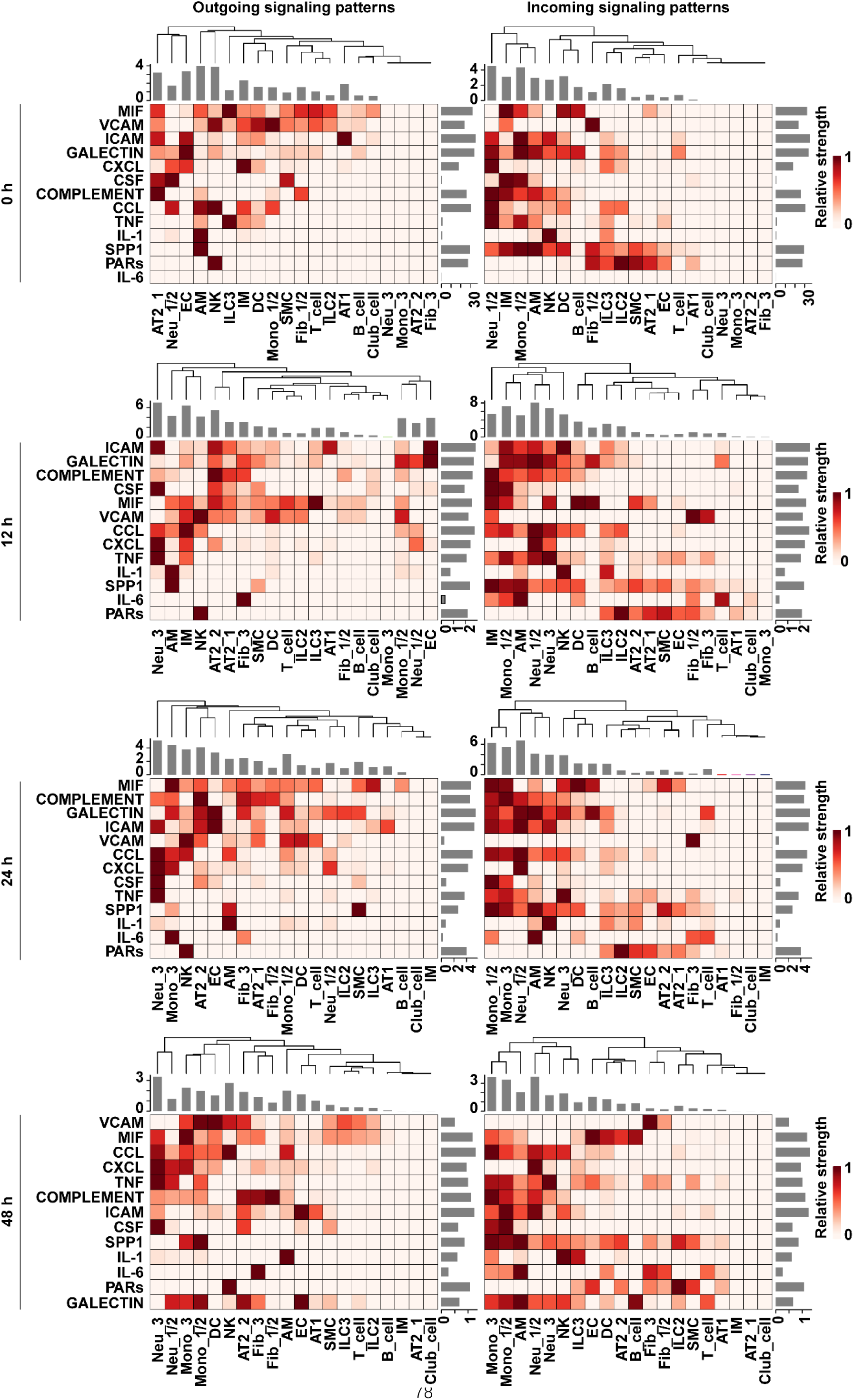
Intercellular signaling patterns of between the 13 pro-inflammatory pathways (*x*-axis) and all identified cell types (*y*-axis) over time. Upper bar charts quantified emission (left) and reception (right) signals for different cell types, while right-side bar charts quantified emission (left) and reception (right) signals for different pathways.

**Table S1.** Nomenclature of cell subsets and their protein markers.

| **Cell type** | **Protein markers** |  |
|  | **Flow cytometry** | **Immunofluorescence staining** |
|---|---|---|
| Fib_1 | CD45<sup>-</sup> CD31<sup>-</sup> CD326<sup>-</sup> BST2<sup>low</sup> | **-** |
| Fib_2 |  | **-** |
| Fib_3 | CD45<sup>-</sup> CD31<sup>-</sup> CD326<sup>-</sup> BST2<sup>high</sup> | PDGFRα<sup>+</sup> IL-6<sup>+</sup> CXCL1<sup>+</sup> |
| AT2_1 | CD45<sup>-</sup> CD31<sup>-</sup> CD326<sup>+</sup> MHC-II<sup>+</sup> ANXA1<sup>-</sup> | **-** |
| AT2_2 | CD45<sup>-</sup> CD31<sup>-</sup> CD326<sup>+</sup> MHC-II<sup>+</sup> ANXA1<sup>+</sup> | SFTPC<sup>+</sup> CD14<sup>+</sup> CXCL1<sup>+</sup> |
| Mono_1 (Mono<sup>ai</sup>) | CD45<sup>+</sup> CD11b<sup>+</sup> Ly6G<sup>-</sup> F4/80<sup>-</sup> CD11c<sup>-</sup> Ly6C2<sup>-</sup> CCR2<sup>-</sup> | **-** |
| Mono_2 (Mono<sup>pi</sup>) | CD45<sup>+</sup> CD11b<sup>+</sup> Ly6G<sup>-</sup> F4/80<sup>-</sup> CD11c<sup>-</sup> Ly6C2<sup>+</sup> CCR2<sup>+</sup> | **-** |
| Mono_3 | CD45<sup>+</sup> CD11b<sup>+</sup> Ly6G<sup>-</sup> F4/80<sup>-</sup> CD11c<sup>-</sup> Ly6C2<sup>+</sup> CCR2<sup>-</sup> | Ly6C2<sup>+</sup> ARG1<sup>+</sup> CXCL2<sup>+</sup> |
| Neu_1 | CD45<sup>+</sup> CD11b<sup>+</sup> Ly6G<sup>+</sup> CD274<sup>-</sup> CD177<sup>-</sup> | **-** |
| Neu_2 | CD45<sup>+</sup> CD11b<sup>+</sup> Ly6G<sup>+</sup> CD274<sup>-</sup> CD177<sup>+</sup> | Ly6G<sup>+</sup> MPO<sup>+</sup> CD177<sup>+</sup> CYBB<sup>+</sup> |
| Neu_3 | CD45<sup>+</sup> CD11b<sup>+</sup> Ly6G<sup>+</sup> CD274<sup>+</sup> | Ly6G<sup>+</sup> MPO<sup>+</sup> CD274<sup>+</sup> CXCL2<sup>+</sup> |

**Table S2.** Staining panel of flow cytometry for Neu subsets.

| **Antigen_Fluorescent** | **Clone ID** | **RRID** | **Cat#** | **Company** |
|---|---|---|---|---|
| Purified CD16/CD32 | 2.4G2 | AB_394656 | 553141 | BD Biosciences |
| BUV395 CD45 | 30-F11 | AB_2651134 | 564279 | BD Biosciences |
| FITC CD11b | M1/70 | AB_394774 | 553310 | BD Biosciences |
| BV605 Ly6G | 1A8 | AB_2737946 | 563005 | BD Biosciences |
| BV421 CD274 | MIH5 | AB_2738911 | 564716 | BD Biosciences |
| AF647 CD177 | Y127 | AB_2869790 | 566599 | BD Biosciences |

**Table S3.** Staining panel of flow cytometry for Mono subsets.

| **Antigen_Fluorescent** | **Clone ID** | **RRID** | **Cat#** | **Company** |
|---|---|---|---|---|
| Purified CD16/CD32 | 2.4G2 | AB_394656 | 553141 | BD Biosciences |
| BUV395 CD45 | 30-F11 | AB_2651134 | 564279 | BD Biosciences |
| FITC CD11b | M1/70 | AB_394774 | 553310 | BD Biosciences |
| BV605 Ly6G | 1A8 | AB_2737946 | 563005 | BD Biosciences |
| BV421 F4/80 | T45-2342 | AB_2734779 | 565411 | BD Biosciences |
| PE-cy7 CD11c | HL3 | AB_2033997 | 561022 | BD Biosciences |
| BV786 Ly6C | AL-21 | AB_3644249 | 569012 | BD Biosciences |
| AF647 CCR2/CD192 | Y15-488.rMAb | AB_3684203 | 568349 | BD Biosciences |

**Table S4.** Staining panel of flow cytometry for Fib/AT2 subsets.

| **Antigen_Fluorescent** | **Clone ID** | **RRID** | **Cat#** | **Company** |
|---|---|---|---|---|
| Purified CD16/CD32 | 2.4G2 | AB_394656 | 553141 | BD Biosciences |
| BUV395 CD45 | 30-F11 | AB_2651134 | 564279 | BD Biosciences |
| BB515 CD326 | G8.8 | AB_2739232 | 565425 | BD Biosciences |
| PE-cy7 CD31 | 390 | AB_10612003 | 561410 | BD Biosciences |
| RB705 BST2/CD317 | 927 | AB_3689989 | 757833 | BD Biosciences |
| BV650 MHC-II | M5/114 | AB_2738192 | 563415 | BD Biosciences |
| PE ANXA1 | EPR19342 | AB_2890907 | ab214486 | Abcam |

**Table S5.**
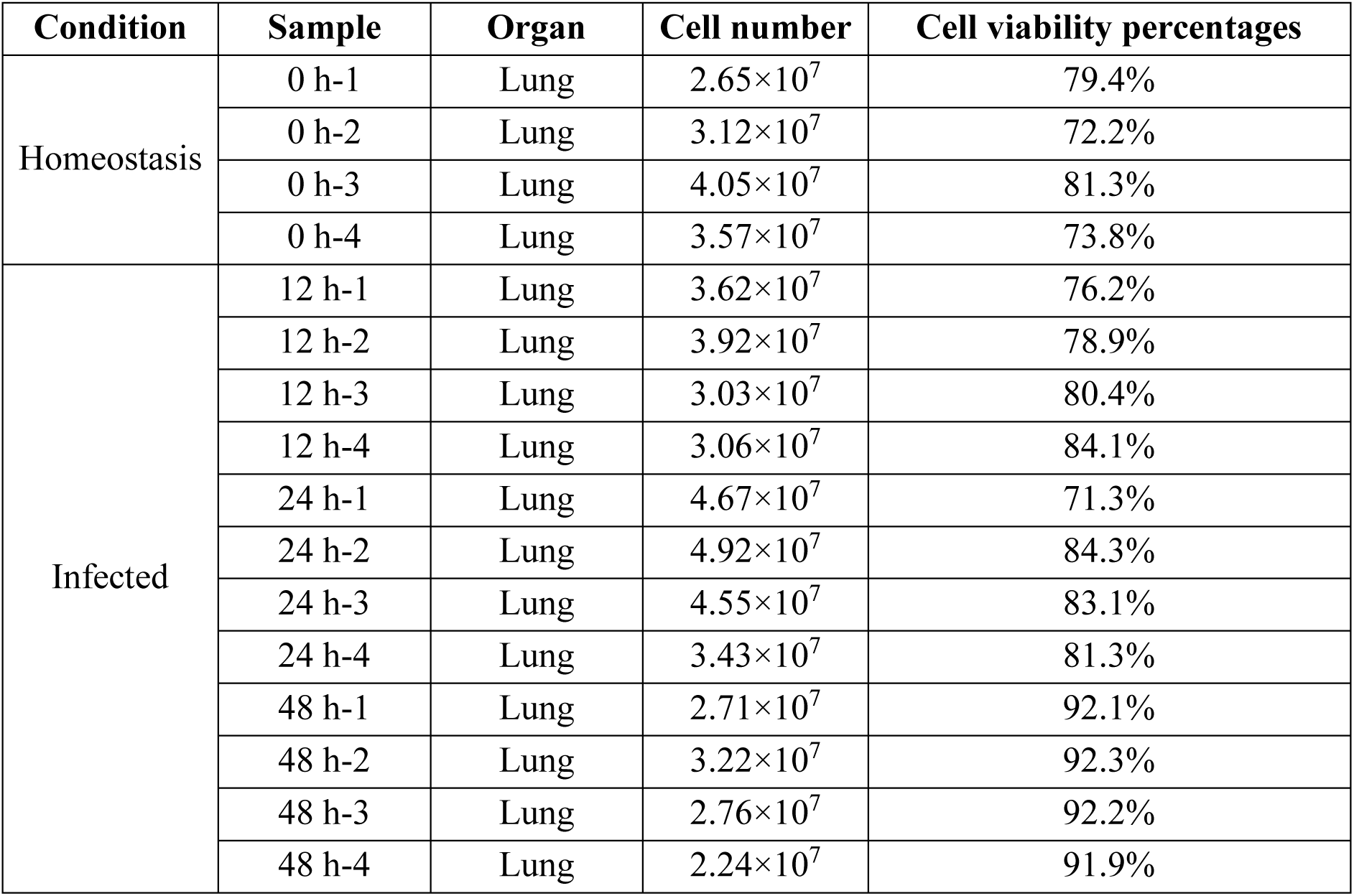
Summary of sample information.

| **Condition** | **Sample** | **Organ** | **Cell number** | **Cell viability percentages** |
|---|---|---|---|---|
| Homeostasis | 0 h-1 | Lung | 2.65×10<sup>7</sup> | 79.4% |
|  | 0 h-2 | Lung | 3.12×10<sup>7</sup> | 72.2% |
|  | 0 h-3 | Lung | 4.05×10<sup>7</sup> | 81.3% |
|  | 0 h-4 | Lung | 3.57×10<sup>7</sup> | 73.8% |
| Infected | 12 h-1 | Lung | 3.62×10<sup>7</sup> | 76.2% |
|  | 12 h-2 | Lung | 3.92×10<sup>7</sup> | 78.9% |
|  | 12 h-3 | Lung | 3.03×10<sup>7</sup> | 80.4% |
|  | 12 h-4 | Lung | 3.06×10<sup>7</sup> | 84.1% |
|  | 24 h-1 | Lung | 4.67×10<sup>7</sup> | 71.3% |
|  | 24 h-2 | Lung | 4.92×10<sup>7</sup> | 84.3% |
|  | 24 h-3 | Lung | 4.55×10<sup>7</sup> | 83.1% |
|  | 24 h-4 | Lung | 3.43×10<sup>7</sup> | 81.3% |
|  | 48 h-1 | Lung | 2.71×10<sup>7</sup> | 92.1% |
|  | 48 h-2 | Lung | 3.22×10<sup>7</sup> | 92.3% |
|  | 48 h-3 | Lung | 2.76×10<sup>7</sup> | 92.2% |
|  | 48 h-4 | Lung | 2.24×10<sup>7</sup> | 91.9% |

**Table S6.** Signature genes (top 10 differentially expressed genes) of each lung cell population.

| **gene** | **p_val** | **avg_log<sub>2</sub>FC** | **pct.1** | **pct.2** | **p_val_adj** | **Cell type** |
|---|---|---|---|---|---|---|
| Ager | 0 | 5.844904674 | 0.946 | 0.084 | 0 | AT1 |
| Hopx | 0 | 4.863872374 | 0.972 | 0.37 | 0 | AT1 |
| Selenbp1 | 0 | 3.965711704 | 0.809 | 0.142 | 0 | AT1 |
| Cldn18 | 0 | 3.892966054 | 0.841 | 0.069 | 0 | AT1 |
| Prdx6 | 0 | 3.876005877 | 0.961 | 0.562 | 0 | AT1 |
| Emp2 | 0 | 3.614254153 | 0.922 | 0.192 | 0 | AT1 |
| Slc39a8 | 0 | 3.610263981 | 0.708 | 0.054 | 0 | AT1 |
| Krt7 | 0 | 3.554287324 | 0.749 | 0.043 | 0 | AT1 |
| Clic3 | 0 | 3.483215503 | 0.758 | 0.041 | 0 | AT1 |
| Cystm1 | 0 | 3.46447546 | 0.823 | 0.098 | 0 | AT1 |
| Sftpc | 0 | 9.139703031 | 0.995 | 0.02 | 0 | AT2 |
| Sftpa1 | 0 | 7.674992581 | 0.996 | 0.017 | 0 | AT2 |
| Sftpb | 0 | 6.297703177 | 0.997 | 0.014 | 0 | AT2 |
| Sftpd | 0 | 5.995089658 | 0.998 | 0.007 | 0 | AT2 |
| Cxcl15 | 0 | 5.559158953 | 0.992 | 0.012 | 0 | AT2 |
| Slc34a2 | 0 | 5.157496601 | 0.992 | 0.009 | 0 | AT2 |
| Cbr2 | 0 | 4.899095884 | 0.961 | 0.023 | 0 | AT2 |
| Wfdc2 | 0 | 4.792779138 | 1 | 0.02 | 0 | AT2 |
| Scd1 | 0 | 4.585815761 | 0.987 | 0.081 | 0 | AT2 |
| Lyz2 | 0 | 4.502601931 | 0.996 | 0.302 | 0 | AT2 |
| Scgb3a2 | 0 | 6.322280857 | 0.81 | 0.002 | 0 | Club_cell |
| Cyp2f2 | 0 | 4.321945728 | 0.738 | 0.008 | 0 | Club_cell |
| Lypd2 | 0 | 2.67431716 | 0.548 | 0.001 | 0 | Club_cell |
| Retnla | 1.06E-177 | 5.583616615 | 0.452 | 0.01 | 2.50E-173 | Club_cell |
| Cbr2 | 5.49E-168 | 5.187387376 | 0.952 | 0.049 | 1.29E-163 | Club_cell |
| Wfdc2 | 4.29E-160 | 4.102763705 | 0.929 | 0.048 | 1.01E-155 | Club_cell |
| Ldhb | 1.73E-79 | 2.578832788 | 0.738 | 0.063 | 4.08E-75 | Club_cell |
| Scgb1a1 | 2.37E-73 | 10.88798898 | 0.976 | 0.136 | 5.58E-69 | Club_cell |
| Selenbp1 | 2.19E-41 | 2.784534437 | 0.833 | 0.155 | 5.17E-37 | Club_cell |
| Gsto1 | 7.19E-27 | 2.56542576 | 0.643 | 0.129 | 1.69E-22 | Club_cell |
| Ly6c1 | 0 | 4.626194442 | 0.949 | 0.115 | 0 | EC |
| Calcrl | 0 | 4.488057087 | 0.966 | 0.135 | 0 | EC |
| Cldn5 | 0 | 4.419838843 | 0.956 | 0.052 | 0 | EC |
| Ramp2 | 0 | 4.309598052 | 0.949 | 0.072 | 0 | EC |
| Ly6a | 0 | 4.213398597 | 0.971 | 0.286 | 0 | EC |
| Hpgd | 0 | 4.178392882 | 0.879 | 0.086 | 0 | EC |
| Galnt18 | 0 | 3.974311194 | 0.928 | 0.052 | 0 | EC |
| Ptprb | 0 | 3.907872178 | 0.87 | 0.049 | 0 | EC |
| Flt1 | 0 | 3.875386351 | 0.952 | 0.095 | 0 | EC |
| Cyyr1 | 0 | 3.838861342 | 0.931 | 0.035 | 0 | EC |
| Mgp | 0 | 5.851759424 | 0.983 | 0.108 | 0 | Fib |
| Gsn | 0 | 5.231418643 | 0.951 | 0.3 | 0 | Fib |
| Inmt | 0 | 4.944266362 | 0.844 | 0.024 | 0 | Fib |
| Cxcl14 | 0 | 4.547611275 | 0.814 | 0.027 | 0 | Fib |
| Gpx3 | 0 | 4.46146875 | 0.954 | 0.108 | 0 | Fib |
| Saa1 | 0 | 4.333117994 | 0.308 | 0.025 | 0 | Fib |
| Timp1 | 0 | 4.268747404 | 0.58 | 0.069 | 0 | Fib |
| Serpina3n | 0 | 4.047349768 | 0.764 | 0.031 | 0 | Fib |
| Fmo2 | 0 | 4.001199075 | 0.878 | 0.18 | 0 | Fib |
| Gm13889 | 0 | 3.839341507 | 0.723 | 0.136 | 0 | Fib |
| Pdzd2 | 0 | 3.870603391 | 0.657 | 0.173 | 0 | SMC |
| Acta2 | 0 | 3.866904813 | 0.421 | 0.058 | 0 | SMC |
| Tagln | 0 | 3.643292695 | 0.483 | 0.028 | 0 | SMC |
| Gucy1a1 | 0 | 3.618021396 | 0.65 | 0.025 | 0 | SMC |
| Csmd1 | 0 | 3.499912115 | 0.34 | 0.004 | 0 | SMC |
| Kcnq5 | 0 | 3.296078585 | 0.485 | 0.099 | 0 | SMC |
| Gucy1b1 | 0 | 3.178194677 | 0.617 | 0.023 | 0 | SMC |
| Postn | 0 | 3.175298857 | 0.542 | 0.011 | 0 | SMC |
| Cox4i2 | 0 | 3.06286064 | 0.536 | 0.033 | 0 | SMC |
| Sox5 | 0 | 3.057953704 | 0.787 | 0.097 | 0 | SMC |
| Kcnip4 | 0 | 4.980272048 | 0.877 | 0.005 | 0 | AM |
| Mrc1 | 0 | 4.696094632 | 0.964 | 0.018 | 0 | AM |
| Chil3 | 0 | 3.720673008 | 0.994 | 0.27 | 0 | AM |
| Atp6v0d2 | 0 | 3.652268727 | 0.987 | 0.024 | 0 | AM |
| Plet1 | 0 | 3.648206622 | 0.978 | 0.022 | 0 | AM |
| Ccl6 | 0 | 3.33885135 | 0.991 | 0.241 | 0 | AM |
| Ear2 | 0 | 3.16736976 | 0.949 | 0.053 | 0 | AM |
| Abcg1 | 0 | 3.159816391 | 0.949 | 0.198 | 0 | AM |
| Tcf7l2 | 0 | 3.031680632 | 0.948 | 0.263 | 0 | AM |
| Htr2c | 0 | 3.004554496 | 0.883 | 0.001 | 0 | AM |
| C1qa | 0 | 5.425600798 | 0.97 | 0.018 | 0 | IM |
| C1qb | 0 | 5.194887668 | 1 | 0.028 | 0 | IM |
| C1qc | 0 | 4.828628774 | 0.97 | 0.023 | 0 | IM |
| Mrc1 | 0 | 3.474296934 | 0.97 | 0.034 | 0 | IM |
| Pf4 | 1.13E-270 | 3.608947834 | 0.806 | 0.033 | 2.65E-266 | IM |
| Ccl12 | 1.13E-251 | 4.516760517 | 0.522 | 0.015 | 2.66E-247 | IM |
| Cd83 | 1.72E-113 | 3.540495365 | 0.97 | 0.126 | 4.04E-109 | IM |
| Apoe | 2.06E-45 | 4.828776719 | 0.851 | 0.268 | 4.86E-41 | IM |
| H2-Eb1 | 4.90E-44 | 3.600839961 | 0.836 | 0.24 | 1.15E-39 | IM |
| Cd74 | 8.04E-42 | 3.435050132 | 0.97 | 0.372 | 1.89E-37 | IM |
| F13a1 | 0 | 3.504018243 | 0.694 | 0.05 | 0 | Mono |
| Ms4a6c | 0 | 3.246879336 | 0.942 | 0.06 | 0 | Mono |
| Pid1 | 0 | 3.08650437 | 0.93 | 0.081 | 0 | Mono |
| S100a4 | 0 | 2.983349829 | 0.84 | 0.061 | 0 | Mono |
| Tgfbi | 0 | 2.728403355 | 0.892 | 0.148 | 0 | Mono |
| Ctss | 0 | 2.695663284 | 0.993 | 0.311 | 0 | Mono |
| Saa3 | 0 | 2.662501577 | 0.667 | 0.189 | 0 | Mono |
| Plac8 | 0 | 2.595632143 | 0.9 | 0.363 | 0 | Mono |
| Cybb | 0 | 2.450762549 | 0.973 | 0.2 | 0 | Mono |
| Gpx1 | 0 | 2.41469863 | 0.97 | 0.43 | 0 | Mono |
| Ccl17 | 0 | 4.159218431 | 0.556 | 0.007 | 0 | DC |
| H2-Eb1 | 0 | 3.71749343 | 0.925 | 0.23 | 0 | DC |
| H2-Aa | 0 | 3.526887439 | 0.937 | 0.264 | 0 | DC |
| Cd74 | 0 | 3.412978553 | 0.985 | 0.364 | 0 | DC |
| Ccl22 | 0 | 3.131499553 | 0.447 | 0.003 | 0 | DC |
| H2-Ab1 | 3.13E-305 | 3.525746602 | 0.897 | 0.296 | 7.37E-301 | DC |
| Crip1 | 1.56E-264 | 3.006064636 | 0.964 | 0.459 | 3.67E-260 | DC |
| Cst3 | 4.99E-262 | 3.922571269 | 0.994 | 0.692 | 1.18E-257 | DC |
| Fscn1 | 4.17E-232 | 2.619885468 | 0.287 | 0.031 | 9.81E-228 | DC |
| Fabp5 | 5.29E-53 | 3.025898036 | 0.438 | 0.198 | 1.25E-48 | DC |
| S100a9 | 0 | 5.574662602 | 0.888 | 0.067 | 0 | Neu |
| Retnlg | 0 | 5.540285969 | 0.709 | 0.016 | 0 | Neu |
| Cxcl2 | 0 | 5.081706373 | 0.967 | 0.157 | 0 | Neu |
| Ngp | 0 | 5.053868689 | 0.35 | 0.006 | 0 | Neu |
| S100a8 | 0 | 4.884493924 | 0.907 | 0.089 | 0 | Neu |
| Ccl3 | 0 | 4.838012828 | 0.793 | 0.136 | 0 | Neu |
| Ccl4 | 0 | 4.44310444 | 0.75 | 0.135 | 0 | Neu |
| Gadd45b | 0 | 4.440350871 | 0.835 | 0.334 | 0 | Neu |
| Il1rn | 0 | 4.20164071 | 0.887 | 0.149 | 0 | Neu |
| Acod1 | 0 | 4.095291112 | 0.921 | 0.13 | 0 | Neu |
| Trbc2 | 0 | 3.545859621 | 0.962 | 0.017 | 0 | T_cell |
| Ms4a4b | 0 | 3.486656017 | 0.959 | 0.071 | 0 | T_cell |
| Gm2682 | 0 | 3.429629285 | 0.936 | 0.031 | 0 | T_cell |
| Skap1 | 0 | 3.386168919 | 0.976 | 0.04 | 0 | T_cell |
| Lef1 | 0 | 3.329785578 | 0.884 | 0.032 | 0 | T_cell |
| Itk | 0 | 3.248677074 | 0.955 | 0.034 | 0 | T_cell |
| Il7r | 0 | 3.082666521 | 0.84 | 0.054 | 0 | T_cell |
| Gramd3 | 0 | 3.016560437 | 0.905 | 0.105 | 0 | T_cell |
| Cd3d | 0 | 2.972814199 | 0.959 | 0.012 | 0 | T_cell |
| Grap2 | 0 | 2.943241606 | 0.918 | 0.087 | 0 | T_cell |
| Igkc | 0 | 6.088655276 | 0.945 | 0.009 | 0 | B_cell |
| Ebf1 | 0 | 4.72775979 | 0.992 | 0.063 | 0 | B_cell |
| Bank1 | 0 | 4.65436336 | 0.981 | 0.016 | 0 | B_cell |
| Cd79a | 0 | 4.460928464 | 0.982 | 0.005 | 0 | B_cell |
| Ighm | 0 | 4.144957041 | 0.978 | 0.075 | 0 | B_cell |
| Ly6d | 0 | 3.680269453 | 0.908 | 0.008 | 0 | B_cell |
| Cd79b | 0 | 3.592863945 | 0.958 | 0.026 | 0 | B_cell |
| Cd74 | 0 | 3.461410089 | 0.998 | 0.322 | 0 | B_cell |
| Mef2c | 0 | 3.357822209 | 0.959 | 0.222 | 0 | B_cell |
| Iglc2 | 0 | 3.31891278 | 0.844 | 0.003 | 0 | B_cell |
| Gzma | 0 | 6.562724955 | 0.984 | 0.01 | 0 | NK |
| Ccl5 | 0 | 5.200959285 | 0.999 | 0.093 | 0 | NK |
| Nkg7 | 0 | 4.615038499 | 0.98 | 0.035 | 0 | NK |
| Klrb1c | 0 | 3.898579831 | 0.974 | 0.005 | 0 | NK |
| AW112010 | 0 | 3.859592826 | 0.99 | 0.315 | 0 | NK |
| Gzmb | 0 | 3.732172934 | 0.855 | 0.011 | 0 | NK |
| Klra8 | 0 | 3.66474948 | 0.604 | 0.001 | 0 | NK |
| Klrk1 | 0 | 3.644376061 | 0.98 | 0.023 | 0 | NK |
| Prf1 | 0 | 3.606864813 | 0.942 | 0.014 | 0 | NK |
| Klra4 | 0 | 3.580108699 | 0.542 | 0.001 | 0 | NK |
| Calca | 0 | 5.069043461 | 0.57 | 0.001 | 0 | ILC2 |
| Il1rl1 | 0 | 3.648025731 | 0.953 | 0.005 | 0 | ILC2 |
| Dach2 | 0 | 3.453407671 | 0.682 | 0.004 | 0 | ILC2 |
| Gata3 | 0 | 3.036751811 | 0.897 | 0.05 | 0 | ILC2 |
| Itk | 6.99E-244 | 3.250662998 | 0.972 | 0.086 | 1.65E-239 | ILC2 |
| Il7r | 2.27E-219 | 3.154556818 | 0.972 | 0.098 | 5.35E-215 | ILC2 |
| Rora | 2.96E-101 | 3.357821112 | 0.972 | 0.261 | 6.97E-97 | ILC2 |
| Emb | 2.29E-92 | 3.557988439 | 0.991 | 0.323 | 5.39E-88 | ILC2 |
| Inpp4b | 1.07E-88 | 3.611675725 | 0.832 | 0.178 | 2.51E-84 | ILC2 |
| Ctla2a | 8.43E-50 | 3.342354862 | 0.963 | 0.36 | 1.99E-45 | ILC2 |
| Il23r | 0 | 3.52751214 | 0.911 | 0.002 | 0 | ILC3 |
| Camk4 | 0 | 3.325506036 | 0.97 | 0.057 | 0 | ILC3 |
| Icos | 0 | 3.094622941 | 0.874 | 0.038 | 0 | ILC3 |
| Cxcr6 | 0 | 2.721554584 | 0.896 | 0.017 | 0 | ILC3 |
| Itk | 9.69E-296 | 2.803517005 | 0.97 | 0.085 | 2.28E-291 | ILC3 |
| Il18r1 | 1.29E-292 | 3.076984548 | 0.97 | 0.094 | 3.04E-288 | ILC3 |
| Il7r | 3.22E-276 | 3.328541669 | 0.97 | 0.098 | 7.59E-272 | ILC3 |
| Ctla4 | 2.80E-138 | 3.086446737 | 0.578 | 0.064 | 6.59E-134 | ILC3 |
| Rora | 1.03E-119 | 2.82500501 | 0.97 | 0.26 | 2.43E-115 | ILC3 |
| Emb | 1.10E-109 | 3.114055624 | 0.993 | 0.322 | 2.59E-105 | ILC3 |

**Table S7.** Intercellular crosstalk of CXCL and TNF pathways in infected lungs.

| **dataset** | **sender** | **receiver** | **pathway** | **ligand** | **receptor** | **probability** | **pval** |
|---|---|---|---|---|---|---|---|
| 12h | AT2_2 | Neu | CXCL | Cxcl1 | Cxcr2 | 0.086869 | 0 |
| 12h | AT2_2 | Neu | CXCL | Cxcl5 | Cxcr2 | 0.061096 | 0 |
| 12h | AT2_2 | Neu | CXCL | Cxcl2 | Cxcr2 | 0.048936 | 0 |
| 12h | AT2_2 | Neu | CXCL | Cxcl3 | Cxcr2 | 0.008931 | 0 |
| 12h | Fib_3 | Neu | CXCL | Cxcl1 | Cxcr2 | 0.018902 | 0 |
| 12h | Fib_3 | Neu | CXCL | Cxcl12 | Cxcr4 | 0.002247 | 0 |
| 12h | Neu_3 | Neu | CXCL | Cxcl2 | Cxcr2 | 0.393143 | 0 |
| 12h | Neu_3 | Neu | CXCL | Cxcl3 | Cxcr2 | 0.196878 | 0 |
| 12h | Neu_3 | Neu | TNF | Tnf | Tnfrsf1b | 0.06551 | 0 |
| 12h | Neu_3 | Neu | TNF | Tnf | Tnfrsf1a | 0.050041 | 0 |
| 24h | AT2_2 | Neu | CXCL | Cxcl2 | Cxcr2 | 0.032074 | 0 |
| 24h | AT2_2 | Neu | CXCL | Cxcl1 | Cxcr2 | 0.027158 | 0 |
| 24h | Fib_3 | Neu | CXCL | Cxcl1 | Cxcr2 | 0.027672 | 0 |
| 24h | Fib_3 | Neu | CXCL | Cxcl12 | Cxcr4 | 0.001116 | 0 |
| 24h | Neu_3 | Neu | CXCL | Cxcl2 | Cxcr2 | 0.321038 | 0 |
| 24h | Neu_3 | Neu | CXCL | Cxcl3 | Cxcr2 | 0.109989 | 0 |
| 24h | Mono_3 | Neu | CXCL | Cxcl2 | Cxcr2 | 0.205817 | 0 |
| 24h | Mono_3 | Neu | CXCL | Cxcl3 | Cxcr2 | 0.07279 | 0 |
| 24h | Neu_3 | Neu | TNF | Tnf | Tnfrsf1a | 0.038905 | 0 |
| 24h | Neu_3 | Neu | TNF | Tnf | Tnfrsf1b | 0.027871 | 0 |
| 48h | AT2_2 | Neu | CXCL | Cxcl1 | Cxcr2 | 0.003817 | 0 |
| 48h | AT2_2 | Neu | CXCL | Cxcl2 | Cxcr2 | 0.003111 | 0 |
| 48h | Fib_3 | Neu | CXCL | Cxcl1 | Cxcr2 | 0.005374 | 0 |
| 48h | Neu_3 | Neu | CXCL | Cxcl2 | Cxcr2 | 0.151004 | 0 |
| 48h | Neu_3 | Neu | CXCL | Cxcl3 | Cxcr2 | 0.055254 | 0 |
| 48h | Mono_3 | Neu | CXCL | Cxcl2 | Cxcr2 | 0.118878 | 0 |
| 48h | Mono_3 | Neu | CXCL | Cxcl3 | Cxcr2 | 0.037695 | 0 |
| 48h | Neu_3 | Neu | TNF | Tnf | Tnfrsf1b | 0.025507 | 0 |
| 48h | Neu_3 | Neu | TNF | Tnf | Tnfrsf1a | 0.014403 | 0 |

## Notes

### Competing Interest Statement

The authors have declared no competing interest.

